# Electronic Signatures of Antagonist and Inverse Agonist Binding at the Cu(I) Site of the Plant Ethylene Receptor ETR1

**DOI:** 10.64898/2026.12.21.775881

**Authors:** Lisa Sophie Kersten, Michele Bonus, Stephan Schott-Verdugo, Holger Gohlke

**Author notes:** Corresponding Author: Holger Gohlke - Institute for Pharmaceutical and Medicinal Chemistry, Heinrich-Heine-Universität Düsseldorf, 40225 Düsseldorf, Germany and Institute of Bio- and Geosciences (IBG-4: Bioinformatics), Forschungszentrum Jülich, 52425 Jülich, Germany.

## Abstract

Ethylene is a gaseous plant hormone that regulates key developmental processes, including fruit ripening, and is perceived by copper-dependent ethylene receptors. Despite its central biological and agricultural importance, the molecular basis by which ethylene and other ligands modulate signaling remains unclear, because no experimental high-resolution structure of ethylene receptors’ transmembrane domains is available. To investigate ethylene’s binding effect on the protein, we combine 40 µs of unbiased ligand-diffusion molecular dynamics simulations on two structural models of the ETR1 transmembrane domain embedded in an explicit DOPC:DOPE membrane with quantum-chemical characterization of truncated Cu(I)-binding site models. The molecular dynamics simulations identify sterically accessible, Cu(I)-proximal regions for both the inverse agonist ethylene and the antagonist 1-methylcyclopropene and reveal marked differences in binding site accessibility between the two receptor models. Density functional theory calculations show that ligands with distinct physiological outputs exhibit distinct structural and electronic signatures at the Cu(I)-binding site. These signatures follow from the intrinsic donor-acceptor electronic structure of the ligands, which governs how electron density is redistributed between the ligand, Cu(I), and the protein-derived donors cysteine 65 and histidine 69. Inverse agonists are characterized by a balance of σ donation and π back-donation that is shifted toward σ donation and perturbs the Cu(I) coordination environment in a manner we interpret as consistent with receptor inactivation, whereas antagonists show the converse shift and retain binding without the same degree of electronic and geometric reorganization. These results suggest a mechanistic hypothesis for how ligand binding may be translated into ETR1 signaling output and identify electronic fingerprints at the Cu(I) center as a candidate basis for the rational design of new ethylene receptor modulators.

## Introduction

The small molecule ethylene, or ethene, is a gaseous plant hormone known to affect various developmental processes in plants such as seed germination, senescence, and fruit ripening.^1–4^ Ethylene is perceived by ethylene receptors localized in the endoplasmic reticulum (ER) membrane. In *Arabidopsis thaliana*, the predominantly used model organism to study ethylene-signaling, five receptor isoforms have been identified and associated with ethylene response: ethylene response 1 and 2 (ETR1/2), ethylene response sensor 1 and 2 (ERS1/2), and ethylene insensitive element 4 (EIN4).^5–9^ These receptors share a conserved domain architecture comprising an N-terminal transmembrane sensor domain (TMD) formed by three α-helices (with a fourth predicted for ETR2).^10–13^ This domain is followed by the cytosolic GAF (cGMP-specific phosphodiesterases, adenylyl cyclases, and FhlA) and a C-terminal kinase domain (KD).^14–16^ Three isoforms, including ETR1, ETR2, and EIN4, additionally feature a receiver domain (RD), showing similarities to bacterial two-component histidine kinase receptors.^17, 18^ ETR1 is the best-studied ethylene receptor in *Arabidopsis thaliana* and therefore serves as the prototype for mechanistic and structural investigations (Figure 1A).

**Figure 1.**
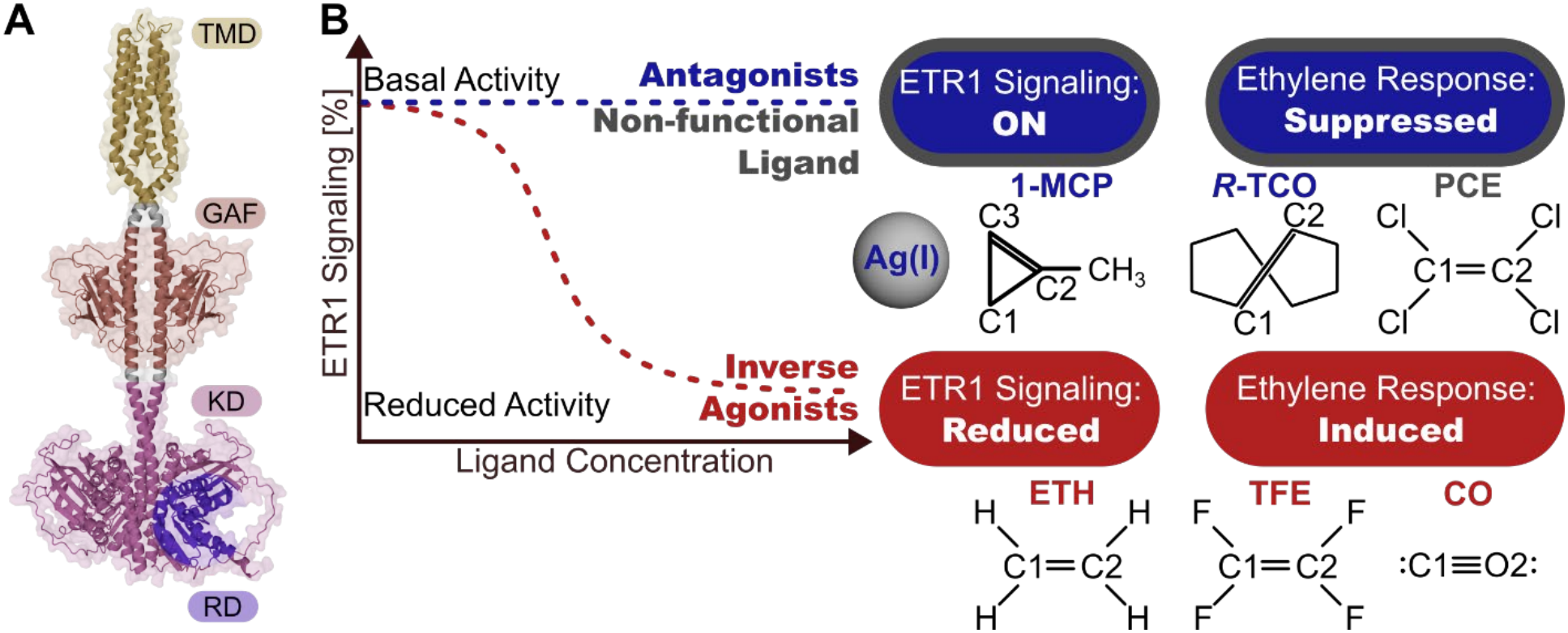
ETR1 structure, signaling states and ligand-dependent modulation. **(A)** Structural representation of ethylene receptor ETR1. The functional homodimer features an N-terminal transmembrane sensor domain (TMD) formed by three α-helices. This domain is followed by the cytosolic GAF (cGMP-specific phosphodiesterases, adenylyl cyclases, and FhlA), a C-terminal kinase domain (KD), and a receiver domain (RD). **(B)** In the Cu(I)-bound but ligand-free state, ETR1 is constitutively active and suppresses downstream ethylene responses (blue). Inverse agonists, including ethylene (ETH), tetrafluoroethylene (TFE), and carbon monoxide (CO), inactivate ETR1, thereby relieving repression of downstream ethylene responses (red). Antagonists, including 1-methylcyclopropene (1-MCP) and *trans*-cyclooctene (TCO), maintain ETR1 in its signaling state and prevent ETH-induced receptor inactivation (blue). ETR1 requires a Cu(I) cofactor for ligand recognition and receptor function; substitution of Cu(I) by Ag(I) abolishes or strongly reduces the inverse agonist response (blue). Tetrachloroethylene (PCE) was included as a non-functional ligand control: despite its similar size and shape relative to ETH and TFE, PCE does not induce an ethylene response under the experimental conditions used (grey). The atom nomenclature shown here is used throughout this article.

The TMD of ETR1 contains a low-coordinated copper(I) ion (Cu(I)), which is crucial for the high-affinity, selective binding of the chemically simple ethylene molecule.^10, 11, 19^ Mutational and spectroscopic data suggest that the Cu(I) cofactor is coordinated by cysteine 65 ^5, 6, 10, 11, 19, 20^, and histidine 69 ^19–21^ within the second transmembrane helix. Mutations that disrupt Cu(I)-coordination (e.g., cysteine 65, histidine 69) abolish ethylene binding and signaling and confer ethylene insensitivity *in planta*.^11, 22, 23^ Together with spectroscopic evidence for the interaction of ethylene with the Cu(I) cofactor at the TMD^19^, these findings establish ethylene as the prototypical endogenous Cu(I)-binding ligand of ethylene receptors.^8, 24^

Genetic studies have established that ethylene receptors act as negative regulators of ethylene signaling.^8, 25, 26^ In the absence of ethylene, ethylene receptors exhibit constitutive activity and suppress ethylene responses by activating the Raf-like kinase CTR1, which suppresses downstream components such as EIN2 and ethylene-responsive transcription factors.^27, 28^ Binding of ethylene inactivates the ethylene receptors, reduces CTR1 activity, and thereby derepresses ethylene responses.^29–31^ Thus, ethylene acts as an inverse agonist, turning off receptor signaling.^24^

Compounds that mimic this effect, i.e., those that induce ethylene-like physiological responses, are likewise considered inverse agonists. In contrast, compounds that maintain ETR1 signaling function as antagonists. Several small molecules that interact with ethylene receptors have been characterized within this framework, with varying levels of experimental support for direct Cu(I) coordination, competition with ethylene, and induction of ethylene signaling. In the following, we use the abbreviations ETH (ethylene), TFE (tetrafluoroethylene), CO (carbon monoxide), PCE (tetrachloroethylene or perchloroethylene), 1-MCP (1-methylcyclopropene), *R*-TCO/*S*-TCO (*R*- and *S*-*trans*-cyclooctene), and Ag(I) (silver ion) (Figure 1B).

For ETH, spectroscopic, binding, and genetic studies provide direct evidence for interacting with the Cu(I) cofactor at the ETR1 TMD^19^, and ETH clearly induces ethylene responses in plants.^32, 33^ For TFE and CO, classical competition assays and physiological tests demonstrate competitive binding with respect to ethylene and clear ethylene-like signaling output.^34, 35^ After Cu(I) was identified as the essential cofactor in ethylene receptors, it is generally assumed that TFE and CO act via coordination to the same Cu(I)-binding site, although direct structural evidence at ETR1 is still missing. In our classification, TFE and CO are therefore treated as Cu(I)-binding inverse agonists by strong analogy to ETH (Figure 1B).

PCE is structurally related to TFE but does not induce ethylene-like responses in standard bioassays at concentrations where TFE is active.^35^ To our knowledge, there is no compelling evidence that PCE competitively displaces ETH at receptor-level binding sites, nor that it triggers or blocks ethylene signaling. Any interaction with the Cu(I)-binding site of ETR1 is therefore speculative and inferred purely from structural similarity to TFE and ETH; functionally, PCE is best regarded as a non-functional ligand (Figure 1B) and used as a negative probe in this study.

In contrast, strained alkenes, such as 1-alkyl-cyclopropenes and *trans*-cyclooctene, constitute another important class of receptor ligands, as these molecules interact with ethylene receptors without deactivating signaling and are therefore classified as antagonists.^36, 37^ 1-MCP is the best-known example and is widely used in transport chains of climacteric fruit to extend shelf life and improve post-harvest quality. For 1-MCP, direct Cu(I)-coordination has not been structurally resolved, but several lines of evidence strongly support binding at the same binding site^38–41^ and that 1-MCP does not trigger ethylene-like downstream responses; instead, it locks receptors in an active, negatively regulating state.^24, 38–40^ Thus, 1-MCP is described as a highly potent competitive antagonist that very likely acts at the Cu(I) cofactor, but without receptor inactivation (Figure 1B).

For TCO, binding and physiological assays demonstrate that it competes with ethylene for the receptor binding site.^42^ *R*-TCO exhibits pronounced antagonistic activity, while the effect of *S*-TCO is reduced at comparable concentrations.^43^ There is no direct structural proof of Cu(I)-coordination, but the receptor dependence, competition with ETH, and metal-alkene chemistry strongly suggest binding to the Cu(I) center; *R*-TCO therefore represents a competitive antagonist at the putative Cu(I)-binding site, while *S*-TCO acts more weakly in this regard (Figure 1B).

In addition to organic ligands, Ag(I) provides a special case of antagonism. Studies indicate that Ag(I) occupies the Cu(I)-binding site of ETR1 and still allows ETH to bind, but prevents ligand binding from inactivating the receptor.^11, 44–47^ In our framework, Ag(I) is therefore classified as a metal-based antagonist of ethylene at the Cu(I)-binding site (Figure 1B).

The activity spectrum of inverse agonists and antagonists demonstrates that the Cu(I)-binding site is chemically versatile and, in principle, amenable to rational ligand design, with potential applications in regulating post-harvest spoilage of climacteric fruits and other ETH-regulated responses in plants. Although recent modeling and biophysical studies have provided structural models of the ETR1 TMD and Cu(I)-binding site^13, 19, 20, 48–50^, the location and structural characteristics of ligand-binding regions within the ETR1 TMD remain incompletely resolved. In addition, the molecular features that distinguish inverse agonists from antagonists remain unclear. It is likewise unresolved whether the distinction is primarily electronic or kinetic in origin, as potent antagonists such as 1-MCP also bind nearly irreversibly.^38, 51^ More generally, how ligand binding is translated into changes in receptor conformational dynamics and, ultimately, into distinct signaling outputs remains poorly understood.

In the present study, we address the following questions by combining molecular dynamics (MD) simulations of the ETR1 TMD with coupled cluster (CC) and density functional theory (DFT) calculations on reduced models of the Cu(I)-binding site: (i) Do ETH and 1-MCP reach the same sterically accessible, Cu(I)-proximal regions within the ETR1 TMD under classical force field conditions, which do not describe metal-ligand coordination? (ii) What does quantum-chemical characterization of the Cu(I)-binding site reveal about the geometry and electronic character of ligand coordination for inverse agonists and antagonists? (iii) Can these structural and electronic features provide a mechanistic basis for understanding how inverse agonist binding may alter receptor signaling?

To answer these questions, unbiased ligand-diffusion MD simulations of the ETR1 TMD were used to identify regions that are sterically and dynamically accessible to ETH and 1-MCP. These regions provided starting configurations for quantum-chemical models of the Cu(I)-binding site containing these and the other ligands investigated in this study. By systematically comparing the resulting Cu(I)-binding site ligand model complexes, we examined how antagonists and inverse agonists differ in their structural and electronic characteristics, with particular emphasis on the balance between ligand-to-metal σ donation and metal-to-ligand π back-donation.

Our calculations identify distinct patterns of σ donation and π back-donation that are associated with the functional classification of the ligands as inverse agonists or antagonists. We further find that these patterns are rooted in the intrinsic donor-acceptor electronic structure of the ligands, which governs how electron density is redistributed between the ligand, Cu(I), and the protein-derived donors cysteine 65 and histidine 69 once the ligand is bound. Based on these results, we propose a mechanistic hypothesis in which inverse agonist binding perturbs the Cu(I) coordination environment and thereby shifts the conformational equilibrium of ETR1 towards a signaling state associated with reduced basal activity. Together, these findings suggest that the balance of σ-donor and π-acceptor interactions at the Cu(I) center may provide an electronic signature that distinguishes ligand classes in ethylene receptors and could ultimately inform the rational design of new antagonists and inverse agonists for modulating ethylene responses, including post-harvest spoilage.

## Computational Methods

### Unbiased Ligand-Diffusion Molecular Dynamics Simulations

Unbiased ligand-diffusion molecular dynamics (MD) simulations using the AMBER 22 software package^52^ were performed to identify putative binding sites for ETH and 1-MCP in two structural models of the TMD of ETR1 (residues 1-118): the dimeric structural model by Schott-Verdugo *et al.*^20^, hereafter referred to as the ‘SV TMD model’, and a dimeric model generated using AlphaFold2-Multimer through ColabFold 1.5.2^53^, hereafter referred to as the ‘AF TMD model’. See Supplemental Methods and SI Figure S1 for further computational details.

In each model, one Cu(I) ion per monomer was placed between the coordinating residues, cysteine 65 and histidine 69, as proposed by Cutsail *et al.*.^19^ In both cases, cysteine 65 was modeled as deprotonated cysteine (CYM), as is typical for metal-coordinating cysteines.^54^ As the two TMD models differ in their helical arrangement and dimer interface, as described previously ^48^, the protonation states of the Cu(I)-coordinating histidine 69 were adapted to their respective coordination geometries. In the SV TMD model, histidine 69 was represented as ε-protonated histidine (HIE), remaining consistent with the coordination of Cu(I) by Sγ and the Nδ1, as previously modeled by Cutsail *et al.*^19^. In the AF TMD model, the different dimer interface geometry results in a larger separation between the cysteine 65 and histidine 69 side chains. Thus, histidine 69 was represented as δ-protonated histidine (HID), resulting in a coordination of Cu(I) by Sγ and the Nε2.

The protonation states of the remaining ionizable amino acids were assigned at pH 7.4 using Maestro^55^ and PROPKA^56^. The Cu(I) coordination geometry was completed by calculating the initial positions of water molecules within 5 Å of the Cu(I) ion^57^, filling voids not occupied by the protein residues to provide a physically reasonable initial coordination environment.

Each receptor model was embedded in a DOPC: DOPE 3: 1 membrane^58^ to approximate the lipid environment of the ER. The membrane was solvated with explicit water on both sides. Additional K^+^ and Cl^-^ ions were added to neutralize the system and mimic physiological salt concentrations.^59^ ETH or 1-MCP (at a concentration of 100 mM) was randomly placed in the water phase using PACKMOL-Memgen^60^. All ions in the solvation box were treated with a 12-6-4 non-bonded model.^61^ The GPU-accelerated particle-mesh Ewald implementation in AMBER22^52^ was used together with the ff14SB^62^ and Lipid21^63^ force fields for the protein and the membrane lipids, respectively. Water molecules were represented using the TIP3P model.^64^

To characterize the dynamics of the TMD models and their interactions with ETH and 1-MCP, 10 independent replicas of 1.0 μs production simulations were performed for each ligand and receptor model, resulting in an aggregate simulation time of 10 μs per ligand and receptor model.^65^ In each replica, the system was first energy-minimized and thermalized before production simulations. Production simulations were carried out in the NPT ensemble with explicit solvent under periodic boundary conditions. See the Supplemental Methods for further simulation setup details.

Trajectory coordinates were saved every 10 ps, resulting in 100,000 frames per 1µs replica. For each ligand species (ETH and 1-MCP), single-ligand trajectories were extracted and concatenated across all ligand molecules and replicas using CPPTRAJ^66^. The 10 replicas provided one million original trajectory frames per model and ligand species. Each original frame contained 18 ligand molecules in the SV TMD model or 20 in the AF TMD model. Consequently, the concatenated datasets comprised 18 million single-ligand frames for the SV TMD model and 20 million for the AF TMD model, per ligand species. These datasets were used for subsequent density and clustering analyses. After alignment of the receptor TMDs to their corresponding starting structures based on the C_α_ atoms, ligand localization was analyzed by mapping ligand positions relative to the receptor over the combined trajectories. Three-dimensional ligand-density maps were computed using the density command in CPPTRAJ^66^ and interpreted as putative ligand accumulation sites rather than direct evidence of binding. To characterize ligand-density maps and recurrent ligand poses in proximity to the Cu(I)-binding site, frames in which the distance between the Cu(I) ion and the center of mass of the two carbon atoms forming the C=C bond was ≤5 Å were resubjected to the above-mentioned density analysis as well as density-based spatial clustering of ligand poses using the DBSCAN^67^ implementation in CPPTRAJ.^67^ This distance criterion was applied to compensate for the absence of explicit metal-alkene coordination terms in the classical force field and to retain sterically accessible Cu(I)-proximal poses. Because application of this cutoff distance yielded different numbers of frames for the SV and AF TMD models, the minPts parameter was adjusted to account for the resulting differences in sampling density. DBSCAN was performed using ε = 1.5 Å and minPts = 10 for the SV TMD model and minPts = 2 for the AF TMD model. The resulting clusters were used to identify representative ligand poses for subsequent QM calculations. To assess the sensitivity of the resulting ligand-density maps to the choice of distance cutoff, the density analysis was additionally performed using cutoffs of 4 and 6 Å.

### Quantum Chemical Benchmark of Cu(I)/Ag(I) Ligand Model Complexes

Classical force fields do not explicitly describe electronic redistribution associated with metal-ligand bonding, such as the Cu(I)-alkene interactions described by the Dewar-Chatt-Duncanson model^68, 69^, which involves σ donation from the alkene π orbital to the metal and π back-donation from metal d orbitals into the alkene π* orbital. To overcome this limitation, we used the identified poses from the MD simulations as starting points for quantum-chemical calculations of the corresponding metal-ligand complexes. Three density functional theory (DFT) methods (ωB97X-D^70^, M06-L^71^, CAM-B3LYP^72^) that have previously been applied successfully to transition metal compounds^73–75^ were benchmarked against CCSD calculations^76^ (see Supplemental Methods). This benchmark was designed to assess the reliability of the DFT methods to describe the structures and metal-ligand interactions of Cu(I)/ or Ag(I)/ligand complexes and to identify the method most suitable for the subsequent investigation of the ETR1 Cu(I)-binding site. All DFT and coupled-cluster (CC) calculations were performed using Gaussian 16^77^. Input files were generated using Multiwfn 3.8(dev)^78, 79^.

Because of the substantially higher computational cost of the CC calculations, the benchmark was restricted to small model complexes comprising Cu(I) coordinated by ethylene (ETH), Cu(I) coordinated by 1-methylcyclopropene (1-MCP), or Ag(I) coordinated by ETH, without the coordinating cysteine and histidine residues of the ETR1 Cu(I)-binding site.

Geometry optimizations were performed at the CC and DFT levels. Specifically, structures were optimized at the CCSD/def2-TZVPP^80, 81^ level and at the ωB97X-D/def2-TZVPP, M06-L/def2-TZVPP, and CAM-B3LYP/def2-TZVPP levels. CCSD was used instead of CCSD(T) since the triples correction in the perturbative approach substantially increases the computational cost, especially when repeated energy and gradient evaluations are required during geometry optimization. While highly efficient implementations have made it possible to perform CCSD(T) calculations on systems comprising approximately 40 atoms, these calculations still represent a significant computational challenge.^82^ As the present study did not aim to approach the computational limits of CCSD(T), but rather to obtain a consistent, higher-level structural reference with which to compare the DFT results, CCSD/def2-TZVPP was employed for all coupled-cluster geometry optimizations.

For each method, geometries were optimized both in the gas phase and in the presence of an implicit solvent using the Integral Equation Formalism Model (IEFPCM), with water or *n*-octanol used as representative high- and low-polarity environments, respectively.^83^ These environments were selected to probe the sensitivity of the metal-alkene interactions to the dielectric properties of the surroundings, which may substantially vary within the TMD of ETR1.

Natural bond orbital (NBO) analysis^84–86^ was subsequently performed on structures optimized at the CCSD/def2-TZVPP level with IEFPCM water solvation to characterize donor-acceptor interactions associated with metal-ligand bonding, particularly ligand-to-metal σ donation and metal-to-ligand π back-donation. Computed NBO second-order perturbation energies were used to characterize donor-acceptor orbital interactions.

### Conformational Sampling and DFT Geometry Optimization of the Cu(I)-Binding Site

As mentioned above, initial structures were obtained from unbiased ligand-diffusion MD simulations of the receptor TMD with ETH placed in the water phase. Density-based analysis of the resulting ETH trajectories identified distinct clusters of ligand poses (Figure 2). A representative frame was selected in which ETH approached the Cu(I) cofactor with approximately symmetric Cu(I)-C distances, while the geometry of the Cu(I)-binding site remained in agreement with the coordination distances reported by Cutsail *et al.*^19^. This MD snapshot was subsequently used as the common starting structure for the quantum-chemical models of all ligands, thereby ensuring a consistent Cu(I)-binding site geometry and protein backbone conformation and minimizing differences arising from distinct backbone arrangements or local structural rearrangements.

**Figure 2.**
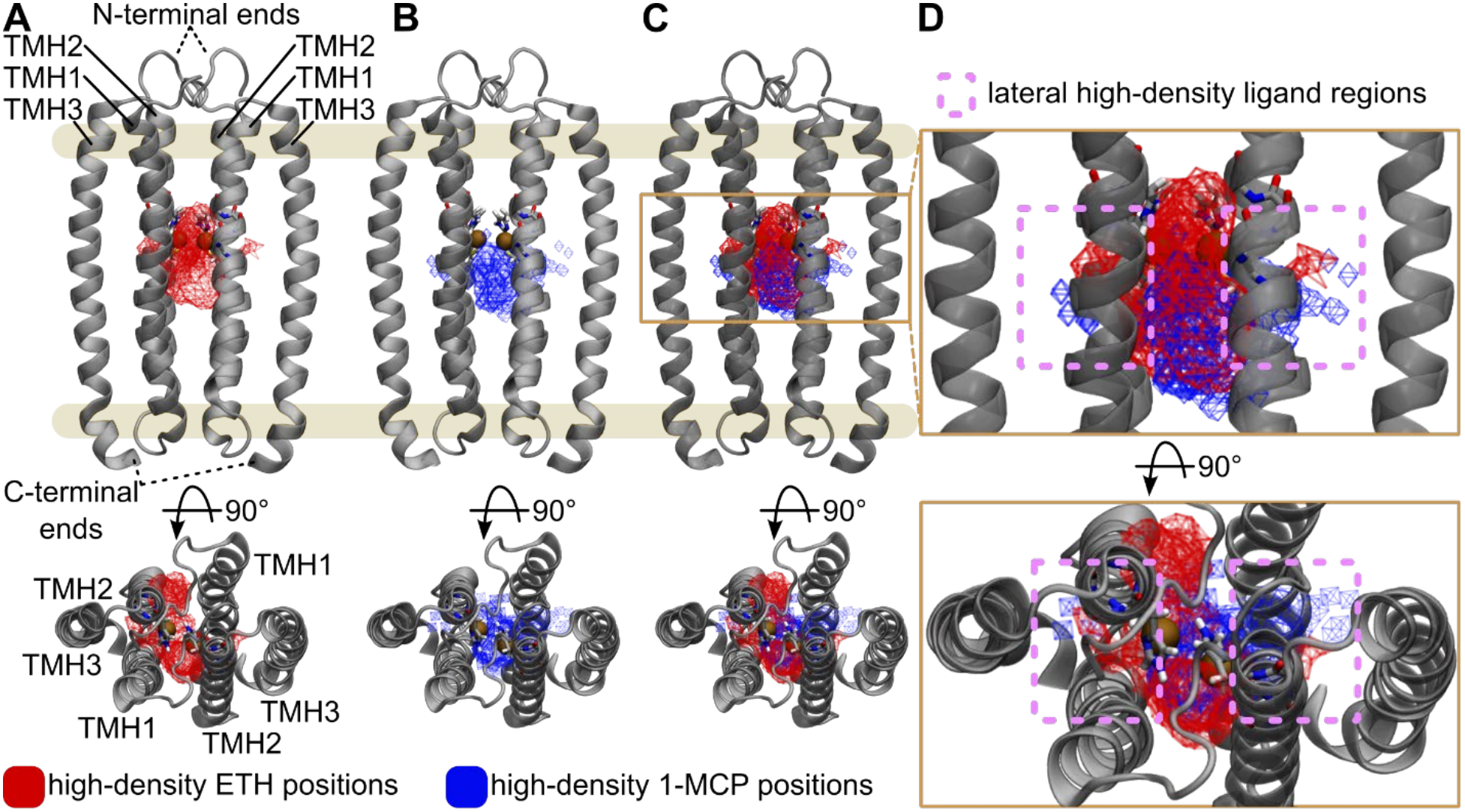
Ligand accessible regions within the SV TMD model identified during unbiased ligand-diffusion MD simulations after selecting frames within a maximum Cu(I)/ligand(C=C) distance of ≤ 5 Å. **(A, C, and D)** show ETH density (red), whereas **(B, C, and D)** show 1-MCP density (blue). Panels A to C provide an overview of the ETR1 TMD and its membrane environment, with the N- and C-termini, transmembrane helices, and approximate membrane boundaries indicated. Panel C shows the combined ligand-density distributions, and Panel D provides an enlarged view of the Cu(I)-binding region indicated in Panel C. The Cu(I) ions (brown spheres) and backbone atoms of the Cu(I)-coordinating region are indicated to provide structural reference. Top-down views of the TMD are shown below the corresponding panels to visualize the approximate twofold symmetry of the ligand-density distributions. Trajectories illustrating ETH diffusion within the TMD and its prolonged residence in one of the lateral regions of high ligand density are shown in SI Movies S1 and S2, which depict ETH entering and leaving this region, respectively.

To obtain structural insights into the Cu(I)-binding site of ETR1, we constructed a reduced quantum-chemical model from this MD-derived structure. The model comprised Cu(I) coordinated by ETH, the coordinating residues cysteine 65 and histidine 69, and the cysteine- and histidine-connecting amino acids represented as glycines (SI Figure S8A). This truncation strategy is analogous to that employed in the MCPB.py workflow of the AMBER suite^87, 88^, in which the local coordination environment is retained while the size of the quantum-chemical model is reduced.

Starting from the MD-derived Cu(I)-binding site/ETH complex, a preliminary energy minimization was performed in Avogadro^89, 90^ using the Universal Force Field (UFF)^91^. Cu(I)-ligand distances were restrained during this step to maintain a chemically reasonable coordination geometry^19^ and prevent unphysical dissociation in the absence of a dedicated Cu(I) parameterization. The purpose of the minimization was therefore to remove unfavorable steric contacts and residual strain while preserving the overall MD-derived geometry. This structure was subsequently subjected to geometry optimization at the B3LYP/6-31G* level of theory^92–97^ with IEFPCM water solvation^83^ in Gaussian 16 ^77^ as a preparatory optimization before the final ωB97X-D/def2-TZVPP calculations. Similar multistage protocols combining force-field pre-optimization with subsequent DFT refinement have been employed for metal-containing systems and large complexes.^98–101^

Initial structures for the remaining ligands (1-MCP, *S*-TCO, *R*-TCO, TFE, PCE, and CO) were generated from the DFT-optimized Cu(I)-binding site/ETH model (SI Figure S8A). For the alkenes, the C=C bond was superimposed on that of ETH, and the orientation about this axis was defined using the alkene-bound hydrogens of *S*-TCO and *R*-TCO, one hydrogen atom and the methyl carbon for 1-MCP, and the halogen substituents for TFE and PCE. For CO, the C≡O bond axis was aligned with the C=C axis of ETH. For 1-MCP and CO, this procedure resulted in two distinct initial binding poses (SI Figure S8B, C, D, and E). The resulting Cu(I)-binding site/ligand complexes were visually inspected for steric clashes between the ligands and the Cu(I)-coordinating residues or truncated protein backbone using PyMOL^102^ and the show_bumps script developed by Thomas Holder.^103^

To better understand structural and electronic changes at the Cu(I)-binding site across ligand-bound (inverse agonist-bound, antagonist-bound) and ligand-free states, two models of the latter were included: (i) a model generated by removing ETH from the optimized Cu(I)-binding site/ETH model (Cu(I)-binding site/w/o), and (ii) a model in which ETH was replaced by a water molecule, with the oxygen atom oriented towards the Cu(I) atom and the hydrogen atoms directed away (Cu(I)-binding site/H_2_O) (SI Figure S8F).

The obtained structures were first geometry-optimized at the GFN2-xTB level^104^ with GBSA implicit solvation in water for a neutral, closed-shell system using xTB^105^ and were subsequently subjected to conformational sampling using CREST (Conformer-Rotamer Ensemble Sampling Tool)^106–108^ and the GFN2-xTB/GBSA(water) level for energetic ranking. To limit large-scale distortions of the truncated protein backbone while allowing local structural relaxation, the backbone atoms at the termini (SI Figure S8A) of the Cu(I)-binding site were harmonically restrained to their reference geometry using a force constant of 0.5 E_h_ Bohr^-2^. All remaining backbone atoms and side chains were included in the sampling, thereby allowing local relaxation and rearrangement of the Cu(I)/ligand coordination environment.

For each ligand, CREST sampling generated more than 10 conformers, except for TFE, for which 9 conformers were obtained. The resulting conformers were visually inspected, and structures in which the Cu(I)/ligand distances exceeded 4 Å or the terminal backbone segments rotated toward the cysteine 65 or histidine 69 side chains, resulting in orientations incompatible with backbone continuity in the intact receptor, were excluded. The retained conformers were subsequently fully optimized at the ωB97X-D/def2-TZVPP level of theory using the IEFPCM with water as implicit solvent in Gaussian 16^77^. Further computational details are provided in the Supplemental Methods.

From the resulting DFT-optimized ensembles, 10 conformers per ligand were selected that exhibited the largest C=C bond (or C≡O bond for CO). Such bond elongation was used as a structural descriptor of increased metal-ligand interaction, consistent with the Dewar-Chatt-Duncanson model^68, 69^. For S-TCO, only 9 of the CREST-generated conformers converged during DFT optimization, and all 9 were therefore included in subsequent analyses. For TFE, all 9 conformers were retained. Natural bond orbital (NBO) analysis^84–86^ was performed on the optimized structures to quantify the electronic interactions associated with Cu(I)/ligand coordination. The vacancies of the NBOs participating in ligand-to-Cu(I) σ donation and Cu(I)-to-ligand π back-donation were examined as descriptors of σ donation and π back-donation, respectively. Complementary second-order perturbation analysis provided estimates of donor-acceptor stabilization energies, *E*^(2)^, while the corresponding orbital-energy gaps and off-diagonal Fock matrix elements were examined to rationalize differences in stabilization among the complexes. Further computational details are provided in the Supplemental Methods.

## Results

### Ligand Binding Site Localization in ETR1 TMD

To characterize putative ligand binding sites in the TMD of ETR1, unbiased ligand-diffusion MD simulations of 1 µs in length were performed with an explicit membrane and solvent for both available ETR1 structural models^13, 20^. In both models, the backbone atom root-mean-square deviation (RMSD) of C_α_ atoms relative to the initial structure shows a moderate drift, reaching maximum values of approximately 3-4 Å and approaching a plateau after ∼ 200 ns (SI Figure S2), indicating that the overall TMD architecture kept its initial fold during the simulations. The density profiles along the membrane normal were consistent with the expected organization of the lipid bilayer and the surrounding solvent (SI Figure S3).

Density analysis of ligand positions indicated that both ETH and 1-MCP sampled largely overlapping regions within the TMD (SI Figure S4). In the SV TMD model, ligand accessible regions extended throughout much of the TMD, from the membrane-water interface into the hydrophobic core and across all transmembrane helices, rather than being restricted to the vicinity of the Cu(I)-binding site (SI Figure S4A, B, C). In the AF TMD model, ligand accessible regions were shifted toward the cytoplasmic portion of the TMD, with respect to the Cu(I)-coordinating residues (SI Figure S4D, E, F). The broad distribution of ligand positions is consistent with the absence of an explicit Cu(I)/ligand coordination potential in the classical force field. In particular, the electronic interactions underlying Cu(I)-alkene coordination, including ligand-to-metal σ donation and metal-to-ligand π back-donation described by the Dewar-Chatt-Duncanson model^68, 69^, are not explicitly represented. Consequently, these simulations were used primarily to identify sterically and dynamically accessible regions within the TMD, rather than to reproduce the specific electronic interactions governing Cu(I)/ligand coordination.

Experimentally, ETH is known to coordinate the Cu(I) cofactor at distances of approximately 2Å.^19^ Because the Cu(I)-ligand coordination interaction is not explicitly represented in the force field, Cu(I)-proximal configurations in the MD simulations are expected to be governed primarily by non-bonded interactions and, therefore, to occur at substantially larger Cu(I)-C distances.^109^ To identify ligand configurations that could plausibly approach the experimentally characterized coordination site, frames with a minimum Cu(I)-ligand(C=C) distance ≤ 5 Å were retained for further analysis. This cutoff was chosen as a deliberately permissive filter, corresponding approximately to the sum of the Cu(I) and carbon van der Waals radii (∼3 Å) plus a 2 Å tolerance to account for the absence of an explicit coordination interaction. Cu(I)-proximal ligand configurations identified with this criterion were considered starting configurations for subsequent structural analysis, rather than direct evidence of Cu(I) coordination.

Application of this Cu(I)-proximity criterion yielded sets of Cu(I)-proximal ligand accessible regions for ETH and 1-MCP in both receptor models. The corresponding ligand-density maps revealed three major spatially distinct regions: One is located on the cytoplasmic side for the two Cu(I) ions, and two adjacent regions are positioned laterally to the Cu(I) ions (Figure 2 for the SV TMD model and SI Figure S5 for the AF TMD model). For 1-MCP, the high-density regions occurred at similar locations to those sampled by ETH but are less extensive and less populated. In the SV TMD model, approximately 40,000 ETH frames from 18,000,000 total frames fulfilled the Cu(I)/ligand distance criterion, compared with approximately 1,700 frames for 1-MCP. Consistent with this difference, DBSCAN analysis indicates markedly lower populations of the 1-MCP clusters than of the ETH clusters (SI Table S1). This reduced sampling may reflect the larger steric footprint of 1-MCP and its resulting lower accessibility to the TMD, although differences in ligand distribution and local interactions may also contribute. In the AF TMD model, approximately 1,000 ETH frames from 20,000,000 total frames and approximately 15 1-MCP frames fulfilled the Cu(I)-ligand distance criterion. DBSCAN analysis likewise indicated substantially lower populations of the corresponding 1-MCP clusters than of the ETH clusters (SI Table 2). The density screening was also performed using distance cutoffs of ≤ 4 and 6 Å to assess sensitivity to the cutoff choice (SI Figures S6 and S7).

The ETR1 dimer contains two Cu(I) ions, one per monomer, and one ETH molecule is thought to coordinate each Cu(I) cofactor, thereby promoting receptor inactivation.^20, 24^ Since 1-MCP and TCO compete with ETH for receptor binding^24, 38, 39^, we hypothesize that these antagonists likewise engage the Cu(I)-binding site. Based on the spatial overlap between ETH and 1-MCP densities and the available volume surrounding the Cu(I) cofactors, we selected the two Cu(I)-adjacent lateral high-density regions as candidate ligand-binding configurations for the subsequent quantum-chemical calculations. The selection was guided by the MD-derived spatial distributions and by the established competition of these ligands with ETH, rather than by direct experimental structural information on ligand-bound ETR1.

Of the two ETR1 TMD models, the SV TMD model exhibited substantially more Cu(I)-proximal positions according to the ≤ 5 Å criterion and reproduces interhelical distances in better agreement with the available experimental data^48^. We therefore used this model as the structural scaffold for the subsequent quantum-chemical calculations. This choice was based on the combination of structural agreement with experimental constraints and more extensive sampling of Cu(I)-proximal ligand positions, rather than on ligand density alone. The Cu(I)-adjacent high-density regions identified in this model were subsequently used to define the reduced quantum-chemical models of ligand coordination.

### Benchmarking Density Functional Theory Against Coupled Cluster Calculations

To assess the performance of the selected DFT methods for the present metal-ligand systems, reduced model complexes comprising Cu(I)/ETH, Cu(I)/1-MCP, and Ag(I)/ETH were benchmarked against CCSD/def2-TZVPP calculations (SI Tables S3-8).^110^ For the Cu(I)/alkene complexes, ωB97X-D, M06-L, and CAM-B3LYP all reproduced the CCSD Cu(I)/ligand distances to within 0.03-0.16 Å and the alkene C=C bond lengths to within 0.01-0.03 Å. Among the tested functionals, ωB97X-D and CAM-B3LYP showed the smallest mean absolute deviations (MADs) in Cu(I)/ligand distances relative to the CCSD reference geometries (0.03 Å), compared with 0.08 Å for M06-L (SI Tables S3, S5, S7). Their comparable performance is consistent with their shared range-separated hybrid framework.^70, 72^ ωB97X-D was selected for subsequent calculations based on its agreement with the CCSD geometries and its balanced performance for ground-state energetics and noncovalent interactions in broader benchmark studies.^70, 111^ Its joint parametrization of the exchange-correlation functional and dispersion correction further supports its use as a consistent computational framework for the ligand series, encompassing both Cu(I) coordination and nonbonded contacts involving the cysteine and histidine fragments.^70^

In contrast, the Ag(I)/ETH complex exhibited a greater method dependence, particularly for the Ag(I)-C distances upon solvation, indicating a less robust DFT performance for this system, reducing confidence in quantitative geometrical descriptors (SI Tables S6, S8). We, therefore, restricted the quantum-chemical characterization of the receptor models to Cu(I)-containing complexes and employed ωB97X-D/def2-TZVPP with IEFPCM water solvation for subsequent geometry optimizations and electronic-structure analyses. Full benchmark results are provided in the Supporting Information.

### DFT Characterization of Ligand Binding at the ETR1 Cu(I)-Binding Site

#### Overall Coordination Geometry of the Cu(I)-Binding Site

To assess whether the chosen def2-TZVPP basis set adequately described the local geometry, the optimized Cu(I) distances and ligand C=C bond length were compared with those obtained using def2-QZVPP. The coordination distances changed by at most 0.0023 Å, while the C=C bond length changed by 0.0011 Å (SI Table S9). These small differences indicate that the local geometry of the tested Cu(I)-binding site/ETH model was largely insensitive to basis-set enlargement.

The DFT-optimized complexes of the ligand-free Cu(I)-binding site/w/o adopt a distorted linear geometry with an Sγ-Cu(I)-Nδ1 angle of approximately 170° and corresponding Cu(I)-Sγ and Cu(I)-Nδ1 distances of 2.16 Å and 1.92 Å, respectively, which are consistent with previously reported computational and experimental characterization of the ETR1 Cu(I)-binding site.^19^ Coordination of an additional ligand alters this geometry, reducing the Sγ-Cu(I)-Nδ1 angle and producing ligand-dependent coordination arrangements (Table 1, Figure 3, and SI Table S10).

**Figure 3.**
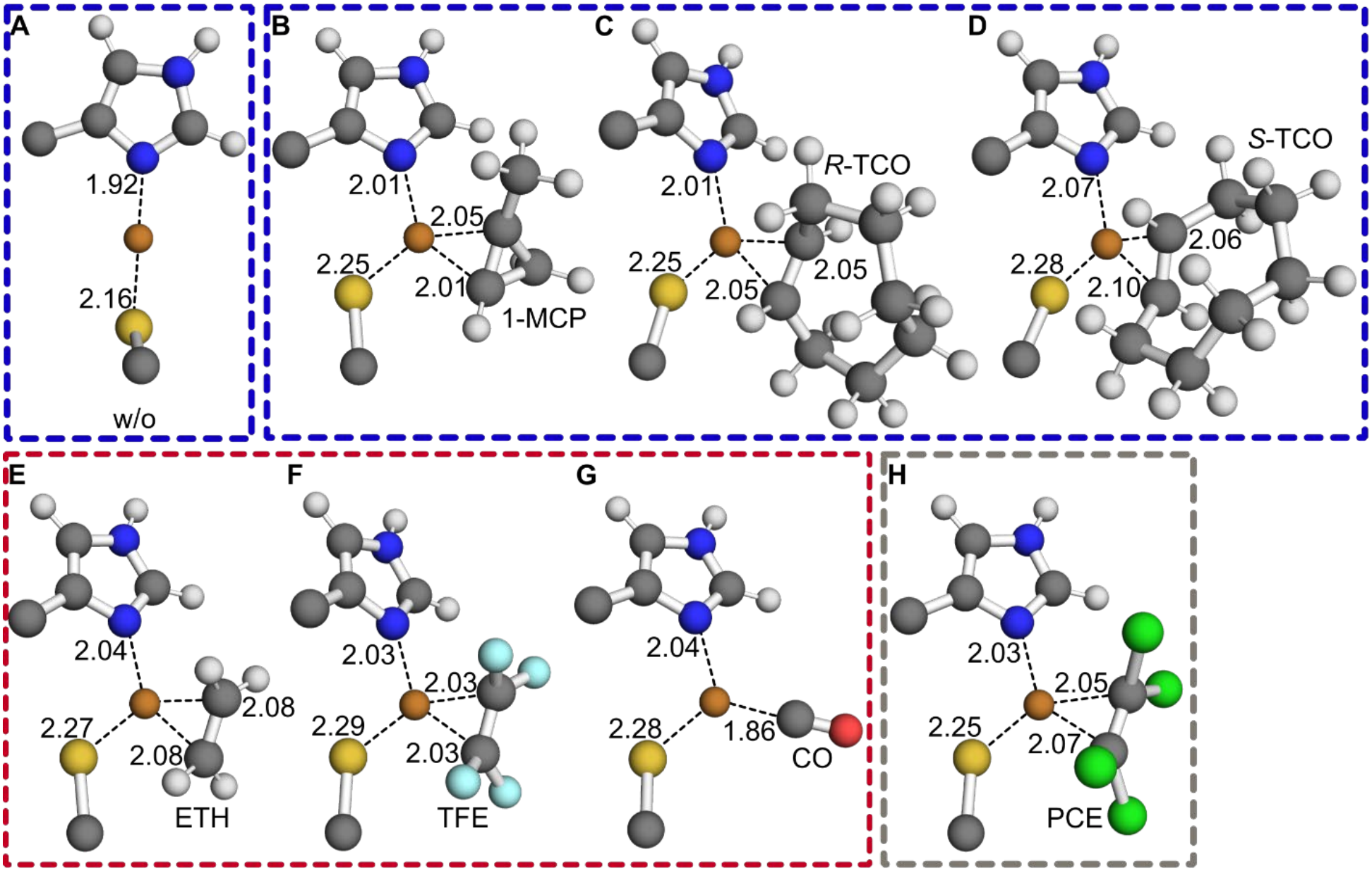
DFT-optimized geometries and Cu(I)/ligand coordination distances of the Cu(I)-binding site/ligand model complexes. Structures were optimized at the ωB97X-D/def2-TZVPP level of theory, including IEFPCM water solvation. Values shown are median Cu(I)/ligand coordination distances (in Å) obtained from the corresponding optimized conformer ensembles. (A-D) Ligand-free and antagonist-bound complexes, corresponding to the ETR1 signaling-ON state (blue). (E-G) Inverse-agonist-bound complexes, corresponding to the ETR1 signaling-OFF state (red). (H) PCE complex, representing a non-functional ligand control (grey). **(A)** Cu(I)/w/o, **(B)** Cu(I)/1-MCP, **(C)** Cu(I)/*R*-TCO, **(D)** Cu(I)/*S*-TCO, **(E)** Cu(I)/ETH, **(F)** Cu(I)/TFE, **(G)** Cu(I)/CO, **(H)** Cu(I)/PCE. Median over 10 conformers; for S-TCO and TFE, over 9 conformers.

**Table 1.**
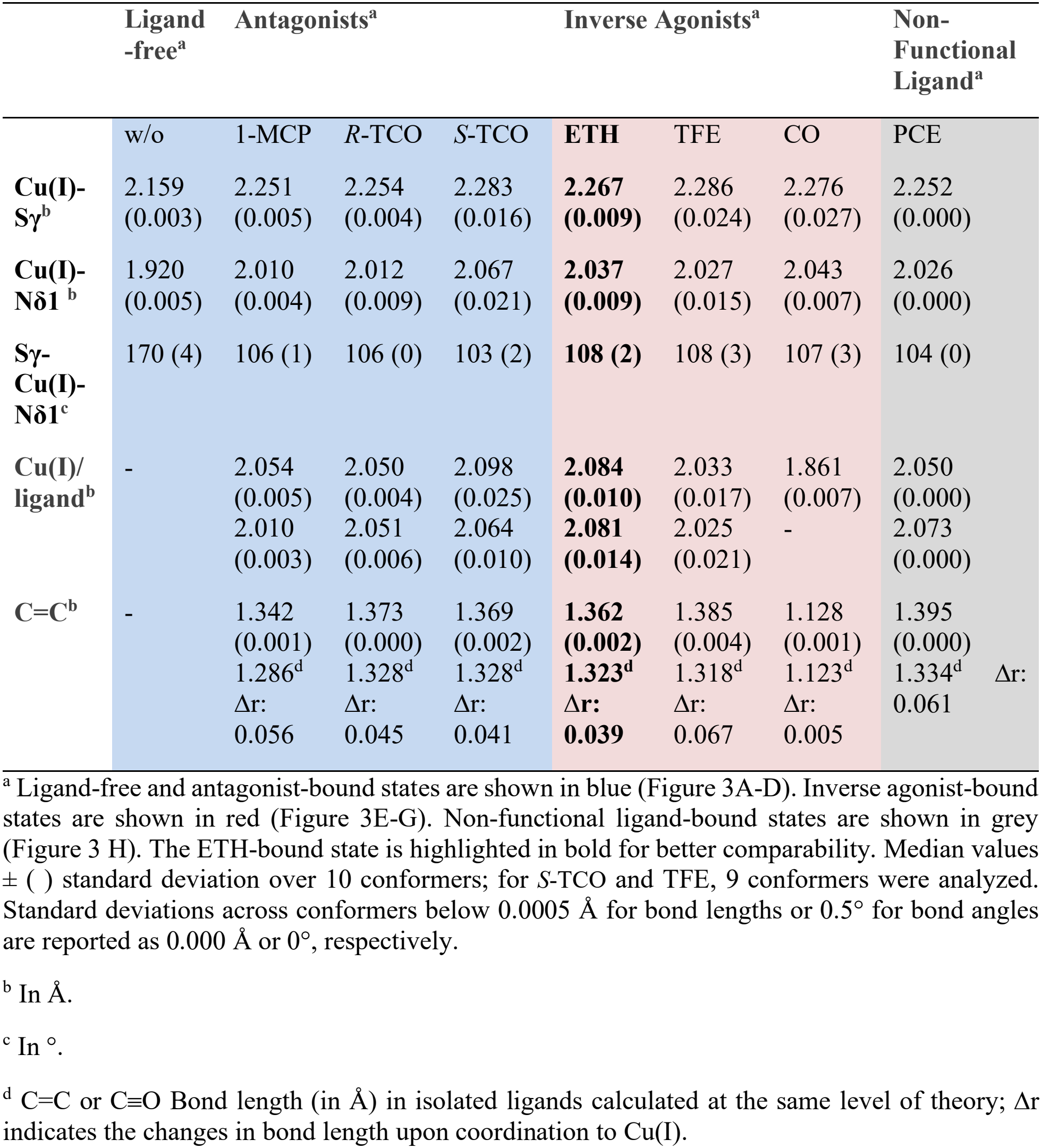
Cu(I) coordination distances and angles in the Cu(I)-binding site/ligand model complexes and selected bond lengths of the isolated ligands calculated at the ωB97X-D/def2-TZVPP level of theory, including IEFPCM water solvation.

The Cu(I)-binding site/H_2_O model adopts a geometry with a Sγ-Cu(I)-Nδ1 angle of approximately 148°, Cu(I)-Sγ and Cu(I)-Nδ1 distances of 2.20 Å and 1.97 Å, respectively, and Cu(I)-O distances of 2.52 Å (SI Table S10). Because the Cu(I)-O distance of 2.52 Å is not consistent with the experimental data reported by Cutsail et al.^19^, the Cu(I)-binding site/w/o model was used for subsequent comparisons.

Alkenes coordinate to Cu(I) in an η^2^ fashion, engaging both carbons of the C=C bond. The resulting Sγ-Cu(I)-Nδ1 angles are approximately 103-108°, and the Cu(I)-C distances range from 2.01 to 2.10 Å (Table 1, Figure 3), consistent with previously reported computational and experimental structures of Cu(I)/ETH^19, 112–116^, Cu(I)/1-MCP^41^, and Cu(I)/TCO^117, 118^ complexes. Coordination to Cu(I) elongates the C=C bond by approximately 0.04 to 0.07 Å relative to the corresponding free ligand (Table 1), consistent with population of the alkene π* orbital through metal-to-ligand π back-donation. The Cu(I)-Sγ and Cu(I)-Nδ1 distances increase to 2.25 to 2.29 Å and 2.01 to 2.07 Å, respectively (Table 1, Figure 3), also falling within the range reported for comparable Cu(I)/ETH^19, 113–115^ and Cu(I)/1-MCP^41^ complexes.

CO coordinates to Cu(I) in an η^1^ fashion through its carbon atom, resulting in an Sγ-Cu(I)-Nδ1 angle of approximately 107° and a Cu(I)-C distance of approximately 1.86 Å (Table 1, Figure 3). These values are consistent with previously reported DFT^119^ and EXAFS^114^ data. The C≡O bond is elongated by only 0.005 Å relative to free CO (Table 1), indicating that the structural perturbation of CO upon coordination is considerably smaller than that observed for the alkenes. The Cu(I)-Sγ and Cu(I)-Nδ1 distances are 2.28 Å and 2.04 Å, respectively (Table 1, Figure 3).

The close agreement of the DFT-optimized Cu(I)-binding site complexes of ETH, 1-MCP, and TCO with available experimental and computational data supports the structural reliability of the applied DFT protocol for the Cu(I)-containing model systems. Although directly comparable reference data for TFE, PCE, and CO in an equivalent Cu(I)-binding site environment are limited in this binding-site context, the corresponding Cu(I)/ligand, Cu(I)-Sγ, and Cu(I)-Nδ1 distances remain within the coordination regime established by the experimentally and computationally characterized ETH, 1-MCP, and TCO complexes (Table 1). These results support the structural plausibility of the calculated ligand complexes and provide a basis for their subsequent comparison in terms of metal-ligand electronic interactions.

#### Geometric Distortions and Steric Compatibility of Weak Antagonists and Non-Functional Ligands

The asymmetric substituent pattern of 1-MCP around the C=C bond, arising from its methyl substituent and cyclopropene ring, is expected to result in inequivalent Cu(I)-C distances upon coordination. This asymmetry is reproduced by both the CC and DFT calculations (SI Tables S3, S5, and S7). In contrast, ETH exhibits nearly equivalent Cu(I)-C distances, indicating that the Cu(I)-binding site model can accommodate a symmetric η^2^-alkene coordination geometry (SI Tables S3, S5, S7, and Table 1). Accordingly, pronounced asymmetry in Cu(I)-C distances of the other constitutionally symmetric alkenes investigated here, including both enantiomers of TCO, TFE and PCE, may reflect ligand-specific interactions with the asymmetric Cu(I)-binding site.

The DFT-optimized complexes nevertheless revealed ligand-dependent differences in Cu(I)-C distances. *R*-TCO exhibited nearly equivalent Cu(I)-C distances of 2.05 Å, whereas *S*-TCO showed a more asymmetric coordination geometry, with Cu(I)-C distances of 2.10 Å and 2.06 Å (Table 1, Figure 3). PCE displayed a similar, albeit less pronounced, asymmetry, with Cu(I)-C distances of 2.05 Å and 2.07 Å, compared to 2.03 Å for both Cu(I)-C distances in TFE (Table 1, Figure 3). These differences suggest that *S*-TCO and PCE experience greater geometric constraints in the modeled Cu(I)-binding site than *R*-TCO and TFE.

We therefore examined the steric compatibility of the ligands with the Cu(I)-binding site. Inspection of the structures generated as starting configurations for CREST sampling revealed pronounced steric overlaps for *S*-TCO and PCE with the Cu(I)-binding site model, involving the cysteine 65 backbone and the histidine 69 imidazole ring (SI Figure S9A and B). In contrast, the corresponding starting structures of the other ligands examined here (*R*-TCO, TFE, ETH and CO) showed fewer contacts with the cysteine 65 backbone and reduced or no steric overlap with the histidine 69 side chain (SI Figure S9C, D, G and H). One of the two 1-MCP starting structures also showed this property (SI Figure S9E). Note that the DFT optimizations were performed on both 1-MCP starting structures. As described above, only the 10 conformers with the longest C=C bonds were selected for follow-up analyses; all these conformers originated from the starting structure that exhibited fewer contacts. Together, these observations indicate that *S*-TCO and PCE are less sterically compatible with the modeled Cu(I)-binding environment, whereas *R*-TCO, 1-MCP, TFE, ETH and CO can be accommodated without pronounced steric overlap.

On this basis, subsequent comparative analyses were restricted to the ligand complexes that could be accommodated without pronounced steric conflicts: 1-MCP, *R*-TCO, ETH, TFE and CO. These complexes retained a well-defined Cu(I) coordination environment and, therefore, provided a consistent structural basis for comparing antagonist and inverse-agonist interactions without introducing additional uncertainty from severe steric overlap or partial disruption of the Cu(I) coordination sphere. Note that this analysis was not intended to assign a thermodynamic binding penalty or functional activity, but rather to identify model configurations suitable for a controlled comparison of Cu(I)/ligand electronic interactions.

#### Subtle Geometric Differences between Inverse Agonist and Antagonist Complexes

The Cu(I)-binding site complexes of the inverse agonists ETH, TFE, and CO exhibit Cu(I)-Sγ and Cu(I)-Nδ1 distances approximately 0.02 Å longer, on average, than those observed for the antagonist-bound complexes with 1-MCP and *R*-TCO (Table 1, Figures 3 and 4). Experimental spectroscopic data indicate that ETH coordination increases the Cu(I)-Nδ1 distance by approximately 0.077 Å, from 1.948 to 2.025 Å.^19^ The corresponding ligand-free and ETH-bound structures in our DFT calculations qualitatively reproduce this change in the Cu(I)-Nδ1 distance, with some overestimation (Figure 4B). The TFE and CO complexes exhibit Cu(I)-Nδ1 distances that are comparable to those observed for the ETH complex, whereas the antagonist complexes with 1-MCP and *R*-TCO retain shorter Cu(I)-Nδ1 distances. Thus, although the absolute changes are small, the Cu(I) coordination sphere exhibits a consistent tendency toward greater Cu(I)-Nδ1 and Cu(I)-Sγ distances in the inverse-agonist complexes.

**Figure 4.**
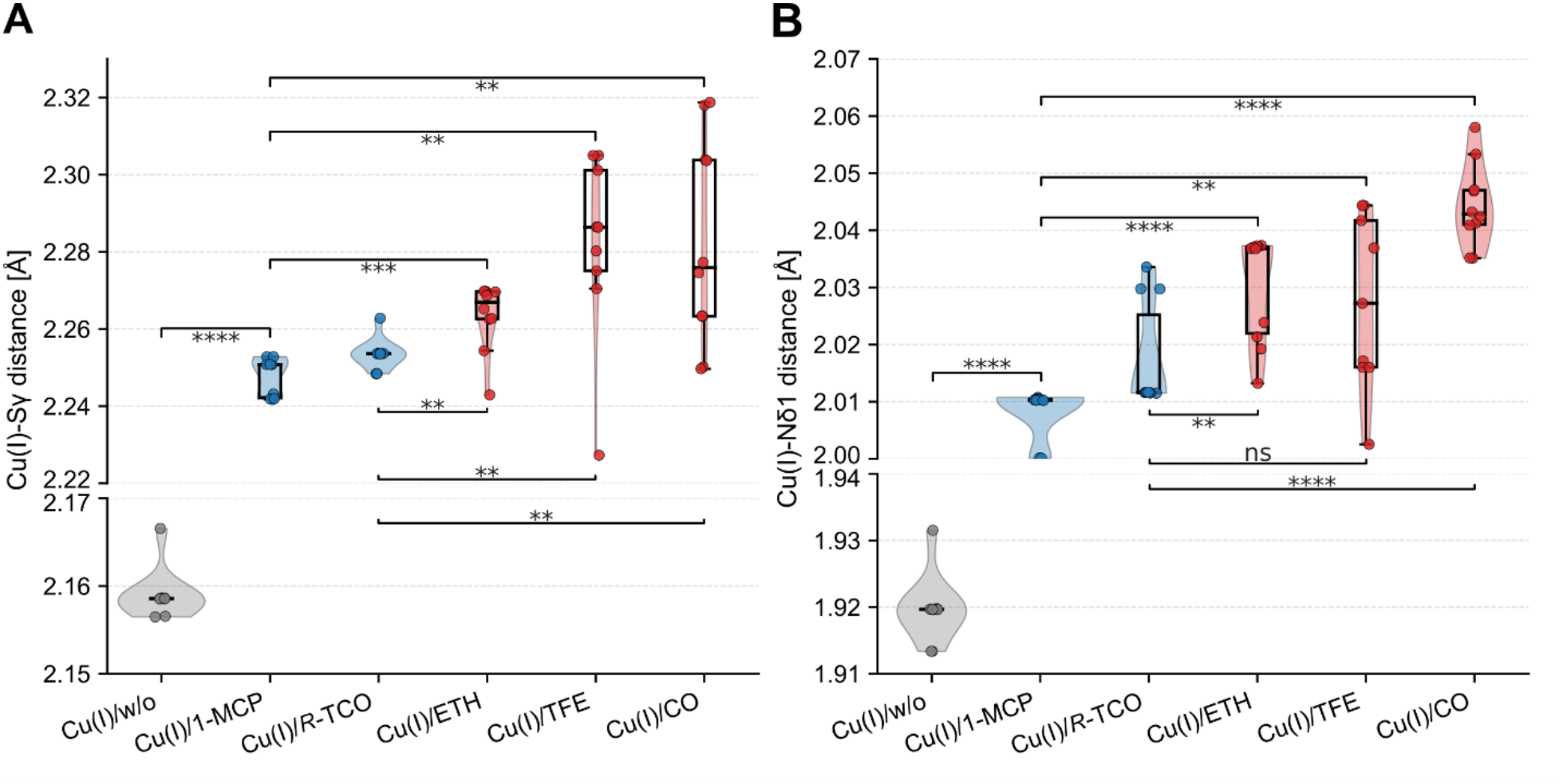
**(A)** Cu(I)-Sγ and **(B)** Cu(I)-Nδ1 coordination distances in the Cu(I)-binding site/ligand model complexes calculated at the ωB97X-D/def2-TZVPP level of theory, including IEFPCM water solvation. Ligand-free complexes are shown in grey, antagonist complexes in blue, and inverse-agonist complexes in red. Statistical significance was assessed using a two-sided Welch’s t-test. Each state comprised 10 conformers, except the Cu(I)/TFE, for which 9 conformers were available. Significance levels are indicated by asterisks: ** p < 0.01, *** p < 0.001, and **** p < 0.0001. Nonsignificant comparisons are marked in the figures.

This comparison is restricted to the sterically compatible complexes. The *S*-TCO complex, although formed by an antagonist, shows Cu(I)-Sγ and Cu(I)-Nδ1 distances at the upper end of the series (2.283 Å and 2.053 Å; Table 1), together with the asymmetric Cu(I)-C distances noted above. Its elongated coordination distances therefore reflect the geometric constraints of accommodating this enantiomer rather than the electronic redistribution observed for the inverse agonists. This seems to illustrate that the coordination distances alone are not a functional descriptor by themselves and motivated the electronic analysis below.

As the Cu(I)-binding site models differ primarily in the identity of the coordinated ligand, these observations raise the possibility that ligand identity modulates the geometry and electronic structure of the Cu(I) coordination sphere. Previous studies have shown that ancillary ligands can influence the interaction between Cu(I) and ETH^113, 120^. We, therefore, hypothesize that differences in Cu(I)/ligand interactions between inverse agonists and antagonists may be accompanied by changes in the interactions between Cu(I) and the protein-derived coordinating residues.

To assess the sensitivity of the observed trends to the conformer selection criterion, the geometric analysis was repeated for the ten lowest-energy conformers of each complex instead of the ten conformers exhibiting the longest C=C bonds (or C≡O bonds for CO). The trend toward increased Cu(I)-Sγ and Cu(I)-Nδ1 distances for inverse agonists was retained, although the differences between the median values were less pronounced (SI Table S11). However, selection based on the total conformer energy also accounts for energetic contributions arising from the conformation of the truncated protein backbone and is therefore less specific to Cu(I)-ligand interactions. This is reflected in the longer Cu(I)-ligand distances and shorter C=C bonds observed for some complexes compared with those selected based on maximum C=C bond length.

To characterize the Cu(I)-binding site/ligand interactions at the electronic structure level, we considered the bonding of Cu(I)/alkene and Cu(I)/carbonyl complexes within the framework of the Dewar-Chatt-Duncanson (DCD) model.^68, 69^ This model describes metal/ligand bonding in terms of two complementary orbital interactions: (i) ligand-to-metal σ donation from a ligand donor orbital, the alkene C=C π orbital or the carbon lone-pair orbital of CO, into an acceptor orbital on Cu(I), and (ii) metal-to-ligand π back-donation from occupied Cu(I) d orbitals into the ligand π* orbital. For coordinated alkenes, variation in the relative contributions of these interactions spans a continuum from predominantly π-complex-like bonding, in which the C=C bond retains substantial double-bond character, toward stronger metal-to-ligand back-donation and increasingly metallacyclopropane-like bonding character.

All alkenes in the Cu(I)-binding site complexes exhibited C=C bond elongation relative to their corresponding free ligands, consistent with perturbation of the alkene π bond upon Cu(I) coordination. However, the magnitude of C=C elongation alone did not clearly distinguish the inverse agonists from the antagonists (Table 1). This likely reflects the structural variety of the ligands, including differences in ring strain and steric constraints in 1-MCP and TCO and substitution effects in ETH and TFE. Additionally, C=C bond elongation is not directly transferable as a quantitative descriptor to the Cu(I)/CO interaction, for which the response is governed by a different ligand orbital manifold. We, therefore, performed NBO analysis on the optimized complexes to characterize the individual σ-donor and π-acceptor interactions and to determine whether the resulting ligand orbital occupancies provide a more discriminating electronic descriptor of inverse agonist versus antagonist coordination.

#### Natural Bond Orbital Analysis of Cu(I)-Binding Site Ligand Model Complexes: σ Donation and π Back-Donation

To characterize the Cu(I)/ligand interactions beyond geometric descriptors, natural bond orbital (NBO) analyses^84–86^ were performed for all Cu(I)-binding site/ligand model complexes. We focused on two complementary electronic interaction components: (i) ligand-to-Cu(I) σ donation and (ii) Cu(I)-to-ligand π back-donation. The σ donor NBO vacancies and π acceptor NBO occupancies of the ligands in the Cu(I)-binding site/ligand complexes were examined as descriptors of σ donation and π back-donation. Interestingly, even in isolation, some of the investigated ligands exhibit donor NBO occupancies below the expected value of ∼2.00 e and acceptor NBO occupancies above the expected value of ∼0.00 e due to intraligand electron delocalization (Figure 5). This could indicate that the ligands are intrinsically different between the classes, causing a distinct effect upon binding. To quantify the population changes upon Cu(I)-coordination, the σ donor NBO vacancies and π acceptor NBO occupancies of the Cu(I)-binding site/ligand complexes were corrected to the corresponding isolated ligand calculated at the same level of theory. Thus, the coordination-induced change in σ donor NBO vacancies was calculated as Δvac = vac(free ligand) - vac(complex) and the change in π acceptor NBO occupancies was calculated as Δocc = occ(complex) - occ(free ligand).

**Figure 5.**
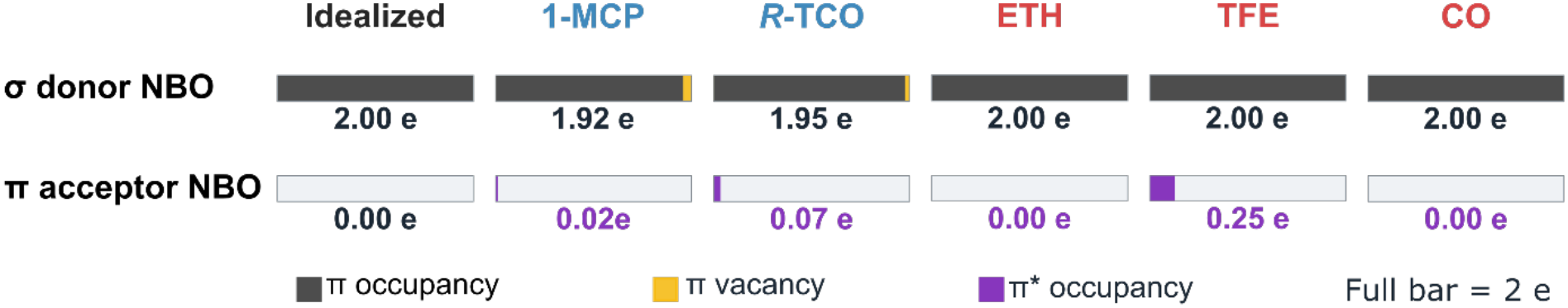
NBO occupancies and vacancies of the isolated ligands. Calculated occupancies of the σ donor and π acceptor NBOs compared with their idealized occupancies of 2.0 and 0.0 e, respectively. Dark gray and yellow indicate the occupancy and vacancy of the σ donor NBO, respectively, whereas purple indicates the occupancy of the π acceptor NBO. The full bar width corresponds to 2.00 e. Numerical values below the bars indicate the calculated NBO occupancies in electrons.

The corresponding donor-acceptor stabilization energies, *E*^(2)^, were additionally evaluated to compare the relative contributions of ligand-to-Cu(I) σ-donation and Cu(I)-to-ligand π-back-donation to donor-acceptor stabilization.

#### Distinct σ Donor and π Acceptor Signatures of ETR1 Ligands in Cu(I)-Binding Site/Ligand Model Complexes

The bare or uncorrected NBO-derived electronic descriptors of the Cu(I)-binding site/ligand model complexes do not distinguish between the functional classes of the investigated ligands (SI Figure S10A, B, C). In contrast, the natural charge of Cu(I), which is unaffected by the ligands’ intrinsic electronic structure and reports on the Cu(I) side of interaction, shows a clear distinction between the ligand classes (SI Figure S10D). Referencing the descriptors to the corresponding free ligand values (Figure 6) revealed a clear separation between ligand classes:

**Figure 6.**
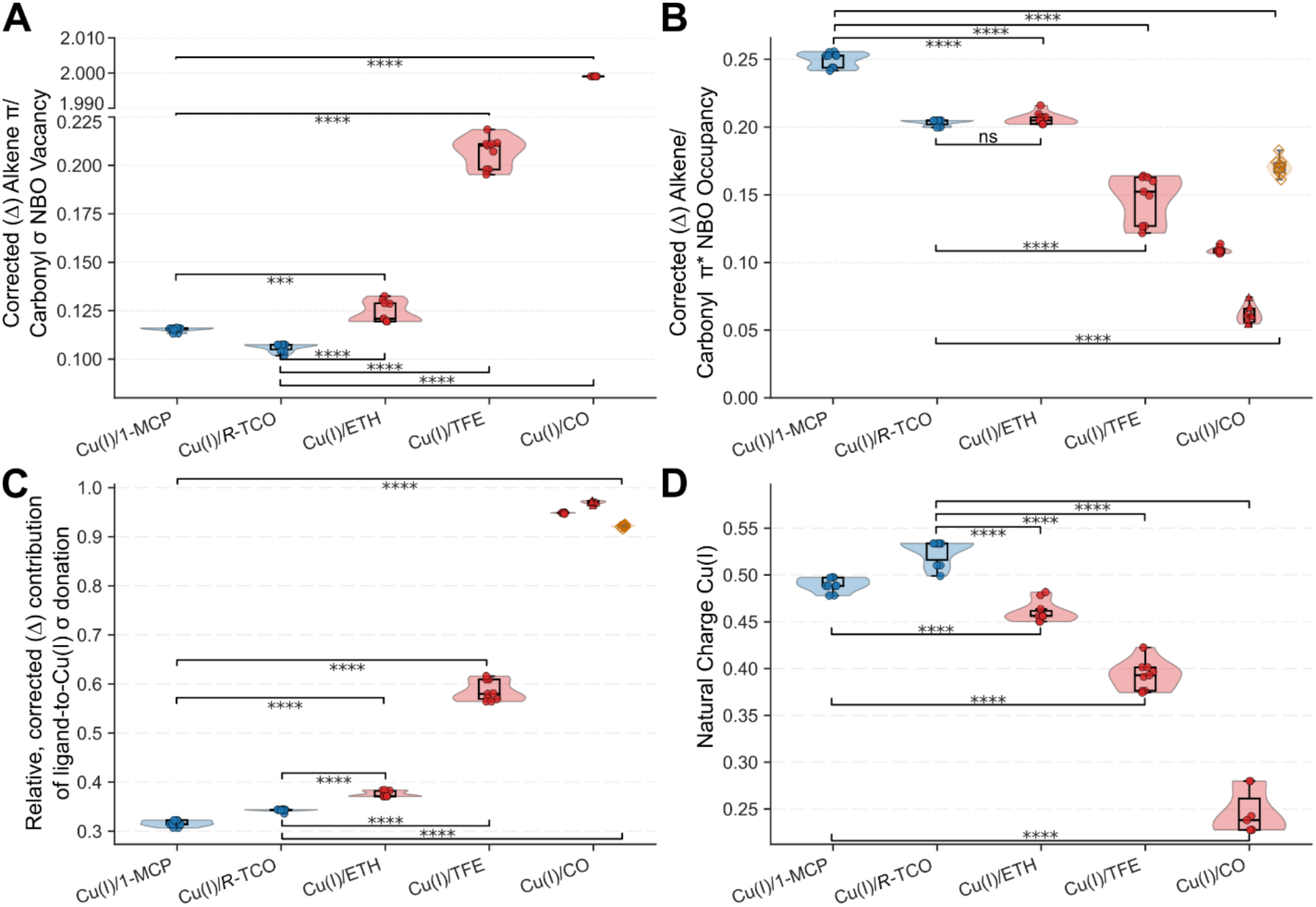
Corrected (Δ) NBO-derived electronic descriptors of the Cu(I)-binding site/ligand model complexes at the ωB97X-D/def2-TZVPP level of theory, including IEFPCM water solvation. **(A)** Corrected population deficit (Δ“vacancy”) of the alkene C=C π or CO carbon lone-pair donor NBO, calculated as Δvac = vac(free ligand) - vac(complex), with vac(free ligand) taken from Figure 5. **(B)** Occupancy of the corresponding ligand’s π* acceptor NBOs, calculated as occ(complex) - occ(free ligand), with occ(free ligand) taken from Figure 5. **(C)** Relative corrected, population-based contribution of ligand-to-Cu(I) electron donation to the combined ligand orbital population changes, calculated as the ligand π/σ NBO population deficit divided by the sum of the ligand π/σ donor NBO population deficit and π* acceptor NBO population. **(D)** NBO natural charge of Cu(I) in the corresponding complexes. Antagonist-bound complexes are colored in blue, and inverse-agonist complexes in red. Yellow denotes the summed occupancy change of the two CO π acceptor NBOs. Each state comprised 10 conformers, except the Cu(I)/TFE, for which 9 conformers were available. For Cu(I)/CO, a full vacancy was assumed because the Cu(I)/CO bonding NBO assignment prevented the identification of a separate CO donor NBO. Statistical significance was assessed using a two-sided Welch’s t-test. Significance levels are indicated by asterisks: ** p < 0.01, *** p < 0.001, and **** p < 0.0001. Nonsignificant comparisons are marked in the figures.

Across the ligand series, the Cu(I)-binding site complexes exhibit contributions from both ligand-to-Cu(I) σ donation and Cu(I)-to-ligand π back-donation, with their relative magnitudes varying between the ligand classes. The electronic descriptors obtained for the Cu(I)-binding site/ETH complexes are consistent with those reported previously for a comparable Cu(I)/ETH complex.^121^ Within the present ligand series, the corresponding NBO-derived descriptors for 1-MCP, *R*-TCO, ETH, TFE and CO are compared in Figure 6.

#### Electronic Differences between Inverse Agonist and Antagonist Complexes

The NBO-derived electronic descriptors reveal systematic differences between the ligand classes. The inverse agonists ETH, TFE, and CO exhibit, on average, larger ligand occupancy deficits (vacancy) in the ligands’ π or σ donor NBOs (Figure 6A), lower occupancies of the ligand π* acceptor NBO (Figure 6B), and lower natural charges on Cu(I) (Figure 6D) than the antagonists 1-MCP and *R*-TCO. Taken together, these descriptors are consistent with a greater contribution of ligand-to-Cu(I) σ donation and a smaller contribution of Cu(I)-to-ligand π back-donation in the inverse-agonist-bound complexes (Figure 6A, B, C). The lower natural charges on Cu(I) further indicate greater electron density localized at the Cu(I) center within the NBO partitioning scheme. Conversely, the antagonist complexes exhibit smaller ligand occupancy deficits (vacancy) in the ligands’ π donor NBO (Figure 6 A), higher occupancies of the ligands’ π* acceptor NBO (Figure 6B), and higher natural charges on Cu(I) (Figure 6D), consistent with a relatively greater contribution from Cu(I)-to-ligand π back-donation (Figure 6C).

The Cu(I)-binding site/w/o state was excluded in this analysis because of the lack of Cu(I)/ligand interactions. Additionally, the natural charge on Cu(I) reflects its fully coordinated environment; i.e., it provides no direct quantitative measure of ligand-to-metal charge transfer when comparing different geometries. For further details, see Supporting Information and SI Figure S11.

Consistent with the NBO occupancy analysis, second-order perturbation analysis revealed distinct donor-acceptor stabilization energy patterns across antagonists and inverse agonists: Differences in the *E*^(2)^ values associated with ligand-to-Cu(I) σ donation, and its relative contribution to the sum of the *E*^(2)^ values for σ donation and π back-donation, provided additional discrimination between inverse agonists and antagonists (Tables 2 and 3). Because the Cu(I) acceptor is described by several LP*(Cu(I)) NBOs, ligand-to-Cu(I) donation is distributed over more than one donor-acceptor entry in some complexes, and the number of entries therefore reflects the NBO partitioning of the Cu(I) acceptor set rather than a larger number of physically distinct interactions. All comparisons below, including the relative contributions in Table 3, are based on the single strongest donor-acceptor interaction of each interaction type, defined as *E^(2)^_max_ = max_(i,j)∊S_ E^(2)^_i⟶j_*. Where *S* denotes the set of donor-acceptor pairs associated with either σ donation or π back-donation.

**Table 2:** Conformer-averaged second-order NBO stabilization energies *E*^(2)^ associated with ligand-to-Cu(I) σ donation at the ωB97X-D/def2-TZVPP level of theory, including IEFPCM water solvation.

|  | **Donor(i)** | **Acceptor(j)** | ***E*<sup>(2)a</sup>** | **SD(*E*<sup>(2)</sup>)**<sup>a, b</sup> | ***E*(j)-*E*(i)**<sup>c</sup> | ***F*(i,j)**<sup>c</sup> |
|---|---|---|---|---|---|---|
| **1-MCP** | π(C2-C3) | LP*(Cu(I)) | **42.10** | 2.03 | 0.52 | 0.14 |
|  | π(C2-C3) | LP*(Cu(I)) | 26.20 | 0.52 | 0.75 | 0.13 |
|  | π(C2-C3) | LP*(Cu(I)) | 24.32 | 1.57 | 0.72 | 0.12 |
| ***R*-TCO** | π(C1-C2) | LP*(Cu(I)) | **60.36** | 0.90 | 0.75 | 0.19 |
| **ETH** | π(C1-C2) | LP*(Cu(I)) | **61.35** | 1.94 | 0.73 | 0.19 |
| **TFE** | π(C1-C2) | LP*(Cu(I)) | **62.80** | 7.70 | 0.65 | 0.19 |
|  | π(C1-C2) | LP*(Cu(I)) | 53.66 | 4.65 | 0.80 | 0.19 |
|  | π(C1-C2) | LP*(Cu(I)) | 30.06 | 6.04 | 0.83 | 0.14 |
| **CO**<sup>d</sup> | LP(C1) | LP*(Cu(I)) | - |  | - | - |

<sup>a</sup> In kcal mol<sup>-1.</sup>
<sup>b</sup> Standard deviation over 10 conformers; for TFE, 9 conformers were analyzed.
<sup>c</sup> In a.u.
<sup>d</sup> Not applicable due to Cu(I)/ligand bonding NBO assignment.

**Table 3:** Conformer-averaged second-order NBO stabilization energies associated with Cu(I)-to-ligand π back-donation at the ωB97X-D/def2-TZVPP level of theory, including IEFPCM water solvation.

|  | **Donor(i)** | **Acceptor(j)** | ***E*<sup>(2)a</sup>** | **SD(*E*<sup>(2)</sup>)**<sup>a, b</sup> | ***E*(j)-*E*(i)<sup>c</sup>** | ***F*(i,j)<sup>c</sup>** | **Rel. contr.**<sup>d</sup> |
|---|---|---|---|---|---|---|---|
| **1-MCP** | LP(Cu(I)) | π*(C2-C3) | **50.64** | 0.84 | 0.42 | 0.13 | **0.4540** |
| ***R*-TCO** | LP(Cu(I)) | π*(C1-C2) | **50.37** | 0.90 | 0.41 | 0.13 | **0.5451** |
| **ETH** | LP(Cu(I) | π*(C1-C2) | **45.82** | 0.86 | 0.42 | 0.12 | **0.5725** |
| **TFE** | LP(Cu(I)) | π*(C1-C2) | **51.71** | 3.91 | 0.42 | 0.14 | **0.5484** |
| **CO** | LP(Cu(I)) | π*(C1-O2) | **21.40** | 0.49 | 0.46 | 0.09 | - |
|  | LP(Cu(I)) | π*(C1-O2) | 14.66 | 1.14 | 0.46 | 0.07 | - |

<sup>a</sup> In kcal mol<sup>-1.</sup>
<sup>b</sup> Standard deviation over 10 conformers; for TFE, 9 conformers were analyzed.
<sup>c</sup> In a.u.
<sup>d</sup> Relative, energy-based contribution of ligand-to-Cu(I) stabilization to the combined stabilization between Cu(I) and ligands, calculated as the strongest ligand-to-Cu(I) stabilization divided by the sum of the strongest ligand-to-Cu(I) and Cu(I)-to-ligand stabilization.

In particular, the Cu(I)-binding site/antagonist complexes showed lower *E*^(2)^ values for the ligand-to-Cu(I) σ donation than the Cu(I)-binding site/inverse agonist complexes (Table 2). In the Cu(I)-binding site/1-MCP and /TFE model complexes, the π donor NBO involved in ligand-to-Cu(I) σ donation was coupled to three acceptor NBOs of Cu(I), whereas σ donation in the other complexes was dominated by a single donor-acceptor interaction (Table 2). Despite comparable or smaller donor-acceptor orbital-energy gaps (*E*(*j*)*-E*(*i*)), 1-MCP exhibited weaker donor-acceptor coupling (*F*(*i,j*)). Conversely, the smaller donor-acceptor orbital-energy gaps in ETH- and TFE-bound complexes compared with *R*-TCO-bound complexes favored greater stabilization through ligand-to-Cu(I) σ donation. The TFE-bound complexes showed the highest stabilization, consistent with the corrected (Δ) NBO-derived electronic descriptors above. For the CO-bound complexes, the investigated interaction was represented as a Cu(I)/CO bonding NBO; therefore, no corresponding stabilization energy value was reported.

For Cu(I)-to-ligand π back-donation, *E*^(2)^ values were generally higher in Cu(I)-binding site/antagonist complexes than in Cu(I)-binding site/inverse agonist complexes, except for the Cu(I)-binding site/TFE complexes, showing comparatively higher donor-acceptor coupling. The greater orbital overlap in 1-MCP compared to ETH is consistent with findings reported for comparable complexes.^41^ Although TFE exhibited the largest stabilization energies, the relative contribution of ligand-to-Cu(I) stabilization to the combined stabilization between Cu(I) and ligands retained the distinction between ligand classes, increasing from antagonists to inverse agonists (Table 3).

Overall, only considering the largest stabilization energy of each complex supports the trends across ligand classes observed by the corrected (Δ) NBO-derived electronic descriptors and helps rationalize the differences in donor-acceptor coupling and orbital-energy gaps. We note, however, that when all donor-acceptor entries per complex are summed, this increases the apparent ligand-to-Cu(I) stabilization for 1-MCP and TFE, for which the interaction is distributed over three entries, and the ordering by ligand class is then no longer recovered. The occupancy-based descriptors in Figure 6, which are independent of this partitioning, are therefore used as the primary basis for the comparison, with the stabilization energies as supporting evidence.

Because the comparison of the corrected (Δ) NBO-derived electronic descriptors revealed systematic differences between the ligand classes while the raw NBO-derived electronic descriptors did not, we further analyzed the isolated ligands.

For the inverse agonists ETH and TFE, the alkene π bond was represented by a nearly doubly occupied π NBO, denoted π(C1-C2), while the carbon-centered lone-pair NBO in CO was denoted LP(C1) (Figure 5 and Table 4). In contrast, the isolated 1-MCP molecule exhibited appreciable delocalization involving the alkene π NBO. The π(C2-C3) donor NBO showed an occupancy below 2.00 e, accompanied by a small but non-zero occupancy of the π*(C2-C3) acceptor NBO (Figure 5 and Table 4). Second-order perturbation analysis identified two dominant classes of donor-acceptor interactions contributing to this delocalization: (i) π(C2-C3) → σ*(C-H) interactions involving acceptor NBOs with ring and methyl C-H antibonding orbitals and (ii) σ(C-H) →π*(C2-C3) interactions (Table 4 and Figure 7A).

**Figure 7.**
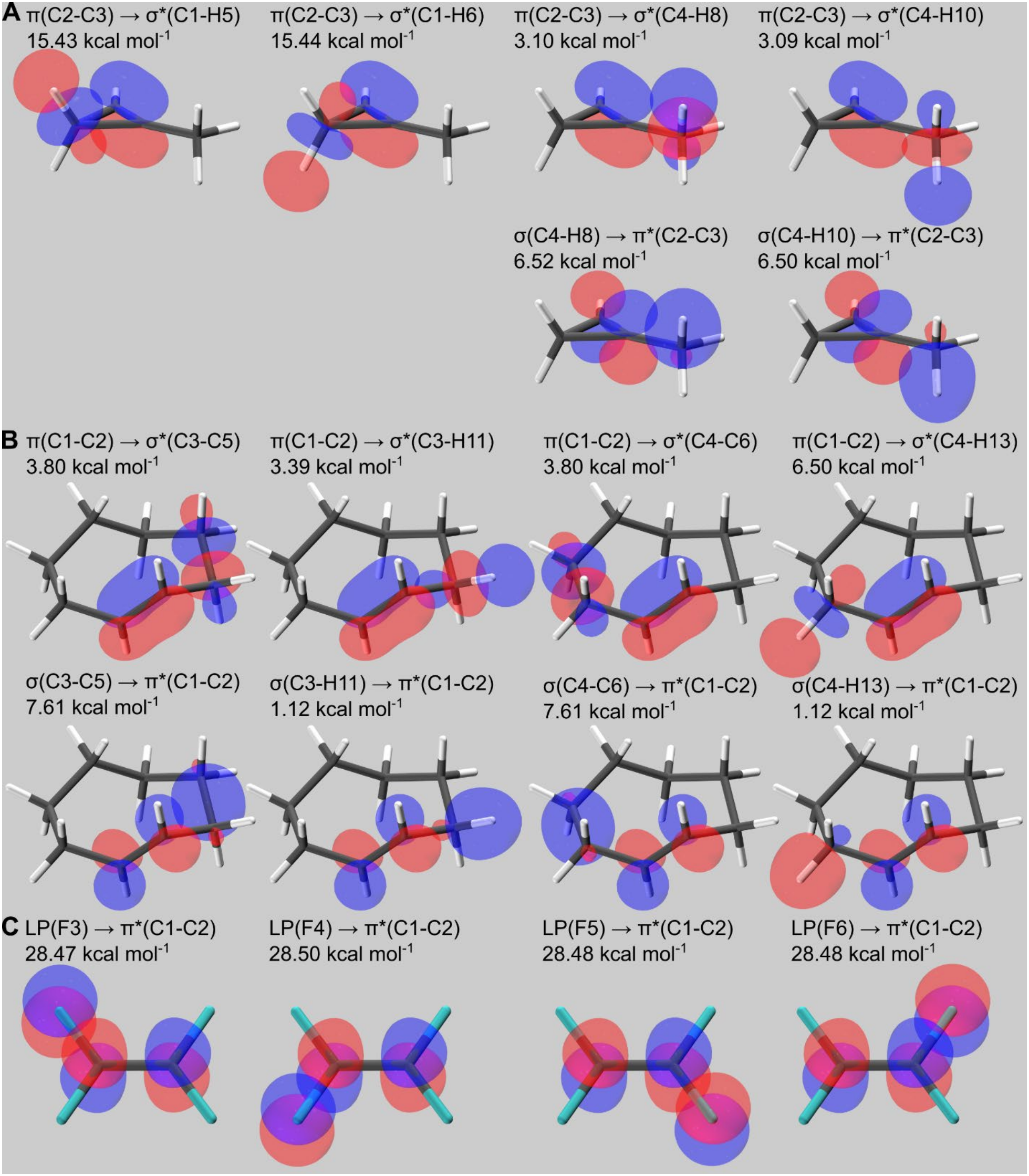
Representative donor-acceptor NBO interactions contributing to the second-order perturbation stabilization energies, *E*^(2)^, reported in Table 4. Isosurfaces are shown for the donor NBO (*i*) and the corresponding acceptor NBO (*j*) for the dominant delocalization pathways identified by NBO analysis: π(C-C) →σ*(C-H)/(C-C) and σ(C-H)/(C-C) →π*(C-C) interactions for **(A)** 1-MCP and **(B)** *R*-TCO. **(C)** LP(F)→π*(C-C) interactions for TFE.

**Table 4.** NBO donor-acceptor interactions and second-order perturbation stabilization energies, *E*^(2)^, for isolated ligand structures calculated at the ωB97X-D/def2-TZVPP level of theory, including IEFPCM water solvation.^a^.

|  | **Donor(*i*)** | **ED<sup>a, b</sup>** | **Acceptor** | **ED<sup>a,b</sup>** | ***E*<sup>(2)c</sup>** | ***E*(j)-*E*(i)<sup>d</sup>** | ***F*(i,j)<sup>d</sup>** |
|---|---|---|---|---|---|---|---|
| **1-MCP** | π(C2-C3) | **1.91728** | σ*(C1-H5) | 0.03483 | 15.43 | 0.81 | 0.101 |
|  | π(C2-C3) | **1.91728** | σ*(C1-H6) | 0.03484 | 15.44 | 0.81 | 0.101 |
|  | π(C2-C3) | **1.91728** | σ*(C4-H8) | 0.00896 | 3.10 | 0.80 | 0.045 |
|  | π(C2-C3) | **1.91728** | σ*(C4-H10) | 0.00896 | 3.09 | 0.80 | 0.045 |
|  | σ(C4-H8) | 1.97430 | π*(C2-C3) | **0.02171** | 6.52 | 0.72 | 0.061 |
|  | σ(C4-H10) | 1.97435 | π*(C2-C3) | **0.02171** | 6.50 | 0.72 | 0.061 |
| ***R*-TCO** | π(C1-C2) | **1.95371** | σ*(C3-C5) | 0.01930 | 3.80 | 0.76 | 0.048 |
|  | π(C1-C2) | **1.95371** | σ*(C3-H11) | 0.01488 | 3.39 | 0.80 | 0.047 |
|  | π(C1-C2) | **1.95371** | σ*(C4-C6) | 0.01930 | 3.80 | 0.76 | 0.048 |
|  | π(C1-C2) | **1.95371** | σ*(C4-H13) | 0.01488 | 3.39 | 0.80 | 0.047 |
|  | σ(C3-C5) | 1.96810 | π*(C1-C2) | **0.06946** | 7.61 | 0.79 | 0.070 |
|  | σ(C3-H11) | 1.98034 | π*(C1-C2) | **0.06946** | 1.12 | 0.71 | 0.025 |
|  | σ(C4-C6) | 1.96811 | π*(C1-C2) | **0.06946** | 7.61 | 0.79 | 0.070 |
|  | σ(C4-H13) | 1.98034 | π*(C1-C2) | **0.06946** | 1.12 | 0.71 | 0.025 |
| **ETH** | π(C1-C2) | **1.99911** | -<sup>e</sup> | -<sup>e</sup> | -<sup>e</sup> | -<sup>e</sup> | -<sup>e</sup> |
|  | -<sup>e</sup> | -<sup>e</sup> | π*(C1-C2) | **0.00000** | -<sup>e</sup> | -<sup>e</sup> | -<sup>e</sup> |
| **TFE** | π(C1-C2) | **1.99755** | -<sup>e</sup> | -<sup>e</sup> | -<sup>e</sup> | -<sup>e</sup> | -<sup>e</sup> |
|  | LP(F3) | 1.93174 | π*(C1-C2) | **0.25272** | 28.47 | 0.58 | 0.120 |
|  | LP(F4) | 1.93169 | π*(C1-C2) | **0.25272** | 28.50 | 0.58 | 0.120 |
|  | LP(F5) | 1.93172 | π*(C1-C2) | **0.25272** | 28.48 | 0.58 | 0.120 |
|  | LP(F6) | 1.93172 | π*(C1-C2) | **0.25272** | 28.48 | 0.58 | 0.120 |
| **CO** | LP(C1) | **1.99903** | -<sup>e</sup> | -<sup>e</sup> | -<sup>e</sup> | -<sup>e</sup> | -<sup>e</sup> |
|  | -<sup>e</sup> | -<sup>e</sup> | π*(C1-O2) | **0.00000** | -<sup>e</sup> | -<sup>e</sup> | -<sup>e</sup> |

<sup>a</sup> Population values of ligand π/σ and π\* orbitals are marked in bold.
<sup>b</sup> In e.
<sup>c</sup> In kcal mol<sup>-1</sup>
<sup>d</sup> In a.u.
<sup>e</sup> Not applicable due to the lack of donor-acceptor interactions

These results are consistent with a previous CCSD/aug-cc-pVDZ NBO analysis of 1-MCP, which reported a reduced π(C2-C3) occupancy of 1.9238 e and a small π*(C2-C3) occupancy of 0.0265 e.^122^ The study also identified π(C2-C3) →σ*(C-H) and σ(C-H) →π*(C2-C3) interactions, with representative second-order stabilization energies of 17.32 kcal mol^-1^ and 6.0 kcal mol^-1^, respectively. Such donor-acceptor interactions are characteristic of π electron delocalization in strained alkenes and provide an electronic explanation for the reduced localization of the alkene π bond in 1-MCP.^122^

A related pattern of π →σ* and σ →π* mixing was observed for *R*-TCO, although the acceptor and donor manifolds involved differ: in 1-MCP, the delocalization proceeds exclusively through σ(C-H)/σ*(C-H) orbitals, whereas in *R*-TCO, σ(C-C)/σ*(C-C) orbitals contribute alongside σ(C-H)/σ*(C-H) ones (Table 4 and Figure 7B). However, the alkene σvdonor NBO, denoted as π(C1-C2), retained a higher electron occupancy than that of 1-MCP, despite a larger occupancy of the corresponding π*(C1-C2) acceptor NBO. In 1-MCP, the π(C2-C3) orbital is coupled to four σ*(C-H) acceptor NBOs, including two interactions with particularly favorable donor-acceptor coupling, *F*(i,j), resulting in relatively large *E^(2)^* stabilization energies and substantial depletion of the π(C2-C3) donor NBO. In contrast, in *R*-TCO, the corresponding π(C1-C2) donor is coupled with two σ*(C-C) and two σ*(C-H) acceptor NBOs (Table 4 and Figure 7B). Although the associated donor-acceptor orbital-energy gaps, *E*(j) - *E*(i), are comparable to those in 1-MCP, the donor-acceptor couplings are generally less favorable, consistent with the greater π(C1-C2) occupancy retained in *R*-TCO.

The reverse direction of delocalization also differs between the two ligands. In *R*-TCO, two σ(C-C) and two σ(C-H) donor NBOs are coupled with the alkene π*(C1-C2) acceptor NBO. In 1-MCP, only two σ(C-H) donor orbitals make the dominant contributions to the alkene π*(C2-C3) acceptor NBO. These differences provide an electron-level explanation for the distinct π and π* occupancies observed for the two antagonists and reflect differences in their substitution patterns, ring topology, and geometric constraints.

TFE displayed a different electronic pattern. Although its π donor NBO, denoted as π(C1-C2), remained essentially fully localized, the corresponding π* acceptor NBO (π*(C1-C2)) exhibits a measurable occupancy arising from pronounced lone-pair(F) → π*(C1-C2) donor-acceptor interactions (Table 4 and Figure 7C). Second-order perturbation analysis identified four symmetry-related interactions, each with *E*^(2)^ ≈ 28.48 kcal mol⁻¹.

Taken together, the isolated ligands differ in two separable respects (Table 4). The occupancy of the alkene π donor NBO decreases from ETH (1.99911 e) and TFE (1.99755 e) through *R*-TCO (1.95371 e) to 1-MCP (1.91728 e), reflecting the extent of hyperconjugative depletion of the donor orbital. Conversely, the occupancy of the alkene π* acceptor NBO increases from ETH (0.00000 e) through 1-MCP (0.02171 e) and *R*-TCO (0.06946 e) to TFE (0.25272 e), reflecting the extent to which the acceptor NBO is already populated in the free ligand. The two trends are not parallel: the ligand with the most depleted donor NBO, 1-MCP, has an almost empty acceptor NBO, whereas the ligand with the most populated acceptor NBO, TFE, retains an essentially intact donor NBO. The donor and acceptor orbitals of the investigated ligands therefore enter the Cu(I) coordination sphere in markedly different states.

#### Natural Bond Orbital Analysis of Coupled-Cluster Ag(I)/ETH Complexes

To analyze how Ag(I) acts as an antagonist when replacing Cu(I), NBO analysis was performed for the CCSD-optimized Cu(I)/1-MCP, Cu(I)/ETH and Ag(I)/ETH complexes to compare the ligand π donor NBO occupancy deficits and π* acceptor NBO occupancies (SI Table S12) and corresponding second-order perturbation stabilization energies, *E*^(2)^ (SI Table S13). The Ag(I)/ETH complex exhibited a smaller π donor NBO occupancy deficit (0.04 e) and lower stabilization energies (20.35 kcal mol^-1^) than the Cu(I)/ETH complex (0.06 e, 26.58 kcal mol^-1^), indicating reduced ligand-to-metal σ donation according to these descriptors (Figure 8 A and B). The π donor NBO occupancy deficit of Ag(I)/ETH was comparable to that of the Cu(I)/1-MCP complex (0.04 e), while Cu(I)/1-MCP showed an increased stabilization energy (24.78 kcal mol^-1^). Furthermore, Ag(I)/ETH exhibited a lower π* acceptor NBO occupancy (0.02 e) and stabilization energy (9.77 kcal mol^-1^) than both Cu(I)/1-MCP (0.04 e, 12.40 kcal mol^-1^) and Cu(I)/ETH (0.03 e, 13.27 kcal mol^-1^) (Figure 8 A, B, and C).

**Figure 8.**
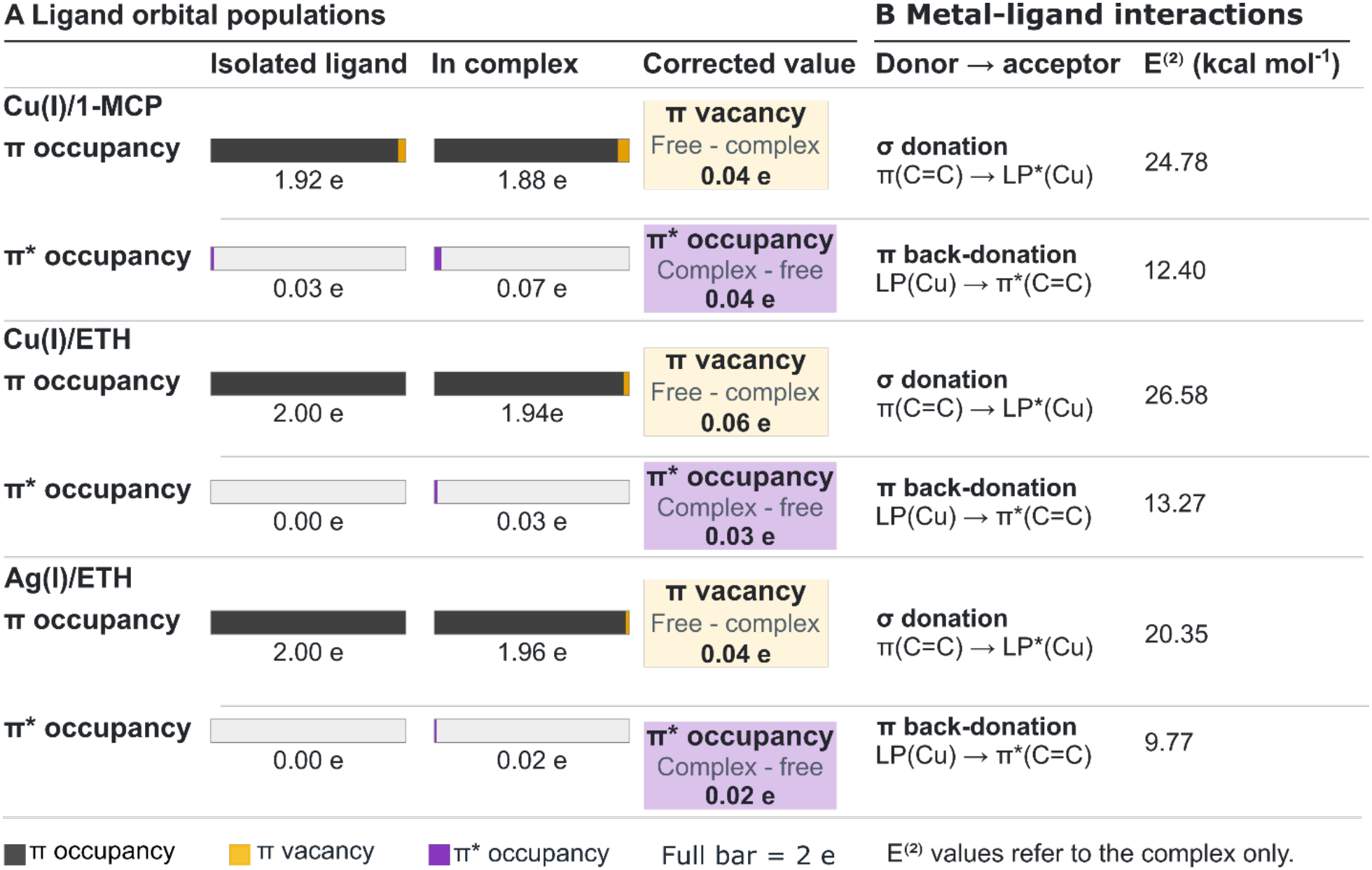
Changes in ligand NBO populations upon metal coordination and associated donor-acceptor interactions. **(A)** Comparison of the π(C=C) donor NBO vacancy and π*(C=C) acceptor NBO occupancy of the isolated ligands and their corresponding metal/ligand complexes. Gray and yellow indicate the occupancy and vacancy of the π(C=C) NBO, respectively, whereas purple indicates the occupancy of the π*(C=C) NBO. The full bar width corresponds to 2.0 e. Shaded boxes indicate the corrected vacancy (Δvac) and occupancy (Δocc), accounting for intrinsic electron delocalization in the isolated ligands. **(B)** Donor-acceptor interactions associated with ligand-to-Cu(I) σ donation and Cu(I)-to-ligand π back-donation and their corresponding second-order stabilization energies, E⁽²⁾, in kcal mol⁻¹.

Thus, within the present NBO analysis, replacement of Cu(I) by Ag(I) results in reduced magnitudes of both the ligand-to-metal σ donation and metal-to-ligand π back-donation descriptors for ETH, whereas their ratio remains essentially unchanged. This finding is consistent with the different electronic structure of Ag(I), whose valence orbitals provide a different balance of σ-acceptor and π-donor interactions from those of Cu(I).^123, 124^

These results provide additional control for the electronic interpretation of the ETR1 Cu(I)-binding site: although Ag(I) can occupy the corresponding metal-binding site, its interaction with ETH exhibits a different electronic signature from that of Cu(I)/ETH. This comparison therefore supports the view that the electronic redistribution observed in the Cu(I)/ETH model is specific to the Cu(I) coordination environment rather than being a generic consequence of alkene coordination to a group-11 metal.

## Discussion

The chain of inference on which the following discussion rests is stated explicitly first. The unbiased MD simulations identify regions of the ETR1 TMD that are sterically and dynamically accessible to ETH and 1-MCP. Because the classical force field contains no term for Cu(I)/alkene coordination, they neither model nor test Cu(I) coordination itself, and the ≤ 5 Å criterion must be regarded as a permissive proximity filter rather than a binding criterion. Consistent with this, the major Cu(I)-proximal density regions are retained at 4 Å and 6 Å (SI Figures S6, S7), and the frame counts indicate accessibility, not affinity. For the Cu(I)-binding site/ligand model complexes, the 10 (9 for TFE) conformers with the largest C=C (or C≡O) bond length were retained for the quantum-chemical analysis; this bond length therefore served as a selection criterion and is not used below as evidence of interaction strength, and the reported trends are reproduced with the 10 energetically lowest conformers (SI Table S11). Steps (1) to (3) in Scheme 1 thus follow from the calculations, whereas step (4) is a mechanistic inference.

**Scheme 1.**
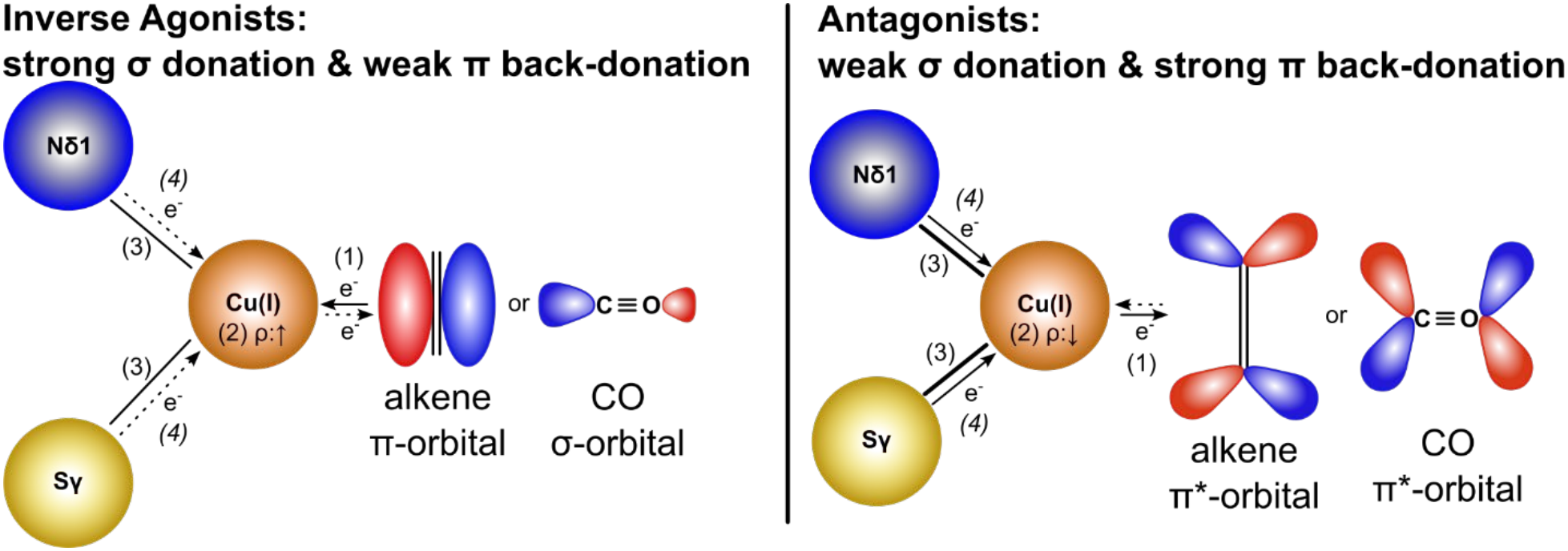
Proposed mechanism for the ligand-dependent modulation of the ETR1 Cu(I)-binding site. Inverse agonists (ETH, TFE, CO) show a balance of ligand-to-Cu(I) σ donation and Cu(I)-to-ligand π back-donation that is shifted toward σ donation (1), which results in increased electron density at Cu(I) (2) and in longer Cu(I)-Sγ and Cu(I)-Nδ1 distances (3), and we propose that this electronic redistribution leads to deactivation of ETR1 (4). The sterically compatible antagonists (1-MCP, *R*-TCO) show the converse behavior (1-3), which we propose preserves the signaling-competent state (4). The shift refers to the relative contribution of the two components; the individual stabilization energies do not order the ligands by class, as the TFE complexes show the largest Cu(I)-to-ligand back-donation of the series (Table 3). Steps (1) to (3) derive from the present calculations, whereas step (4) represents the proposed mechanistic interpretation.

Ethylene receptor ligands comprise antagonists, such as 1-MCP and *R*- and *S*-TCO, and inverse agonists, such as ETH, TFE, and CO. The partial enantioselectivity of TCO antagonism implies an asymmetric protein environment and, together with the non-functional character of PCE, constrains mechanistic models of ligand action, although these assignments rest on evidence of uneven quality, as spectroscopic evidence for coordination to the Cu(I) cofactor exists only for ETH.^19^ Consistent with these constraints, *S*-TCO and PCE appear sterically disfavored at the three-coordinate, approximately trigonal Cu(I)-binding site, as indicated by the steric overlap in the starting geometries (SI Figure 9) and the asymmetric Cu(I)-C distances after optimization (Table 1). This qualitative criterion offers a possible structural basis for the enantioselectivity of TCO antagonism, although *S*-TCO is less active rather than inactive, and for PCE it is consistent with, but does not establish, a failure to interact productively, because its lack of activity *in vivo* may equally reflect its delivery or partitioning.

Which molecular features distinguish inverse agonists from antagonists has remained an open question. Early proposals related ethylene action to the π acceptor capacity of the ligand and to *trans*-effect-like behavior^35^, yet antagonistic cyclopropenes support π back-donation equal to or stronger than that of ethylene^41, 125^. A kinetic explanation is equally conceivable, because the near-irreversible binding of 1-MCP^38, 51^ could by itself maintain the receptor in its signaling-competent state. The two explanations are not mutually exclusive, as a σ/π balance that keeps the Cu(I)-Sγ and Cu(I)-Nδ1 bonds short in the antagonist complexes would also disfavor ligand dissociation.

Our results suggest a two-level picture of ligand discrimination, in which the ligands differ intrinsically in two separable respects. For isolated 1-MCP, the alkene π(C=C) NBO, which is involved in σ donation to Cu(I) is substantially depleted through hyperconjugative delocalization into four σ*(C-H) acceptors, which reduces the electron density available for σ donation (Figure 5, Table 4, and Figure 7A); for isolated *R*-TCO, the analogous delocalization into σ*(C-C) and σ*(C-H) acceptors is weaker, and the alkene σ-donating π(C=C) NBO remains more occupied (Figure 5, Table 4, and Figure 7B). Isolated TFE shows the converse pattern: its σ-donating π(C=C) NBO remains essentially fully localized, while its π-accepting π*(C=C) NBO carries appreciable density arising from fluorine lone-pair delocalization, so that the acceptor orbital is already populated before coordination (Figure 5, Table 4, and Figure 7C)^126^. Consequently, neither the donor nor the acceptor NBO of a ligand enters the Cu(I) coordination sphere in a comparable state across the series. The functional class of a ligand is therefore determined not by the strength of its interaction with Cu(I) alone, but by the manner in which this intrinsic donor-acceptor electronic structure redistributes electron density within the coordination sphere, which responds by shifting the donation load between the ligand, Cu(I), and the protein-derived donors cysteine 65 and histidine 69.

Consistent with this picture, the inverse agonists show, on average, larger π or σ donor NBO vacancies, lower π* acceptor NBO occupancies, and lower natural charges at Cu(I) than 1-MCP and *R*-TCO (Figure 6). They thus supply electron density directly to Cu(I), which becomes less dependent on σ donation from cysteine 65 and histidine 69, in agreement with their longer Cu(I)-Sγ and Cu(I)-Nδ1 distances (Table 1, Figures 3 and 4). The antagonist complexes behave conversely and would stabilize a geometry that preserves the signaling-competent state (Scheme 1). Throughout, the terms “stronger” and “weaker” refer to the NBO descriptors and second-order perturbation stabilization energies, not to bond dissociation or interaction energies.

The ligand class separation is not uniform across all descriptors: I) TFE shows the largest π back-donation stabilization energies in the ligand series (Table 3). Since the second-order perturbative expression assumes a vacant π acceptor NBO, the corresponding stabilization energies do not explicitly account for the pre-existing population of the acceptor NBO (Figure 5, Table 4) and may therefore overstate the π back-donation of TFE. Corrected (Δ) NBO-derived electronic descriptors remove this intrinsic contribution and are thus the more appropriate descriptors across the series. TFE is the ligand for which the individual descriptors diverge the most. Accordingly, II) the separation across classes rests on the occupancy-based descriptors and on the relative contribution of ligand-to-Cu(I) stabilization, rather than on the individual stabilization energies. III) For CO, a full donor NBO vacancy had to be assumed, which makes it a supporting rather than defining case. The hypothesis that the changes upon ligand binding are primarily electronic rather than steric in origin is supported by the observation that CO, the smallest ligand in the series, exhibits Cu(I)-protein coordination distances among the longest observed (Table1, Figure 3 and Figure 4). A further indication comes from the truncated Ag(I)/ETH complex, in which the σ donation and π back-donation components are smaller in absolute terms than in the Cu(I)/ETH complex (Figure 8, SI Table S12). Thus, less electron density is supplied to the metal, making it more dependent on σ donation from the protein-derived donors. This is consistent with Ag(I) permitting ETH binding without inactivating the receptor. We emphasize that this comparison rests on the absolute magnitudes, not on their ratio, which is nearly identical for Ag(I)/ETH and Cu(I)/ETH. The relative contribution used to distinguish the ligand classes is defined within a fixed metal and coordination environment. Furthermore, the truncated Ag(I)/ETH complex was never optimized with the coordinating cysteine and histidine fragments; therefore, they are not directly comparable to the Cu(I)-binding site/ligand models.

The absolute differences in orbital occupancies and natural charges are of the order of 10⁻² e, and the coordination distances differ by approximately 0.02 Å between the ligand classes, comparable to the conformer-to-conformer spread within one ensemble, such as 0.024 Å for Cu(I)-Sγ in TFE (Table 1). The Welch tests in Figures 4 and 6 compare conformer ensembles of one truncated model and should therefore be read as descriptive comparisons rather than inferential statistics. The trends are nevertheless consistent and correlate with the functional classification. We therefore propose to refine the distinction between inverse agonists and antagonists at ethylene receptors: it is not the presence of π back-donation interactions that is decisive, but rather the interplay of σ donation and π back-donation interactions.

These local changes should not be considered in isolation. Histidine 69 is part of an interaction network involving aspartate 25 in helix 1 and lysine 91 in helix 3^21, 127^, through which a perturbation at the Cu(I)-binding site could propagate toward the cytosolic domain of ETR1. As these residues are not contained in the truncated quantum-chemical model, this step remains an inference that could be tested in future work, as could the predicted ligand-class-dependent shifts of the C=C and C≡O stretching frequencies, the coordination distances accessible by EXAFS, and mutations in this network. Together with the steric criterion, the σ/π electronic signatures provide, to our knowledge, the first structural rationale for the enantioselectivity of TCO antagonism and a basis for prioritizing scaffolds in ligand design.

## Conclusion

This work provides a molecular framework for understanding how chemically distinct ligands interact with the Cu(I)-binding site of ETR1, and how these interactions may relate to receptor signaling. Unbiased ligand-diffusion simulations identified regions within the ETR1 TMD that are accessible to ligands and provided starting geometries for the quantum-chemical characterization of the Cu(I) coordination environment. These simulations locate sterically accessible regions rather than demonstrate Cu(I) coordination, which the classical force field does not describe. Across the analyzed ligand classes, inverse agonists and antagonists were found to differ in their structural and electronic fingerprints at the Cu(I)-binding site, particularly in terms of the balance between σ donation and π back-donation. These differences are reflected in ligand-dependent changes to the Cu(I)-Sγ and Cu(I)-Nδ1 interactions, indicating that the Cu(I)-binding site responds sensitively to the electronic character of the bound ligand. Our analysis traces this response to the intrinsic donor-acceptor electronic structure of the ligands, which governs how electron density is redistributed between the ligand and the protein-derived donors cysteine 65 and histidine 69. However, our results also suggest that these local perturbations should be viewed in the context of a broader interaction network involving histidine 69, aspartate 25, and lysine 91. As these residues are not part of the truncated quantum-chemical model, this remains an inference drawn from the TMD models. Based on this, we hypothesize that inverse agonist binding induces a characteristic redistribution of electron density at the Cu(I)-binding site, which perturbs this coupled network and provides a structural route for communication between the Cu(I)-binding site in the TMD and the cytosolic signaling domain. More broadly, the identified σ/π electronic signatures offer a candidate criterion for distinguishing ligand classes at ethylene receptors, to be tested on larger ligand series, and could facilitate the future rational design of compounds to modulate ethylene-controlled processes such as post-harvest spoilage.

## ASSOCIATED CONTENT

### Supporting Information

**SI Figure S1.** Confidence metrics for the ETR1 transmembrane-domain dimer models predicted with AlphaFold2-Multimer (AF TMD model); **SI Figure S2.** C_α_ RMSD of the four simulated ETR1 TMD systems; **SI Figure S3.** Decomposed density profile along the membrane axis; SI **Figure S4.** Ligand accessible regions identified during unbiased ligand-diffusion MD simulations; **SI Figure S5.** Ligand accessible regions within the AF TMD model identified during unbiased ligand-diffusion MD simulations after selecting frames within a maximum Cu(I)/ligand(C=C) distance of ≤ 5 Å; **SI Figure S6.** Ligand accessible regions within the SV TMD model identified during unbiased ligand-diffusion MD simulations after selecting frames within a maximum Cu(I)/ligand(C=C) distance of ≤ 4 Å; **SI Figure S7.** Ligand accessible regions identified during unbiased ligand-diffusion MD simulations after selecting frames with a maximum Cu(I)/ligand(C=C) distance of ≤ 6 Å; **SI Figure S8.** Structural models of the Cu(I)-binding site/ligand complexes; **SI Figure S9.** Steric clashes of the Cu(I)-binding site with ligands; **SI Figure S10.** Uncorrected NBO-derived electronic descriptors of the Cu(I)-binding site/ligand model complexes; **SI Figure S11.** NBO natural charge of Cu(I) in the corresponding complexes.

**SI Table S1.** DBScan clustering (ɛ = 1.5 Å, minPoints = 10) of ligand populations in the SV TMD model.; **SI Table S2.** DBScan clustering (ɛ = 1.5 Å, minPoints = 2) of ligand populations in the AF TMD model; **SI Table S3.** Cu(I)/ligand bond lengths and alkene C=C bond lengths [Å] at the CCSD/def2-TZVPP, ωB97XD/def2-TZVPP, M06-L/def2-TZVPP, and CAM-B3LYP/def2-TZVPP levels of theory; **SI Table S4.** Ag(I)/ligand bond lengths and alkene C=C bond lengths [Å] at the CCSD/def2-TZVPP, ωB97XD/def2-TZVPP, M06/def2-TZVPP, and CAM-B3LYP/def2-TZVPP levels of theory; **SI Table S5.** Cu(I)/ligand bond lengths and alkene C=C bond lengths [Å] at the CCSD/def2-TZVPP, ωB97XD/def2-TZVPP, M06-L/def2-TZVPP, and CAM-B3LYP/def2-TZVPP levels of theory, including IEFPCM water solvation; **SI Table S6.** Ag(I)/ligand bond lengths and alkene C=C bond lengths [Å] at the CCSD/def2-TZVPP, ωB97XD/def2-TZVPP, M06-L/def2-TZVPP, and CAM-B3LYP/def2-TZVPP levels of theory, including IEFPCM water solvation; **SI Table S7.** Cu(I)/ligand bond lengths and alkene C=C bond lengths [Å] at the CCSD/def2-TZVPP, ωB97XD/def2-TZVPP, M06-L/def2-TZVPP, and CAM-B3LYP/def2-TZVPP levels of theory, including IEFPCM *n*-octanol solvation; **SI Table S8.** Ag(I)/ligand bond lengths and alkene C=C bond lengths [Å] at the CCSD/def2-TZVPP, ωB97XD/def2-TZVPP, M06-L/def2-TZVPP, and CAM-B3LYP/def2-TZVPP levels of theory, including IEFPCM n-octanol solvation; **SI Table S9.** Basis-set convergence assessment of optimized Cu(I)-binding site/ETH model geometry at the ωB97X-D/def2-TZVPP and ωB97X-D/def2-QZVPP levels of theory. All distances are reported in Å; **SI Table S10.** Cu(I) coordination distances and angles in the Cu(I)-binding-site/ligand model complexes; **SI Table S11.** Cu(I) coordination distances and angles in the Cu(I)-binding-site/ligand model complexes with lowest conformer energy; **SI Table S12.** Alkene π vacancy and π* occupancy [e] in corresponding metal complexes in implicit water solvent at the CCSD/def2-TZVPP level; **SI Table S13.** E(2) values in corresponding metal complexes in implicit water solvent at the CCSD/def2-TZVPP level; **SI Table S14.** Summary of MD simulation parameters; **SI Table S15.** Summary of CCSD vs. DFT benchmark calculation parameters; **SI Table S16.** Summary of DFT calculations and NBO analysis parameters on the Cu(I)-binding site/ligand model complexes

**SI Movie S1.** ETH diffusion within the TMD involving entering and prolonged residence in one of the lateral regions of high ligand density (GIF); **SI Movie S2.** ETH prolonged residence in one of the lateral regions of high ligand density and subsequently leaving this region (GIF).

## DATA AVAILABILITY

Optimized Cartesian coordinates of all Cu(I)- and Ag(I)-binding site/ligand model complexes and isolated ligands, Gaussian 16 output and NBO analysis files, AMBER topology and input files for the four simulated systems, and the analysis scripts used for ligand-density, DBSCAN and distance analyses can be requested by the authors

## Author Contributions

H.G. and L.S.K conceived the project, L.S.K., M.B., S.S-V., and H.G. designed computational experiments. L.S.K. performed and analyzed computational experiments. H.G. secured funding and provided resources. All authors wrote and structured the manuscript. All authors have approved the final version of the manuscript.

## Notes

The authors declare no competing financial interest.

## ACKNOWLEDGMENT

We are grateful for computational support and infrastructure provided by the “Zentrum für Informations- und Medientechnologie” (ZIM) at the Heinrich Heine University Düsseldorf and the computing time provided by the John von Neumann Institute for Computing (NIC) to HG on the supercomputers JUWELS and JUPITER at Jülich Supercomputing Centre (JSC) (user ID: ETR1). AI assistance (Claude, Anthropic & ChatGPT, OpenAI) was used for language editing and for revising parts of the manuscript text; it was not used to generate or analyze the underlying data. All content was checked by the authors, who are responsible for it.

## ABBREVIATIONS

1-MCP: 1-methylcyclopropene
AF2: AlphaFold2
Ag(I): Silver(I) ion
CC: Coupled-cluster
CD: Catalytic domain
CO: Carbon monoxide
Cu(I): Copper(I) ion
DFT: Density functional theory
EIL: Ethylene insensitive like
EIN: Ethylene insensitive
ERS: Ethylene response sensor
ETH: Ethylene
ETR1: Ethylene response 1
GAF: cGMP-specific phosphodiesterases, adenylyl cyclases, and FhlA
HF: Hartree-Fock
HK: Histidine kinase domain
MD: Molecular dynamics
RD: Receiver domain
*R*-TCO: *R*-*trans*-cyclooctene
*S*-TCO: *S*-*trans*-cyclooctene
TCO: *trans*-cyclooctene
TFE: Tetraflouroethylene
TMD: Transmembrane sensor domain

