## Supporting Information for "Electronic Signatures of Antagonist and Inverse Agonist Binding at the Cu(I) Site of the Plant Ethylene Receptor ETR1"

### Supplemental Methods

#### Generation of the AlphaFold-Multimer ETR1 Transmembrane Domain Model

The AlphaFold2 structure prediction of ETR1 (UniProt P49033) yields the receptor as a monomer; i.e., it does not consider its dimeric organization. To generate a dimeric model of the ETR1 transmembrane sensor domain (TMD; amino acids 1-118), two copies of the ETR1 TMD sequence were submitted to ColabFold v1.5.2[1] for modelling using AlphaFold2-Multimer version 3.[2] The model ranked second out of five generated was selected for subsequent MD simulations of unbiased ligand-diffusion of the inverse agonist ethylene (ETH) or the antagonist 1-methylcyclopropene (1-MCP) because this structure exhibited the most favorable arrangement of the Cu(I)-coordinating residues cysteine 65 and histidine 69, allowing one Cu(I) ion to be introduced per monomer without substantial rearrangement of the respective side chains. In particular, the relative positions of the cysteine 65 sulfur atom (Sγ) and histidine 69 ε nitrogen atom (Nε2) allowed Cu(I) to be placed in proximity to both coordinating residues, consistent with the experimentally proposed Cu(I)-coordination site.[3] Hereinafter, this model will be referred to as the ‘AF TMD model’.

#### System Preparation and Unbiased Ligand-Diffusion Molecular Dynamics Simulations

In each of the two ETR1 transmembrane sensor domain (TMD) models, the previously published dimeric model by Schott-Verdugo et al.[4], hereafter referred to as the ‘SV TMD model’, and the AF TMD model described above, one Cu(I) ion was placed per monomer at the proposed metal-binding site formed by cysteine 65 and histidine 69. As the two structural models differ in their helical arrangement and dimer interface, the protonation states of the Cu(I)-coordinating residues were adapted to the local coordination geometry of each model. In the SV TMD model, cysteine 65 was modelled as a deprotonated cysteine (CYM) and histidine as an ε-protonated histidine

(HIE), with the Nδ1 atom of histidine then available for Cu(I) coordination. This arrangement is consistent with the Cu(I) coordination environment proposed by Cutsail *et al.*[3] In the AF TMD model, the altered arrangement of the transmembrane helices results in a greater separation and a different orientation of the cysteine 65 and histidine 69 side chains relative to each other. Consequently, cysteine 65 was also modelled as CYM, while histidine 69 was modelled as δ-protonated histidine (HID), leaving Nε2 available to interact with Cu(I). The remaining titratable residues were assigned to protonation states corresponding to pH 7.4 using Maestro and PROBKA.[5, 6] Water molecules were placed in the accessible space remaining around the Cu(I) ions.[7]

Each dimeric ETR1 TMD model was embedded in a lipid bilayer composed of three parts 1,2-dioleoyl-*sn*-3-glycero-phosphocholine (DOPC) and one part 1,2-dioleoyl-*sn*-glycero-3-phosphoethanolamine (DOPE) using PACKMOL-Memgen.[8] This lipid composition was chosen to provide a simplified representation of the endoplasmic reticulum membrane environment of ETR1.[9] The membrane was solvated with explicit water on both sides of the bilayer. Additional $K^+$ and $Cl^-$ ions were added to neutralize the system and mimic physiological salt concentrations.[10]

The resulting simulation boxes had initial dimensions of approximately $85 \times 85 \times 105$ Å$^3$ for the SV TMD model and $80 \times 80 \times 115$ Å$^3$ for the AF TMD model. These differences reflect the distinct dimensions of the two TMD models. The AF TMD model extends from the membrane plane due to its extended N-terminal linker regions but has a smaller lateral extension within the membrane plane. During system construction with PACKMOL-Memgen, the default minimum protein-to-box-boundary distance of 15 Å was retained. Consequently, the greater extension along the membrane-normal axis required a larger z dimension, whereas the smaller lateral dimensions of the protein permitted a smaller box in the x and y directions. The protein and membrane were described using the AMBER ff14SB[11] and Lipid21[12] force fields, respectively. Water molecules were represented using the TIP3P water model[13]. All ions in the solvation box were treated with a 12-6-4 non-bonded model.[14]

ETH and 1-MCP were parametrized with the general Amber force field 2 (GAFF2)[15], and RESP charges[16] were obtained from electrostatic potentials computed at the HF/6-31G* level of theory[17-19] with Gaussian 16[20] and fitted with antechamber. For each set of simulations, either ETH or 1-MCP was added to the aqueous phase at a concentration of 100 mM, resulting in ~20 ligands. Initial ligand positions were generated during system construction using PACKMOL-Memgen, without imposing predefined receptor-ligand contacts. This avoided bias towards a particular ligand-binding site.

The potential energy of the system was minimized during three mixed steepest descent/conjugate gradient minimizations with a maximum of 10,000 steps each. In the first step, the initial positions of the protein and membrane atoms were restrained by harmonic potentials with a force constant of 25 kcal $mol^{-1}$ $Å^{-2}$, followed by a minimization with restraints on the protein atoms only, using a force constant of 5 kcal $mol^{-1}$ $Å^{-2}$ and, finally, a minimization without restraints.

In the following steps of MD simulations, the temperature was maintained using a Langevin thermostat with a coupling constant of 1 $ps^{-1}$.[21] The pressure was maintained using a semi-isotropic Berendsen barostat coupling to the membrane (x-y) plane with a pressure coupling relaxation time of 1 ps.[22]

The thermalization started from the energy-minimized system, which was heated by gradually increasing the temperature from 10 to 100 K for 5 ps under NVT conditions, while the initial positions of the protein were restrained (force constant 5 kcal $mol^{-1}$ $Å^{-2}$). To also adapt the density, heating from 100 to 300 K continued for 100 ps under NPT conditions at 1 bar and was continued for another 15 ps under NPT conditions, while the positions of the protein remained restrained. The thermalization and pressure adaptation were continued without restraints for 4880 ps.

Production runs were started using the same setup as the last step of equilibration. 10 independent production simulations of 1.0 µs each were generated for each combination of receptor model and ligand, corresponding to a cumulative production time of 10 µs per ligand and receptor model, and a total production sampling of 40 µs across the four receptor-model/ligand combinations. The independent replicas were initiated using different random number seeds. No part of the production trajectories was discarded as a burn-in period. The minimization, equilibration, and production protocol followed the previously published simulation procedure of Schott-Verdugo *et al.*[4].

MD simulations were performed using the GPU-accelerated implementation of pmemd.cuda in the AMBER 22 molecular simulation suite[23]. Long-range electrostatic interactions were evaluated using the particle mesh Ewald (PME) method. A real-space cutoff of 10 Å was applied to short-range nonbonded interactions. Covalent bonds to hydrogens were constrained using the SHAKE algorithm.[24] The simulation time step was set to 2 fs. Coordinates were written to the trajectories every 10 ps, and energies were recorded every 10 ps. Trajectory processing and subsequent analyses were performed using CPPTRAJ from AmberTools.[25] For ligand-localization analysis, trajectories from the 10 replicas of each receptor-model/ligand combination were combined. Spatial density maps of ETH and 1-MCP positions relative to the receptor were calculated using the density command in CPPTRAJ[26] to identify regions of preferential ligand accumulation. In addition, ligand configurations were subjected to density-based spatial clustering using the DBSCAN[27] implementation in CPPTRAJ[26] with $\varepsilon = 1.5$ Å and minPts = 10 for the SV TMD model, and minPts = 2 for the AF TMD model. The resulting clusters were used to identify representative ligand poses and provided the starting structures for the subsequent quantum-chemical characterization of the Cu(I)-binding site/ligand complexes.

#### Benchmarking of DFT Methods for Cu(I) and Ag(I) Ligand Complexes

To evaluate the effectiveness of density functional theory (DFT) in modelling the interactions between Cu(I) and Ag(I) ions and the examined ligands, three DFT methods were benchmarked against coupled-cluster (CCSD)[28] reference calculations. These methods were ωB97X-D[29], M06-L[30] and CAM-B3LYP[31], which have been reported to perform well in transition-metal-containing systems.[32-34] No additional dispersion correction was applied to ωB97X-D, which includes an empirical dispersion term, or to M06-L, which was originally parametrized for applications including transition-metal chemistry and non-covalent interactions. For CAM-B3LYP, Grimme’s D3 dispersion correction with Becke-Johnson damping (GD3BJ) was applied.[35] All quantum-chemical calculations were performed using Gaussian 16[20].

As applying coupled-cluster methods to complete ETR1 Cu(I)-binding site models is computationally prohibitive, reduced metal-ligand complexes were used for the benchmark. These consisted of Cu(I) coordinated to ethylene (Cu(I)/ETH), Cu(I) coordinated to 1-methylcyclopropene (Cu(I)/1-MCP), and Ag(I) coordinated to ethylene (Ag(I)/ETH). To reduce the computational cost and enable direct comparison of the metal-ligand interaction between the different electronic-structure methods, the coordinating ETR1 residues cysteine 65 and histidine 69 were omitted from these benchmark systems. All benchmark complexes had an overall charge of +1 and were treated as closed-shell singlet systems.

Independent geometry optimizations were performed for each complex at the CCSD/def2-TZVPP, ωB97X-D/def2-TZVPP, M06-L/def2-TZVPP, and CAM-B3LYP/def2-TZVPP levels of theory. For the Ag(I) ion, the relevant def2 effective core potential was used alongside the def2-TZVPP basis set. Geometry optimizations were carried out without geometrical constraints.

Calculations were performed in three different dielectric environments. First, all complexes were optimized in the gas phase. Additionally, solvent effects were considered implicitly using the Integral Equation Formalism Model (IEFPCM) with water or *n*-octanol representing polar or apolar environments, respectively.[36] These environments were selected to account for the heterogeneous surroundings that the Cu(I) ions may encounter within the ETR1 transmembrane domain, ranging from regions accessible to water to the predominantly apolar membrane environment.

The resulting optimized geometries for each electronic-structure method and environment were compared with the corresponding CCSD reference structures. Attention was paid to structural parameters directly associated with metal-ligand binding, including metal-carbon (M-C) distances and the length of the coordinated C=C bond. The geometrical descriptors obtained using the three DFT methods were then compared with the corresponding CCSD results to identify the DFT approach that most consistently reproduced the coupled-cluster reference data across the investigated metal-ligand complexes and dielectric environments.

Natural bond orbital (NBO) analyses[37-39] were performed on structures optimized at the CCSD/def2-TZVPP level, including IEFPCM water solvation, to characterize donor-acceptor interactions associated with metal-ligand bonding, particularly ligand-to-metal $\sigma$ donation and metal-to-ligand $\pi$ back-donation.

#### Construction and Conformational Sampling of the Cu(I)-Binding Site/Ligand Complexes

The initial quantum-chemical model was derived from the SV TMD model[4]. During the production, this model showed more Cu(I)-proximal ligand-binding events (SI Table S1). Additionally, it showed better agreement with the experimentally determined interhelical distances than the AF TMD model.[40] From the Cu(I)-adjacent high-density regions identified in the ETH diffusion simulations, a representative frame was selected in which ETH approached the Cu(I) cofactor with approximately symmetric Cu(I)/C distances, while the geometry of the Cu(I)-binding site remained in reasonable agreement with the coordination distances reported by Cutsail *et al.*[3]. This frame was then used as the structural basis for all subsequent quantum-chemical ligand models.

A truncated model of the Cu(I)-binding site was constructed from the selected MD frame. This model included the Cu(I) ion, one ETH, and the Cu(I)-coordinating residues cysteine 65 and histidine 69, with the coordinating Sγ and Nδ1 atoms. The amino acids connecting cysteine 65 and histidine 69 were represented as glycine residues (SI Figure S8A). This reduced representation preserves the relative orientation of the Cu(I)-coordinating residues and approximates the geometric constraints imposed by the protein backbone, while substantially reducing the number of atoms involved and, consequently, the computational cost. A conceptually related strategy is employed in the MCPB.py workflow[41] of the AMBER software package[23] for constructing metal-binding site models.

Starting from this MD-derived Cu(I)-binding site/ETH model, a minimization in Avogadro[42, 43] using the Universal Force Field (UFF)[44], with Cu(I)/ligand distances restrained to obtain the expected coordination geometry[3] and prevent unphysical dissociation in the absence of a dedicated Cu(I) parameterization, was performed to remove residual strain, obtain reasonable Cu(I)/ETH distances, and preserve the MD-derived protein backbone. The resulting structure was then optimized using the B3LYP/6-31G* method[18, 19, 45-47] in Gaussian 16[20]. This intermediate DFT optimization produced the standard Cu(I)-binding site/ETH reference structure, and the starting models of all the remaining ligands were generated from this. Similar multistage protocols combining force-field-based pre-optimization with subsequent DFT refinement have previously been applied to metal-containing molecular systems.[48-51]

The initial structures of 1-methylcyclopropene (1-MCP), *S*-*trans*-cyclooctene (*S*-TCO), *R*-*trans*-cyclooctene (*R*-TCO), tetrafluoroethylene (TFE), perchloroethylene (PCE), and carbon monoxide (CO) were generated from the optimized Cu(I)-binding site/ETH reference structure. For each alkene, the C=C bond was superimposed on that of ETH while retaining the Cu(I)-binding site and backbone geometry. The rotational orientation about this axis was further defined by aligning selected substituents attached to the alkene carbons with the corresponding hydrogen atoms of ETH. For *S*-TCO and *R*-TCO, the hydrogen atoms attached to the two alkene carbons (C1 and C2) were used for this alignment. For 1-MCP, the selected atoms were the hydrogen attached to alkene carbon C3 and the methyl carbon attached to alkene carbon C2. For TFE and PCE, the halogen substituents attached to alkene carbons (C1 and C2) were aligned analogously with the corresponding hydrogen atoms of ETH.

For CO, the C≡O bond axis was aligned with the C=C axis of ETH, resulting in an initial orientation in which both atoms (C and O) were positioned at comparable distances from Cu(I). This arrangement does not correspond to the expected terminal coordination mode of CO to Cu(I). It was nevertheless used as the initial geometry to ensure a consistent placement of all ligands relative to the Cu(I)-binding site.

For 1-MCP and CO, this alignment procedure resulted in two distinct initial ligand orientations relative to the Cu(I)-binding site. Both orientations were retained as independent starting structures for subsequent conformational sampling (SI Figure S8B, C, D and E). For the remaining ligands, one initial orientation was used.

To gain a more complete understanding of the structural and electronic changes at the Cu(I)-binding site, ligand-free models were considered alongside the ligand-bound states containing inverse agonists and antagonists. Here, ligand-free denotes the absence of alkene and CO ligands but does not exclude water coordination to Cu(I). The identity of the second light-atom scatterer near Cu(I) remains unclear, with either the cysteine backbone carbonyl oxygen or a water oxygen being possible.[3] To account for these alternative coordination environments, two ligand-free models were considered: (i) a model generated by removing ETH from the optimized Cu(I)-binding site/ETH structure (Cu(I)-binding site/w/o), and (ii) a model in which ETH was replaced by a water molecule, with the oxygen atom oriented towards the Cu(I) atom and the hydrogen atoms directed away (Cu(I)-binding site/$H_2O$) (SI Figure S8F).

The generated starting structures were analyzed in PyMOL[52] for van der Waals overlaps and steric clashes between the ligands and the Cu(I)-coordinating residues or the surrounding protein backbone. This analysis was performed to investigate whether steric effects within the Cu(I)-binding site could contribute to experimentally observed differences in ligand activity, in particular the lower activity of *S*-TCO compared with *R*-TCO and the lack of activity of PCE. To ensure consistency across all ligand systems, the structures obtained directly from the Cu(I)-binding site/ETH reference structure were retained unchanged; thus, no structural adjustments were made to alleviate the identified overlaps or steric clashes. This uniform treatment enabled us to assess whether and how subsequent conformational sampling and quantum-chemical geometry optimization could compensate for initially unfavorable ligand binding site interactions and yield geometrically feasible binding modes.

The resulting Cu(I)-binding site/ligand complexes were first geometry-optimized at the GFN2-xTB level using[53] GBSA implicit solvation in water for a neutral, closed-shell system using xTB[54] and were subsequently subjected to conformational sampling using the Conformer-Rotamer Ensemble Sampling Tool (CREST) (Version 3.0.2)[55-57] and the GFN2-xTB/GBSA(water) level for energetic ranking. To preserve the protein-derived backbone geometry while allowing local structural relaxation, only the backbone atoms at the termini of the reduced Cu(I)-binding site model (atoms: 2, 5, 7, 53, 55, 57) were restrained to the reference structure. Harmonic positional restraints with a force constant of 0.5 $E_h$ $Bohr^{-2}$ were applied to these atoms. All remaining atoms, including the ligand, the Cu(I)-coordinating side chains, and the internal backbone atoms, were left unrestrained. This setup permitted the local rearrangement of the Cu(I)-ligand interaction and coordinating residues, while limiting the large-scale deformation of the truncated backbone that would not be anticipated within the intact receptor.

CREST sampling yielded more than 10 conformers for each of the investigated ligand complexes, except for TFE, for which 9 conformers were obtained. Conformers originating from both initial binding orientations were considered for 1-MCP and CO. The resulting conformers were visually inspected, and structures in which the Cu(I)/ligand distances exceeded 4 Å or the terminal backbone segments rotated toward the cysteine 65 or histidine 69 side chains, resulting in orientations incompatible with backbone continuity in the intact receptor, were excluded. All retained conformers were optimized without the CREST positional restraints on the ωB97X-D[29]/def2-TZVPP.[58, 59] level using Gaussian 16[20].

Given the shorter Cu(I)-ligand distances previously reported for antagonists than for ETH[60], the CREST-generated conformer of the 1-MCP complex with the shortest Cu(I)-ligand distance was used as a second template for *R*-TCO. The C=C bond of *R*-TCO was superimposed on that of 1-MCP, and the corresponding substituents were aligned as described above. The 1-MCP-aligned *R*-TCO structure was subjected to the same xTB optimization, CREST conformer search, and DFT calculations described above. The resulting conformer set was used in subsequent analyses because it showed a shorter median Cu(I)-ligand distance and a longer median C=C bond than the ETH-aligned set. For *S*-TCO, only the ETH-aligned starting structure was used because it already exhibited severe steric clashes (see below), which were expected to worsen at shorter Cu(I)-ligand distances.

#### DFT Geometry Optimization of the Cu(I)-Binding Site/Ligand Complexes

All density functional theory (DFT) studies were carried out using the Gaussian 16 package.[20] To mitigate two of the most critical and thus prominent errors in actual DFT approximations, namely the self-interaction error (SIE) associated with the approximate exchange-correlation functional and the basis-set incompleteness error (BSIE) arising from the use of a finite basis set, the range-separated hybrid GGA functional ωB97X-D[29] was employed together with the Karlsruhe triple-ζ basis set with two sets of polarization functions, def2-TZVPP.[58, 59] The range-separated formulation of ωB97X-D reduces SIE by including long-range Hartree-Fock exchange[29]. However, it does not eliminate SIE. It also accounts for long-range London dispersion interactions by using an empirical atom-pairwise dispersion correction[61]. ωB97X-D has been shown to provide reliable accuracy for thermochemistry, kinetics, non-covalent interactions, and a broad range of transition-metal systems.[29, 32]

To reduce basis set incompleteness errors (BSIE)[62] the def2-TZVPP basis set was employed.[58, 59] The triple-ζ basis set provides a reasonable compromise between computational cost and accuracy for describing metal-ligand interactions in the investigated systems, while the additional polarization functions increase the angular flexibility of the atomic basis functions, allowing anisotropic distortion of the electron density that is essential for accurately describing chemical bonding, metal coordination, and polarization effects.[32, 58] Cu(I) was treated using the all-electron def2-TZVPP basis set. Additionally, to assess convergence of the relevant geometrical parameters with respect to the basis-set size, one representative Cu(I)-binding site/ETH complex was geometry-optimized at the ωB97X-D/def2-QZVPP level of theory under otherwise identical conditions[63]. The resulting Cu(I)/ETH and Cu(I) coordinating residue distances showed only minor deviations from those obtained at the def2-TZVPP level (SI Table S9), which supports the use of def2-TZVPP for the full set of Cu(I)-binding site/ligand complexes.[63]

Solvent effects were modeled using the IEFPCM with water as the solvent[36]. In the benchmark calculations described above, using water or *n*-octanol as an implicit solvent only had a minor influence on the relevant metal-ligand geometry descriptors. As the current quantum-chemical models were primarily designed to characterize the first coordination sphere of Cu(I) and the associated Cu(I)/ligand interactions, an explicit representation of the full heterogeneous membrane environment was not deemed necessary at this modelling level. Furthermore, MD simulations revealed that water molecules access and occupy the area around the Cu(I) cofactor, validating the use of an aqueous dielectric environment for the reduced binding-site models. We therefore employed IEFPCM water consistently for all Cu(I)-binding site/ligand complexes.[64] This approach should be considered an approximation of the local environment around the metal center, rather than a comprehensive representation of the dielectric and structural heterogeneity of the ETR1 transmembrane domain. The latter would necessitate a substantially larger-scale model.

Geometry optimizations were performed without geometrical restraints, enabling the ligand, the Cu(I) ion, the coordinating side chains, and the truncated protein backbone to relax from the CREST-derived structures. 10 conformers were selected from the resulting DFT-optimized conformational ensembles for each ligand, based on the elongation of the ligand bond directly involved in interaction with Cu(I). For the alkene ligands, the C=C bond was considered, while the C≡O bond was considered for CO. The conformers exhibiting the greatest elongation of the

C=C or C≡O bond were retained for subsequent electronic-structure analyses. For TFE, CREST sampling yielded only 9 conformers; therefore, all 9 optimized structures were retained. Increased elongation of the coordinated ligand bond was interpreted as an indicator of a stronger interaction with Cu(I), which is consistent with the Dewar-Chatt-Duncanson model. In this model, ligand-to-Cu(I) $\sigma$ donation and Cu(I)-to-ligand $\pi$ back-donation weaken the ligand bond, which consequently elongates the C=C bond.[65, 66]

#### NBO analysis

NBO analysis[37, 38] was subsequently performed on the optimized structures to quantify the electronic interactions associated with Cu(I)-ligand coordination. For the coordinated alkenes, the vacancies of the $\sigma$ donation NBOs and the occupancies of the $\pi$ back-donation NBOs were examined as descriptors of $\sigma$ donation and $\pi$ back-donation, respectively. Donor NBO vacancies were defined as the occupancy of the corresponding donor NBO in the free ligand subtracted by its occupancy in the Cu(I)/ligand complex ($\Delta\text{vac} = \text{vac(free ligand)} - \text{vac(complex)}$). Acceptor-NBO occupancy gains were calculated as the complex occupancy subtracted by the corresponding free ligand occupancy ($\Delta\text{occ} = \text{occ(complex)} - \text{occ(free ligand)}$).

For CO, the occupancy gains of the two C-O $\pi^*$-antibonding NBOs, BD*(2) and BD*(3), were summed additionally. The NBO analysis of the Cu(I)/CO complexes assigned a Cu-O bonding NBO, whereas a separate carbon lone-pair NBO was not identified, preventing direct evaluation of its occupancy depletion. For construction of the CO $\sigma$ donation descriptor, the bound-state carbon lone-pair occupancy was assigned a value of zero, yielding a formal vacancy of approximately 2 e relative to free CO. This assignment represents an explicit limiting assumption that both electrons of the donor pair participate in bonding with Cu(I). All occupancy differences are reported in electrons (e).

To complement the NBO vacancy/occupancy analysis, second-order perturbation analysis of the Fock matrix in the NBO basis was performed to compare the estimated donor-acceptor stabilization energies, $E^{(2)}$, associated with $\sigma$ donation and $\pi$ back-donation.

### Supplemental Results

#### Assessment of AlphaFold-Multimer Model Confidence

The five highest-ranked AF TMD models exhibited similar per-residue predicted Local Distance Difference Test (pLDDT) profiles across both monomers (SI Figure 1A). The transmembrane helices showed high confidence, with pLDDT scores predominantly exceeding 80 and reaching values above 90 in the highest-ranked models. Lower confidence was observed for the terminal regions and interhelical loops (SI Figure 1A, B). Consistently, the predicted aligned error (PAE) matrices revealed low intra- and intermonomer errors within the transmembrane helical core, particularly for the three highest-ranked models (SI Figure 1C). These results suggest that the local helical structures and their arrangement within the homodimer are highly confident, while the conformations of the terminal regions and interhelical loops are less certain.

#### Benchmarking Density Functional Theory against Coupled Cluster Calculations

To evaluate the reliability of the density functional theory (DFT) method employed in this work, a series of benchmark calculations were carried out against coupled-cluster (CC) data.

##### Cu(I)/ and Ag(I)/Ligand Distances

For both Cu(I) and Ag(I) complexes, all three DFT functionals systematically underestimated the metal-C bond distances relative to CCSD (SI Tables S3 and S4). The functionals ωB97XD and CAM-B3LYP yielded similar results (MAD = 0.05 Å), while M06-L deviated most strongly (MAD = 0.1). These findings are consistent with previous benchmark calculations on copper-containing systems in which DFT was found to underestimate metal-ligand bond lengths relative to CCSD(T).[67]

##### Alkene C=C Bond Distances

For Cu(I) alkene complexes (SI Table S3), M06-L slightly overestimated the C=C bond length, whereas CAM-B3LYP and ωB97XD yielded nearly identical results in close agreement with CCSD. For Ag(I) alkene complexes (SI Table S4), ωB97XD and M06-L reproduced the CCSD bond distances, while CAM-B3LYP slightly underestimated the C=C bond length.

#### Effect of Solvation

The inclusion of implicit solvation led to subtle but systematic effects (SI Tables S5 - S8). For Cu(I) complexes, IEFPCM with water or *n*-octanol slightly decreased Cu(I)-C bond distances relative to the gas phase, with the asymmetric bond in Cu(I)/1-MCP complexes particularly affected. In general, the DFT functionals continued to underestimate Cu(I)-C bond distances relative to CCSD (SI Tables S5, S7). For Ag(I) complexes, CCSD predicted longer Ag(I)-C distances upon solvation, whereas DFT functionals failed to reproduce this increase: ωB97X-D and CAM-B3LYP predicted no change; M06-L predicted a decrease (SI Tables S6 and S8). Across both Cu(I) and Ag(I) complexes, C=C bond distances were reproduced under solvation conditions (SI Tables S5, S6, S7, S8).

#### Limitations for Ag(I) Complexes

While all functionals tested reproduce C=C bond lengths accurately, their description of Ag(I)-C bond lengths is less reliable. All DFT methods systematically underestimate Ag(I)-C distances compared to CCSD, and the solvent response of the Ag(I)-C distance is inconsistent (M06-L: decrease, ωB97X-D: no change, CAM-B3LYP: no change; cf. CCSD: increase). These discrepancies cast doubt on the ability of DFT to capture the subtle structural and electrostatic changes that occur upon solvation of Ag(I)/alkene complexes. Therefore, DFT calculations were only performed on the Cu(I)-binding site.

#### Conclusions

These benchmarks demonstrate that all tested DFT functionals systematically underestimate Cu(I)-C and Ag(I)-C distances relative to CCSD but reproduce C=C bond distances accurately. Among the tested functionals, ωB97X-D and CAM-B3LYP showed the smallest mean absolute deviations (MADs) in Cu(I)/ligand distances relative to the CCSD reference geometries (0.03 Å), compared with 0.08 Å for M06-L (SI Tables S3, S5, S7). ωB97XD/def2-TZVPP provides the best compromise between accuracy (low MAD) and more general benchmarks[68], and was therefore selected for modeling the Cu(I)-binding site in ETR1.

#### DFT Geometry Optimization of the Cu(I)-Binding Site/Ligand Complexes

To assess basis-set convergence of the optimized geometries, a representative Cu(I)/ETH complex was reoptimized at the ωB97X-D/def2-QZVPP level using the same solvation model, integration grid, and convergence criteria as in the ωB97X-D/def2-TZVPP level calculations. Key Cu(I)/ETH distances and ETH internal bond lengths were compared to the corresponding ωB97X-D/def2-TZVPP geometries. Differences between TZVPP and QZVPP were not higher than 0.002 Å for all relevant bond distances (SI Table S9), indicating that the TZVPP basis set provides converged geometries for the structural parameters discussed in this work.

#### Electronic Differences between Inverse Agonist and Antagonist Complexes

For a given metal and oxidation state, an increase in the coordination number is generally associated with a longer average distance between the metal and donor atoms of a given type, as has been observed in Cu(I) complexes containing both nitrogen and sulfur donors.[69] This trend can be qualitatively explained within the bond-valence model: distributing a fixed metal valence over more coordination bonds decreases the average bond valence, resulting in longer bonds. In the present models, the shorter Cu(I)-Sγ and Cu(I)-Nδ1 distances in the ligand-free structure may favor stronger residue-to-Cu(I) interactions, whereas elongation upon ligand binding may attenuate this contribution. Therefore, ligand binding affects the Cu(I) natural charge through both ligand-metal electronic interactions and geometry-dependent changes in Cu(I)-residue interactions. These contributions can counteract one another, complicating the understanding of the ligand’s influence on Cu(I) natural charges alone.

Even comparisons between different ligand-bound complexes can be influenced by variations in Cu(I)-residue distances and coordination geometry (SI Table 10). Nevertheless, comparisons among complexes with similar coordination numbers and geometries provide a more consistent basis on which to assess ligand-dependent electronic effects than comparisons between ligand-free and ligand-bound structures. Accordingly, the analysis in the main text focused on comparisons among ligand-bound complexes.

Based on the trends identified in the main text and the known behavior of receptor signaling, we expected the ligand-free models to exhibit natural charges comparable to those of the antagonist-bound complexes. However, this correspondence was not observed. One possible explanation for this is that the larger structural differences between the ligand-free and ligand-bound models introduce additional changes in Cu(I)-residue interactions. This obscures the anticipated relationship and limits the possibility of making a direct quantitative comparison of their Cu(I) natural charges.

To evaluate the electronic response to ligand coordination without structural relaxation, a ligand-free reference was generated for each ETH-bound structure by deleting the ETH molecule while keeping the other atomic coordinates the same ($Cu(I)/ETH_{re}$). Single-point electronic structure calculations were then performed at the same level of theory, followed by NBO analysis, following the approach used by Asundi *et al.*.[70] Comparison with the ligand-removed reference provides an approximate assessment of the ligand-induced contribution to the Cu(I) natural charge. The obtained $Cu(I)/ETH_{re}$ references feature the highest Cu(I) natural charges, followed by antagonist-

and then inverse agonist-bound states. This is consistent with the findings that antagonists form weaker $\sigma$ donation and stronger $\pi$ back-bonding, thus introducing fewer changes in Cu(I) compared to inverse agonists (SI Figure S11).

### Supplemental Figures

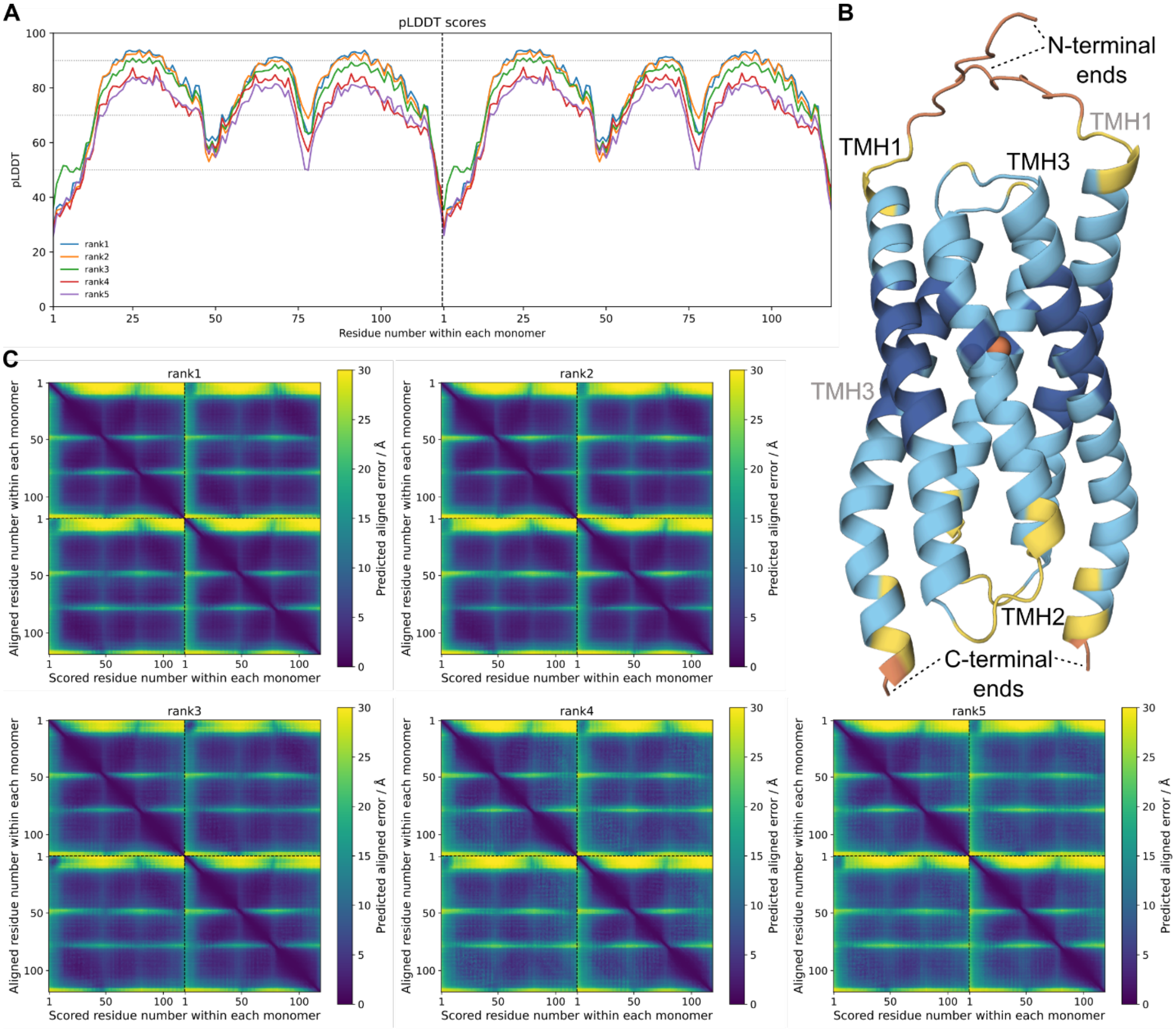


**SI Figure S1.** Confidence metrics for the ETR1 transmembrane sensor domain dimer models predicted with AlphaFold2-Multimer (AF TMD model). **(A)** Per-residue predicted local distance difference test (pLDDT) scores for the five ranked models. Residue numbering according to UniProt numbering is shown separately for each monomer, with the second monomer starting again at residue 1. Higher pLDDT values indicate higher local model confidence. **(B)** Structure representation of the selected rank-2 model colored according to pLDDT confidence values: dark blue, very high confidence (pLDDT $> 90$); light blue, confident ($70 <$ pLDDT $\leq 90$); yellow, low confidence ($50 <$ pLDDT $\leq 70$); and orange, very low confidence (pLDDT $\leq 50$). **(C)** Predicted aligned error (PAE) matrices for the five ranked models. Lower PAE values indicate higher confidence in the relative positioning of the corresponding residue pairs, whereas higher PAE values indicate lower confidence in their relative arrangement. Black dashed lines separate the two monomers.

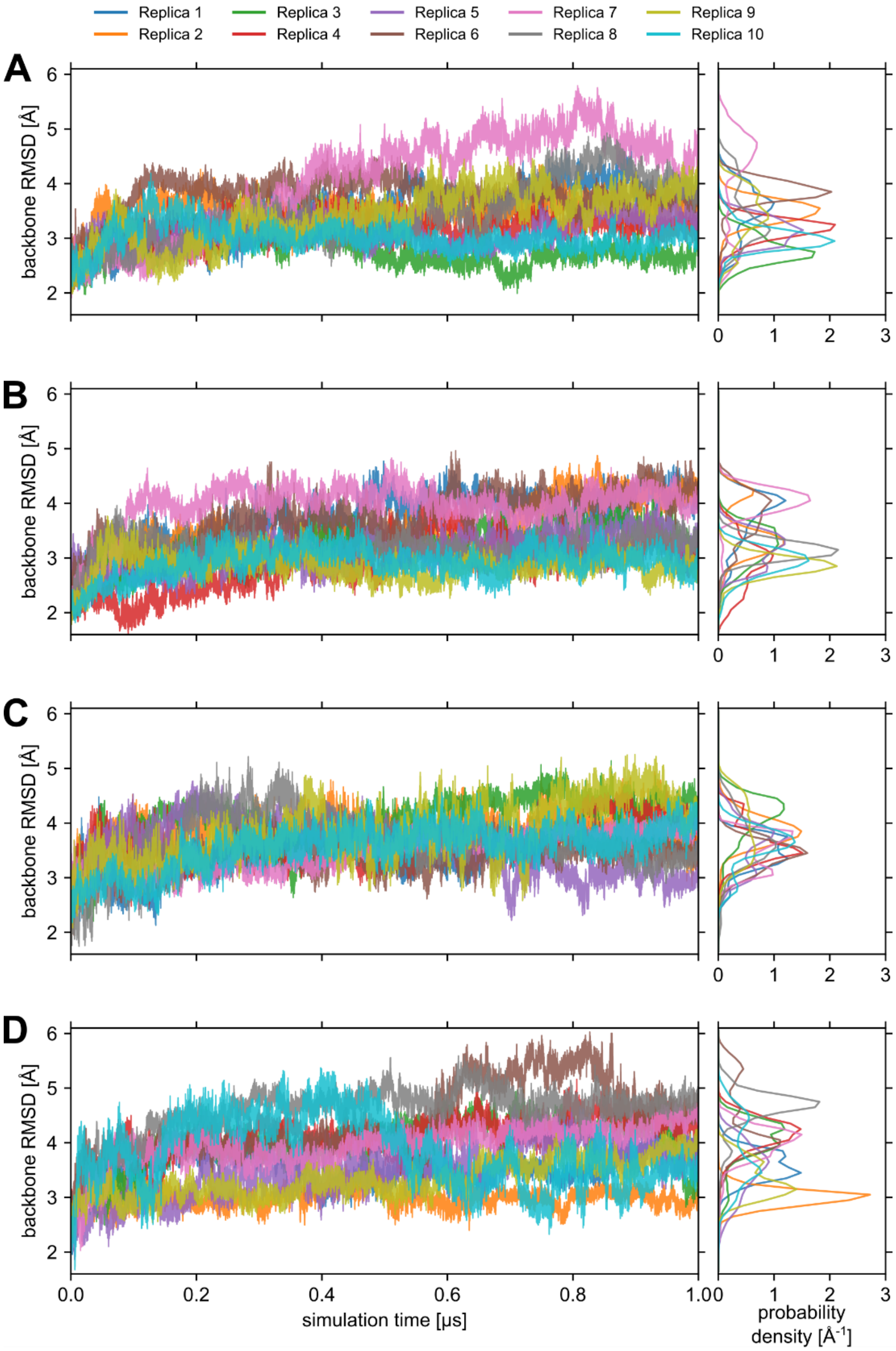



**SI Figure S2.** $C_α$ RMSD of the four simulated ETR1 TMD systems. **(A, B)** SV TMD model and **(C, D)** AF TMD model. Panels A and C correspond to unbiased ligand-diffusion MD simulations with ETH; panels B and D correspond to unbiased ligand-diffusion simulations with 1-MCP. Different colors represent different trajectories. On the right, the probability densities of the time plots are shown.

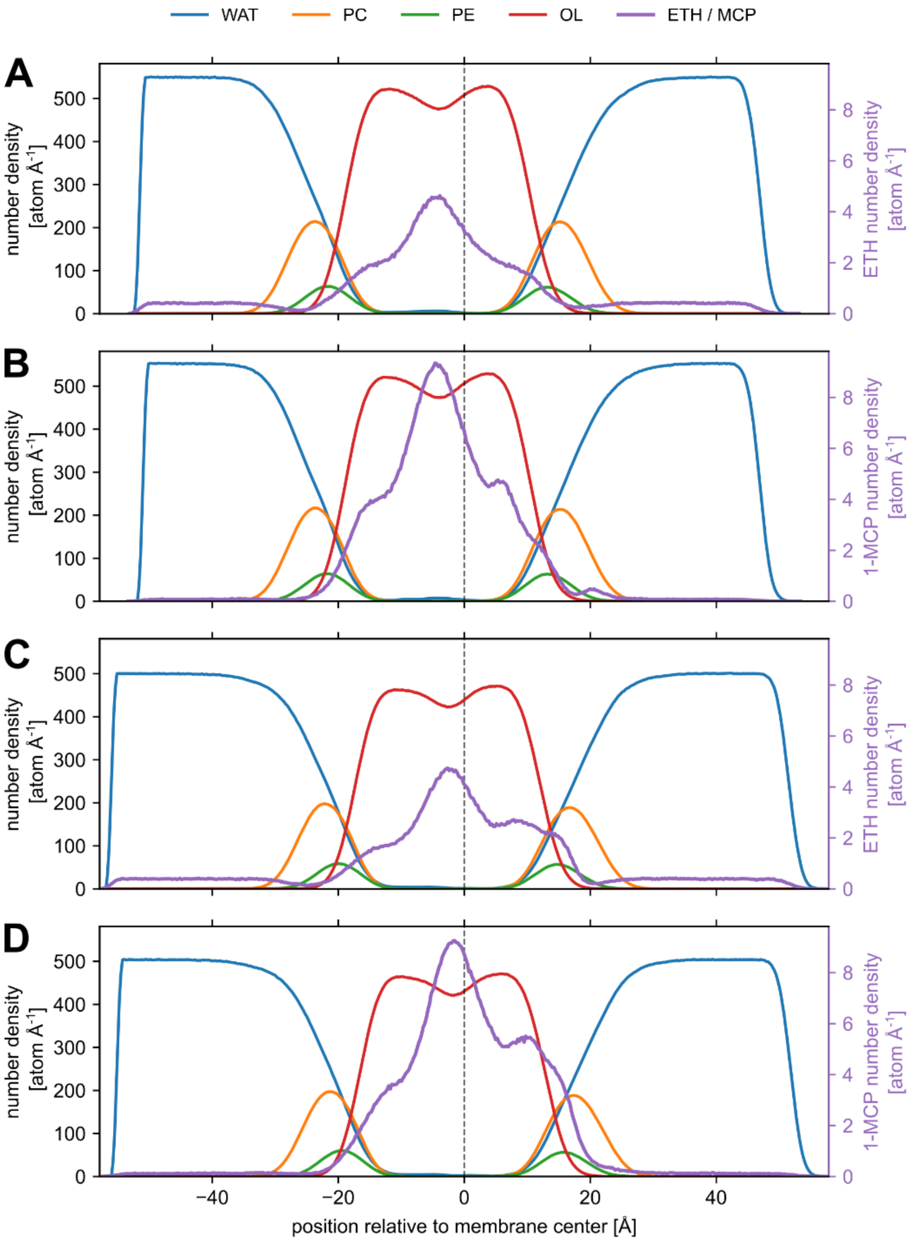


**SI Figure S3.** Decomposed density profile along the membrane axis for MD simulations of the **(A, B)** SV TMD model and **(C, D)** AF TMD model. The plots show the proportion of each component at a given distance from the membrane center. Panels A and C correspond to unbiased ligand-diffusion MD simulations with ETH; panels B and D to unbiased ligand-diffusion simulations with 1-MCP. The purple line shows the density for ligands (ETH or 1-MCP), with a peak at the center of the membrane slab and a pronounced one-sided shoulder toward the more intracellularly oriented part of the TMD. This asymmetry reflects the higher ligand density observed in this region of both receptor models, as illustrated in SI Figure S4. Differences in the absolute peak positions and spatial extent of the profiles between panels A/B and C/D arise primarily from the different simulation-box dimensions required for the taller but laterally narrower AF TMD model and do not indicate substantial differences in membrane thickness.

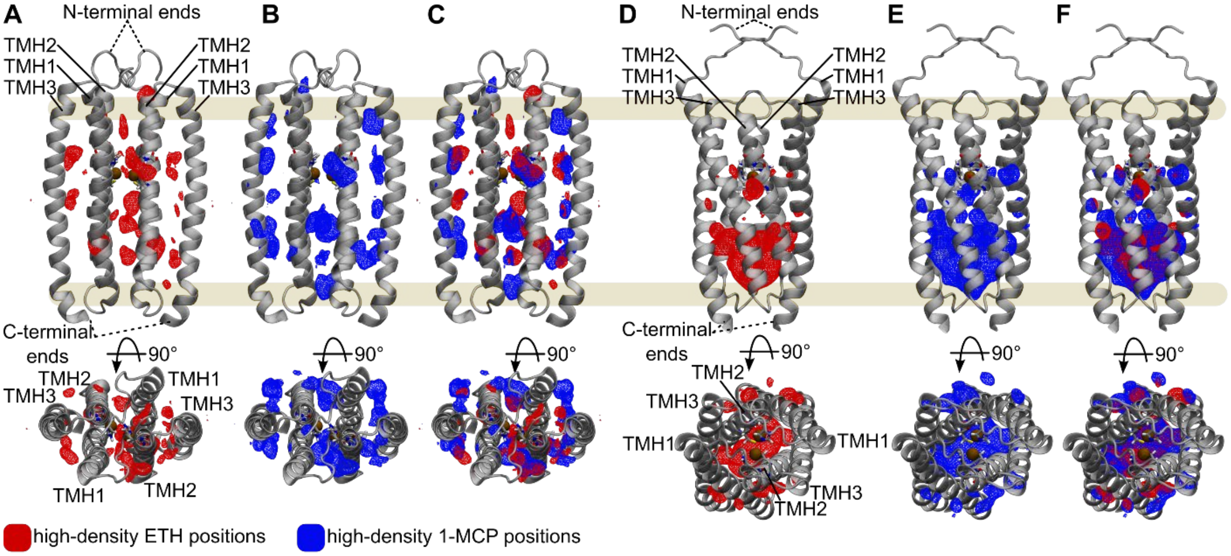


**SI Figure S4.** Ligand accessible regions identified during unbiased ligand-diffusion MD simulations in the ETR1 SV TMD model **(A, B, C)** and AF TMD model **(D, E, F)**. Panels A, C, D, and F show ETH density (red); panels B, C, E, and F show 1-MCP density (blue). All panels provide an overview of the ETR1 TMD and its membrane environment, with the N- and C-termini, transmembrane helices, and approximate membrane boundaries indicated. Panels C and F show the combined ligand accessible regions. The Cu(I) ions (brown spheres) and backbone atoms of the Cu(I)-coordinating region are indicated to provide structural reference. Top-down views of the TMD are shown below the corresponding panels to visualize the approximate twofold symmetry of the ligand-density distributions.

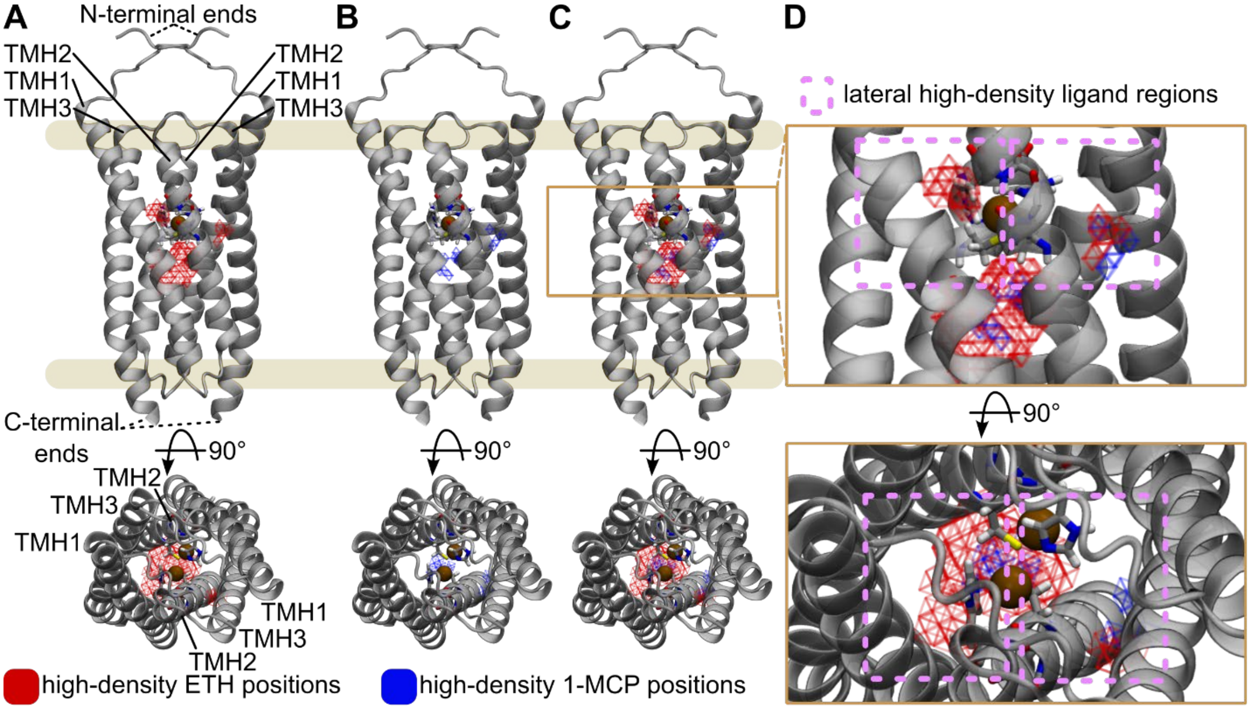


**SI Figure S5.** Ligand accessible regions within the AF TMD model identified during unbiased ligand-diffusion MD simulations after selecting frames within a maximum Cu(I)/ligand(C=C) distance of $\leq 5$ Å. **(A, C, and D)** show ETH density (red), whereas **(B, C, and D)** show 1-MCP density (blue). Panels A to C provide an overview of the ETR1 TMD and its membrane environment, with the N- and C-termini, transmembrane helices, and approximate membrane boundaries indicated. Panel C shows the combined ligand-density distributions, and Panel D provides an enlarged view of the Cu(I)-binding region indicated in Panel C. The Cu(I) ions (brown spheres) and backbone atoms of the Cu(I)-coordinating region are indicated to provide structural reference. Top-down views of the TMD are shown below the corresponding panels to visualize the approximate twofold symmetry of the ligand-density distributions.

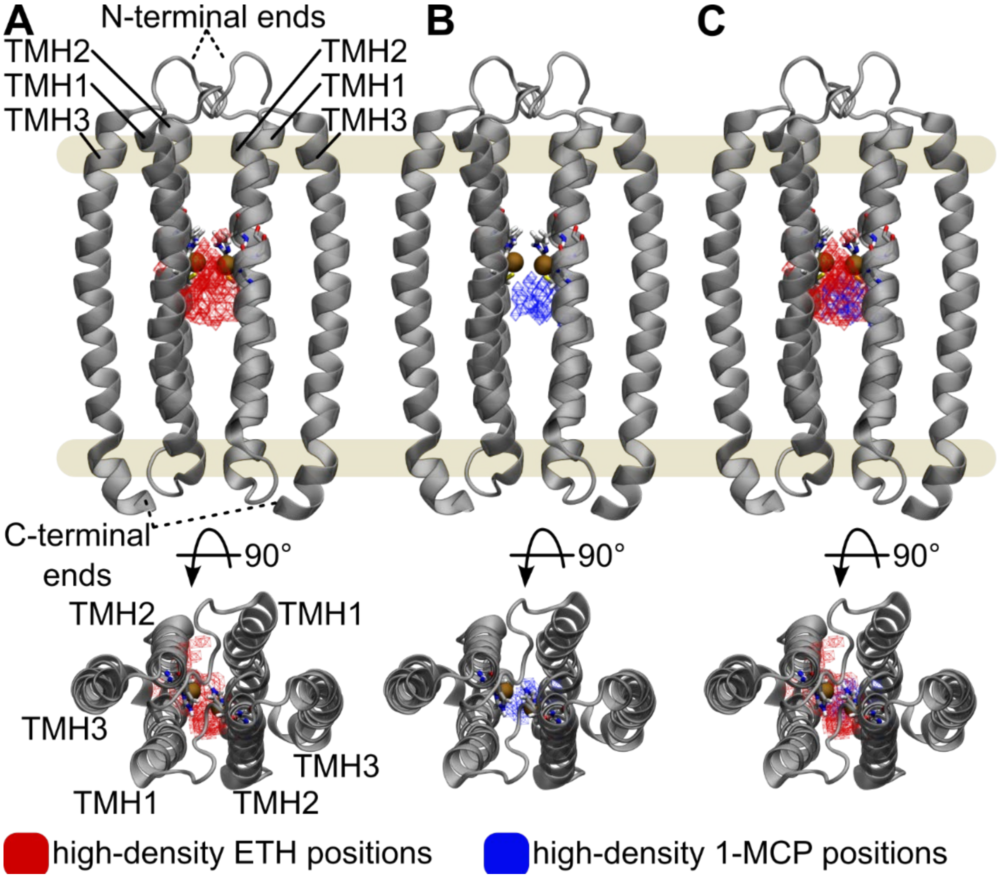


**SI Figure S6.** Ligand accessible regions within the SV TMD model identified during unbiased ligand-diffusion MD simulations after selecting frames within a maximum Cu(I)/ligand(C=C) distance of ≤ 4 Å. **(A and C)** show ETH density (red), whereas **(B and C)** show 1-MCP density (blue). Panels A to C provide an overview of the ETR1 TMD and its membrane environment, with the N- and C-termini, transmembrane helices, and approximate membrane boundaries indicated. Panel C shows the combined ligand-density distributions. The Cu(I) ions (brown spheres) and backbone atoms of the Cu(I)-coordinating region are indicated to provide structural reference. Top-down views of the TMD are shown below the corresponding panels to visualize the approximate twofold symmetry of the ligand-density distributions. For the AF TMD model, no frames met the ≤ 4 Å distance criterion, precluding the calculation of ligand-density maps.

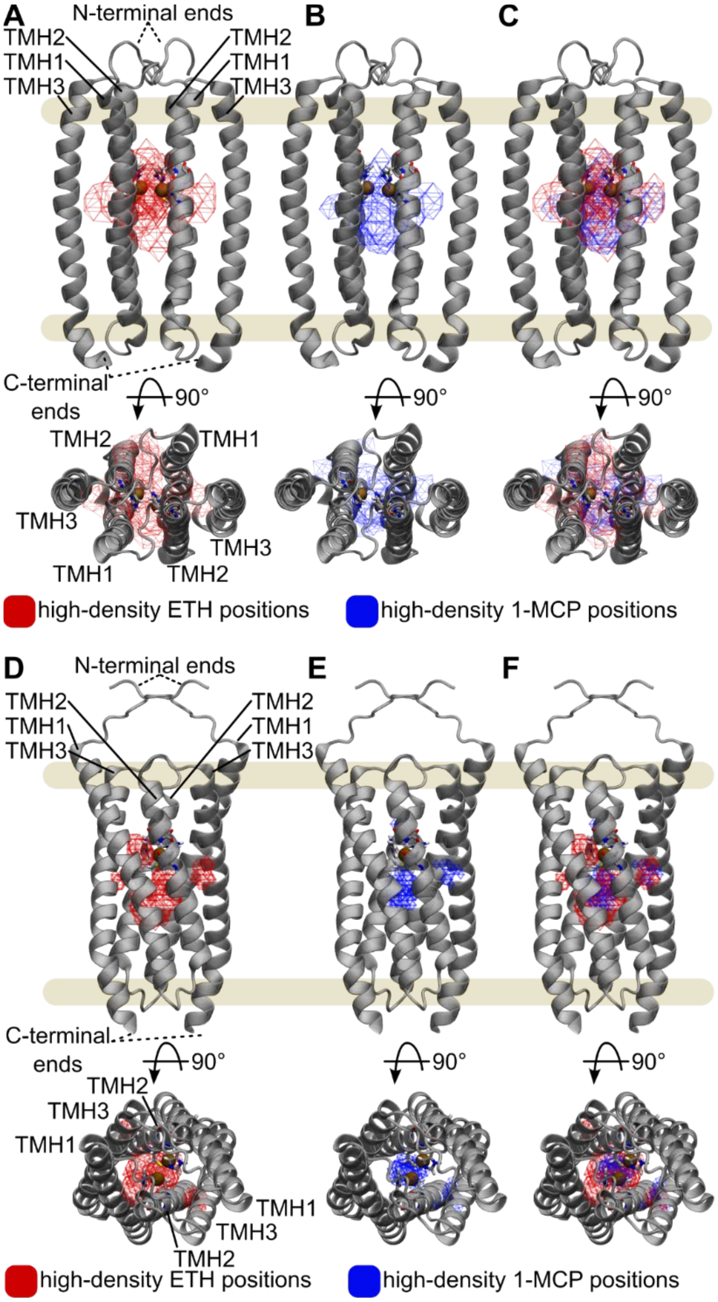


**SI Figure S7.** Ligand accessible regions identified during unbiased ligand-diffusion MD simulations after selecting frames with a maximum Cu(I)/ligand(C=C) distance of $\leq$ 6 Å in the ETR1 TMD SV TMD model **(A, B, C)** and AF TMD model **(D, E, F)**. Panels A, C, D, and F show ETH density (red); panels B, C, E, and F show 1-MCP density (blue). Panel C shows the combined ligand-density distributions. The Cu(I) ions (brown spheres) and backbone atoms of the Cu(I)-coordinating region are indicated to provide structural reference. Top-down views of the TMD are shown below the corresponding panels to visualize the approximate twofold symmetry of the ligand-density distributions.

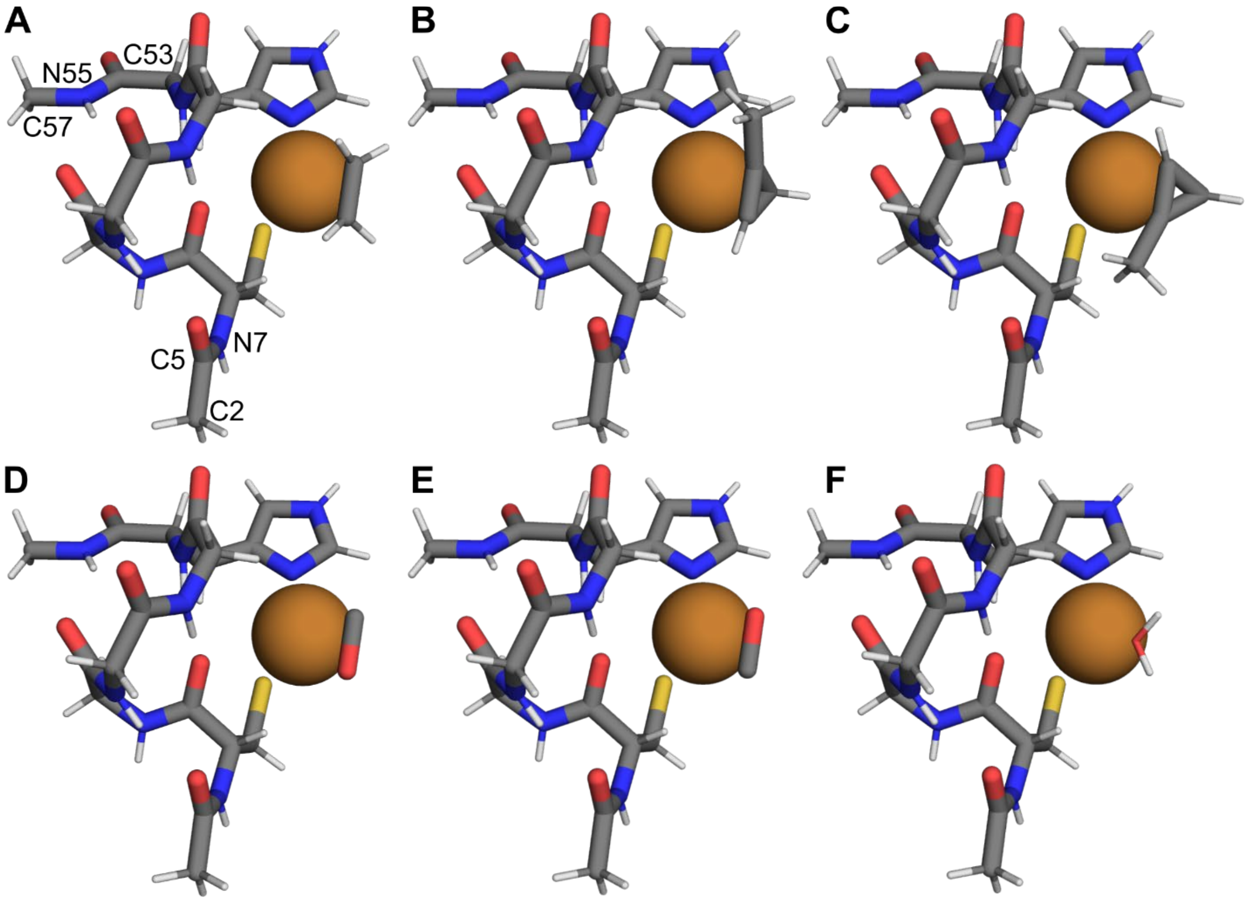


**SI Figure S8.** Structural models of the Cu(I)-binding site/ligand complexes. **(A)** Geometry-optimized (B3LYP/6-31G*) Cu(I)-binding site/ETH complex used as the reference model. **(B, C)** Two initial binding poses of 1-methylcyclopropene (1-MCP) generated by aligning the C=C bond to the ETH C=C bond. **(D, E)** Two initial binding poses of CO generated by aligning the C≡O axis to the ETH C=C bond. **(F)** Initial binding pose of Water ($H_2O$) generated by aligning the oxygen atom to the ETH C=C bond.

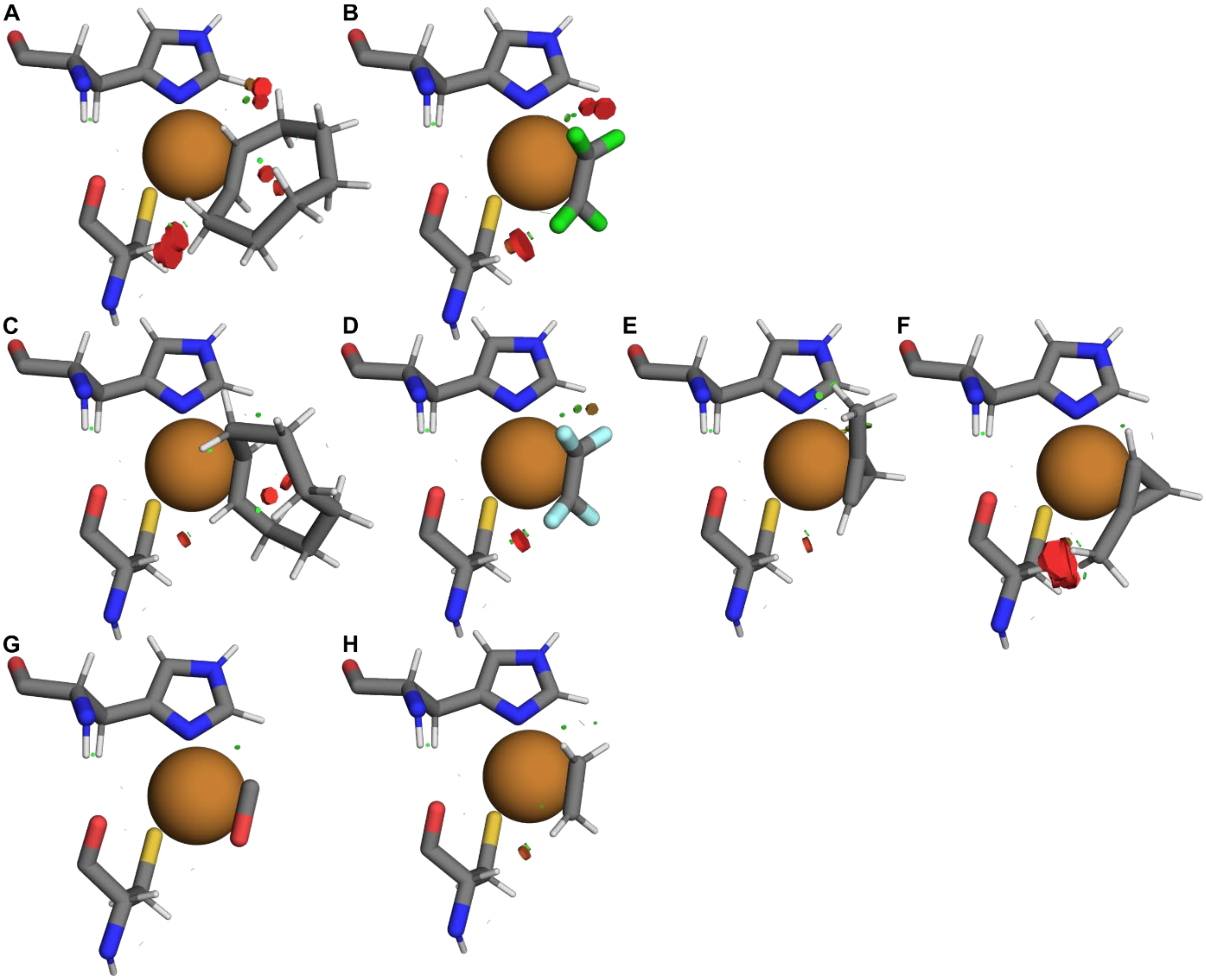


**SI Figure S9.** Steric clashes of the Cu(I)-binding site with ligands. **(A)** Cu(I)-binding site/*S*-TCO, **(B)** Cu(I)-binding site/PCE, **(C)** Cu(I)-binding site/*R*-TCO, **(D)** Cu(I)-binding site/TFE, **(E, F)** Cu(I)-binding site /1-MCP, **(G)** Cu(I)-binding site/CO, **(H)** Cu(I)-binding site/ETH determined by van der Waals overlap (green disks) and steric clashes (red disks) using PyMOL.

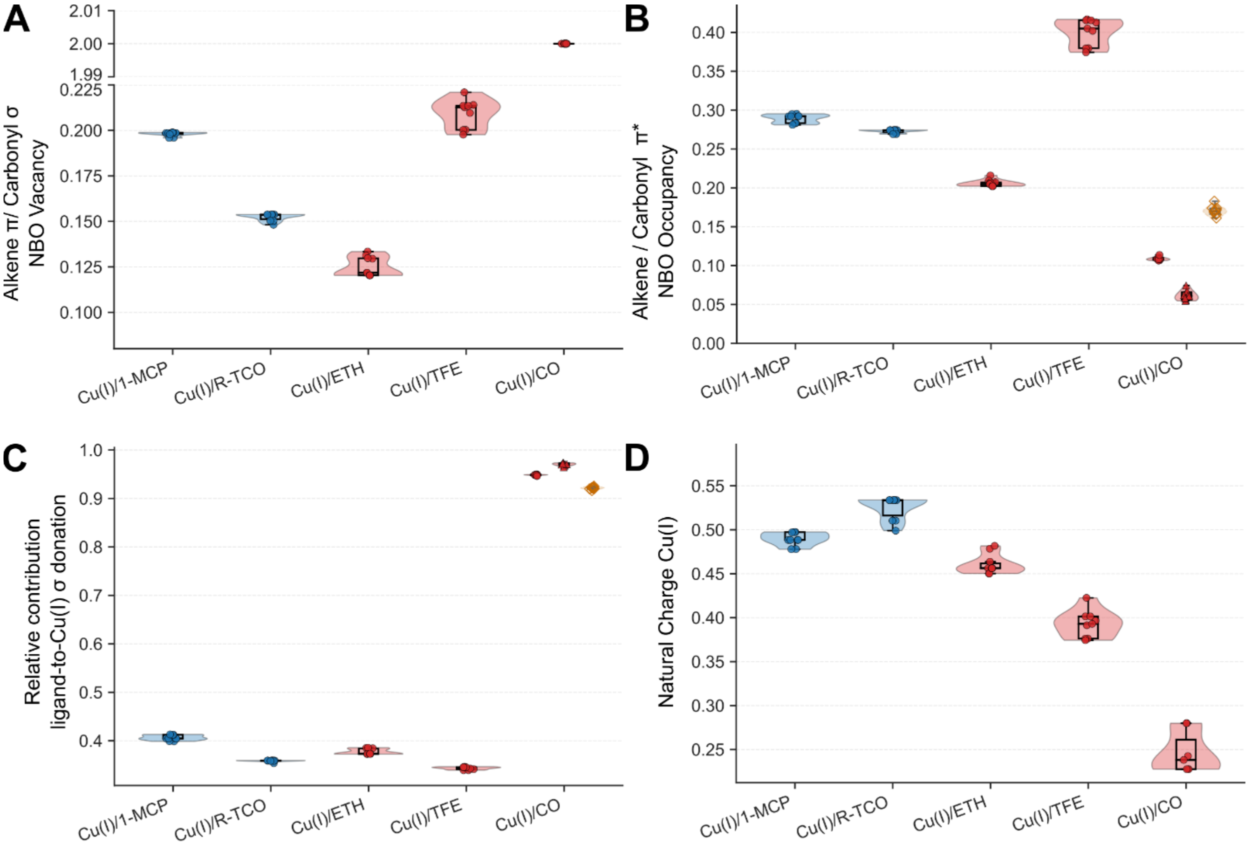


**SI Figure S10.** Uncorrected NBO-derived electronic descriptors of the Cu(I)-binding site/ligand model complexes at the ωB97X-D/def2-TZVPP level of theory, including IEFPCM water solvation. **(A)** Uncorrected population deficit ("vacancy") of the ligand alkene C=C π or CO carbon lone-pair donor NBO, vac = 2.00 - occ(complex). **(B)** Uncorrected occupancy of the corresponding ligand $\pi^*$ NBOs in the complex, occ = occ(complex) - 0.00. **(C)** Relative, population-based contribution of ligand-to-Cu(I) electron donation to the combined ligand orbital populations, calculated as the ligand π/σ NBO population deficit divided by the sum of the ligand π/σ NBO population deficit and $\pi^*$ NBO occupancy. **(D)** NBO natural charge of Cu(I) in the corresponding complexes. Panel D is also shown in Figure 6 of the main text and is included here for ease of comparison Antagonist-bound complexes are colored in blue, and inverse-agonist complexes in red. Yellow denotes the combined occupancy change of the two CO acceptor $\pi^*$ NBOs. Each state comprised 10 conformers, except the Cu(I)/TFE, for which 9 conformers were available. For Cu(I)/CO, full vacancy was assumed because the Cu(I)/CO bonding NBO assignment prevented the identification of a separate CO donor NBO.

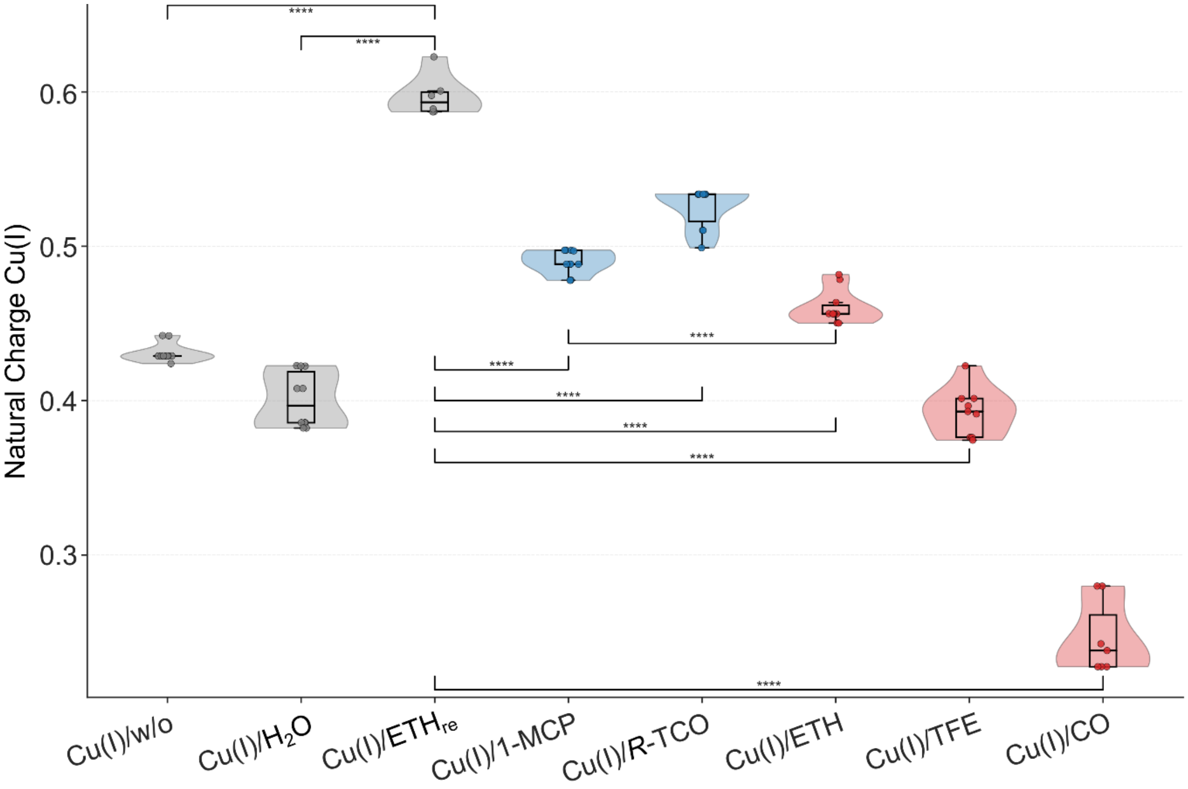


**SI Figure S11.** NBO natural charge of Cu(I) in the corresponding complexes. Ligand-free complexes are colored in grey, antagonist-bound complexes in blue, and inverse-agonist complexes in red. Each state comprised 10 conformers, except the Cu(I)/TFE, for which 9 conformers were available. Statistical significance was assessed using a two-sided Welch’s t-test. Significance levels are indicated by asterisks: ** $p < 0.01$, *** $p < 0.001$, and **** $p < 0.0001$. Note: This figure extends panel D in Figure 6 of the main text by including the ligand-free states. Although these states are not directly comparable, they are shown here for completeness.

### Supplemental Tables

**SI Table S1.** DBScan clustering ($\epsilon$ = 1.5 Å, minPoints = 10) of ligand populations in the SV TMD model.

| | ETH | | 1-MCP | |
| --- | --- | --- | --- | --- |
| | Size (Frames) | Fraction | Size (Frames) | Fraction |
| Cluster 1 | 27,589 (center) | 0.694 | 1,476 (center) | 0.877 |
| Cluster 2 | 10,309 (center) | 0.260 | 172 (on side) | 0.102 |
| Cluster 3 | 1,190 (center) | 0.030 | - | - |
| Cluster 4 | 339 (center) | 0.009 | - | - |
| Cluster 5 | 141 (on side) | 0.004 | - | - |
| Cluster 6 | 123 (center) | 0.003 | - | - |
| Cluster 7 | 11 (on side) | 0.000 | - | - |
| Total frames used | 39,725[a] | - | 1,683[a] | - |

[a] Total frame counts may exceed the sum of clustered frames due to unassigned noise frames.

**SI Table S2.** DBScan clustering ($\epsilon$ = 1.5 Å, minPoints = 2) of ligand populations in the AF TMD model.

| | ETH | | 1-MCP | |
| --- | --- | --- | --- | --- |
| | Size (frames) | Fraction | Size (frames) | Fraction |
| Cluster 1 | 936 (center) | 0.969 | 8 (center) | 0.500 |
| Cluster 2 | 23 (on side) | 0.024 | 3 (on side) | 0.188 |
| Cluster 3 | 3 (on side) | 0.003 | - | - |
| Total frames used | 966[a] | - | 16[a] | - |

[a] Total frame counts may exceed the sum of clustered frames due to unassigned noise frames.

**SI Table S3.** Cu(I)/ligand bond lengths and alkene C=C bond lengths [Å] at the CCSD/def2-TZVPP, ωB97XD/def2-TZVPP, M06-L/def2-TZVPP, and CAM-B3LYP/def2-TZVPP levels of theory.

| Inverse Agonist | | | | Antagonist | | | |
| --- | --- | --- | --- | --- | --- | --- | --- |
| ETH | | | | 1-MCP | | | |
| Cu(I)-C | | | | Cu(I)-C | | | |
| CCSD | ωB97XD | M06-L | CAM-B3LYP | CCSD | ωB97XD | M06-L | CAM-B3LYP |
| 2.17[a]<br>2.17[b] | 2.12[a]<br>2.12[b] | 2.04[a]<br>2.04[b] | 2.12[a]<br>2.12[b] | 2.26[b]<br>2.09[c] | 2.23[b]<br>2.02[c] | 2.14[b]<br>1.97[c] | 2.28[b]<br>2.02[c] |
| C=C | | | | C=C | | | |
| CCSD | ωB97XD | M06-L | CAM-B3LYP | CCSD | ωB97XD | M06-L | CAM-B3LYP |
| 1.36<br>1.33[d]<br>Δ: 0.03 | 1.36<br>1.32[d]<br>Δ: 0.04 | 1.37<br>1.32[d]<br>Δ: 0.04 | 1.36<br>1.32[d]<br>Δ: 0.04 | 1.33<br>1.29[d]<br>Δ: 0.04 | 1.34<br>1.29[d]<br>Δ: 0.05 | 1.36<br>1.29[d]<br>Δ: 0.07 | 1.34<br>1.28[d]<br>Δ: 0.06 |

[a]: Cu(I)-C1,

[b]: Cu(I)-C2,

[c]: Cu(I)-C3,

[d]: C=C Bond length of isolated ligands calculated at the same level of theory.

**SI Table S4.** Ag(I)/ligand bond lengths and alkene C=C bond lengths [Å] at the CCSD/def2-TZVPP, ωB97XD/def2-TZVPP, M06/def2-TZVPP, and CAM-B3LYP/def2-TZVPP levels of theory.

| Metal-Based Antagonist | | | |
| --- | --- | --- | --- |
| ETH | | | |
| Ag(I)-C | | | |
| CCSD | ωB97XD | M06-L | CAM-B3LYP |
| 2.39[a]<br>2.39[b] | 2.36[a]<br>2.36[b] | 2.34[a]<br>2.34[b] | 2.35[a]<br>2.35[b] |
| C=C | | | |
| CCSD | ωB97XD | M06-L | CAM-B3LYP |
| 1.36<br>1.33[c]<br>Δ: 0.03 | 1.36<br>1.32[c]<br>Δ: 0.04 | 1.36<br>1.32[c]<br>Δ: 0.04 | 1.35<br>1.32[c]<br>Δ: 0.03 |

[a]: Ag(I)-C1,

[b]: Ag(I)-C2,

[c]: C=C Bond length of isolated ligands calculated at the same level of theory.

**SI Table S5.** Cu(I)/ligand bond lengths and alkene C=C bond lengths [Å] at the CCSD/def2-TZVPP, ωB97XD/def2-TZVPP, M06-L/def2-TZVPP, and CAM-B3LYP/def2-TZVPP levels of theory, including IEFPCM water solvation.

| Inverse Agonist | | | | Antagonist | | | |
|---|---|---|---|---|---|---|---|
| ETH | | | | 1-MCP | | | |
| Cu(I)-C | | | | Cu(I)-C | | | |
| CCSD | ωB97XD | M06-L | CAM-B3LYP | CCSD | ωB97XD | M06-L | CAM-B3LYP |
| 2.16[a]<br>2.16[b] | 2.10[a]<br>2.10[b] | 2.02[a]<br>2.02[b] | 2.10[a]<br>2.10[b] | 2.22[b]<br>2.11[c] | 2.15[b]<br>2.04[c] | 2.06[b]<br>1.97[c] | 2.17[b]<br>2.04[c] |
| C=C | | | | C=C | | | |
| CCSD | ωB97XD | M06-L | CAM-B3LYP | CCSD | ωB97XD | M06-L | CAM-B3LYP |
| 1.36<br>1.33[d]<br>Δ: 0.03 | 1.36<br>1.32[d]<br>Δ: 0.04 | 1.37<br>1.32[d]<br>Δ: 0.05 | 1.35<br>1.32[d]<br>Δ: 0.03 | 1.32<br>1.29[d]<br>Δ: 0.03 | 1.33<br>1.29[d]<br>Δ: 0.04 | 1.35<br>1.29[d]<br>Δ: 0.06 | 1.33<br>1.28[d]<br>Δ: 0.05 |

[a]: Cu(I)-C1,

[b]: Cu(I)-C2,

[c]: Cu(I)-C3,

[d]: C=C Bond length of isolated ligands calculated at the same level of theory.

**SI Table S6.** Ag(I)/ligand bond lengths and alkene C=C bond lengths [Å] at the CCSD/def2-TZVPP, ωB97XD/def2-TZVPP, M06-L/def2-TZVPP, and CAM-B3LYP/def2-TZVPP levels of theory, including IEFPCM water solvation.

| Metal-Based Antagonist | | | |
|---|---|---|---|
| ETH | | | |
| Ag(I)-C | | | |
| CCSD | ωB97XD | M06-L | CAM-B3LYP |
| 2.45[a]<br>2.45[b] | 2.36[a]<br>2.36[b] | 2.32[a]<br>2.32[b] | 2.35[a]<br>2.35[b] |
| C=C | | | |
| CCSD | ωB97XD | M06-L | CAM-B3LYP |
| 1.35<br>1.33[c]<br>Δ: 0.02 | 1.35<br>1.32[c]<br>Δ: 0.03 | 1.35<br>1.32[c]<br>Δ: 0.03 | 1.35<br>1.32[c]<br>Δ: 0.03 |

[a]: Ag(I)-C1,

[b]: Ag(I)-C2,

[c]: C=C Bond length in isolated ligands calculated at the same level of theory.

**SI Table S7.** Cu(I)/ligand bond lengths and alkene C=C bond lengths [Å] at the CCSD/def2-TZVPP, ωB97XD/def2-TZVPP, M06-L/def2-TZVPP, and CAM-B3LYP/def2-TZVPP levels of theory, including IEFPCM *n*-octanol solvation.

| Inverse Agonist | | | | Antagonist | | | |
| --- | --- | --- | --- | --- | --- | --- | --- |
| ETH | | | | 1-MCP | | | |
| Cu(I)-C | | | | Cu(I)-C | | | |
| CCSD | ωB97XD | M06-L | CAM-B3LYP | CCSD | ωB97XD | M06-L | CAM-B3LYP |
| 2.16[a]<br>2.16[b] | 2.10[a]<br>2.10[b] | 2.02[a]<br>2.02[b] | 2.10[a]<br>2.10[b] | 2.23[b]<br>2.11[c] | 2.16[b]<br>2.04[c] | 2.07[b]<br>1.97[c] | 2.18[b]<br>2.04[c] |
| C=C | | | | C=C | | | |
| CCSD | ωB97XD | M06-L | CAM-B3LYP | CCSD | ωB97XD | M06-L | CAM-B3LYP |
| 1.36<br>1.33[c]<br>Δ: 0.03 | 1.36<br>1.32[c]<br>Δ: 0.04 | 1.37<br>1.32[c]<br>Δ: 0.05 | 1.35<br>1.32[c]<br>Δ: 0.03 | 1.33<br>1.29[c]<br>Δ: 0.04 | 1.33<br>1.29[c]<br>Δ: 0.04 | 1.35<br>1.29[c]<br>Δ: 0.06 | 1.33<br>1.28[c]<br>Δ: 0.05 |

[a]: Cu(I)-C1,

[b]: Cu(I)-C2,

[c]: Cu(I)-C3,

[d]: C=C Bond length of isolated ligands calculated at the same level of theory.

**SI Table S8.** Ag(I)/ligand bond lengths and alkene C=C bond lengths [Å] at the CCSD/def2-TZVPP, ωB97XD/def2-TZVPP, M06-L/def2-TZVPP, and CAM-B3LYP/def2-TZVPP levels of theory, including IEFPCM *n*-octanol solvation.

| Metal-Based Antagonist | | | |
| --- | --- | --- | --- |
| ETH | | | |
| Ag(I)-C | | | |
| CCSD | ωB97XD | M06-L | CAM-B3LYP |
| 2.44[a]<br>2.44[b] | 2.36[a]<br>2.36[b] | 2.33[a]<br>2.33[b] | 2.35[a]<br>2.35[b] |
| C=C | | | |
| CCSD | ωB97XD | M06-L | CAM-B3LYP |
| 1.35<br>1.33[c]<br>Δ: 0.02 | 1.35<br>1.32[c]<br>Δ: 0.03 | 1.35<br>1.32[c]<br>Δ: 0.03 | 1.35<br>1.32[c]<br>Δ: 0.03 |

[a]: Ag(I)-C1,

[b]: Ag(I)-C2,

[c]: C=C Bond length of isolated ligands calculated at the same level of theory.

**SI Table S9.** Basis-set convergence assessment of optimized Cu(I)-binding site/ETH model geometry at the $\omega$B97X-D/def2-TZVPP and $\omega$B97X-D/def2-QZVPP levels of theory. All distances are reported in Å.

| System | Distance | TZVPP | QZVPP | $\Delta$(QZVPP-TZVPP) |
| --- | --- | --- | --- | --- |
| Cu(I)/ETH | Cu(I)-S$\gamma$ | 2.2429 | 2.2406 | -0.0023 |
| | Cu(I)-N$\delta$1 | 2.0192 | 2.0191 | -0.0001 |
| | Cu(I)-C1 | 2.0750 | 2.0733 | -0.0017 |
| | Cu(I)-C2 | 2.0616 | 2.0596 | -0.0020 |
| | C=C | 1.3662 | 1.3651 | -0.0011 |

**SI Table S10.** Cu(I) coordination distances and angles in the Cu(I)-binding-site/ligand model complexes and selected bond lengths of the isolated ligands calculated at the ωB97X-D/def2-TZVPP level of theory, including IEFPCM water solvation.

| | **Ligand-free** | **Antagonists** | | | | **Inverse Agonists** | | | **Non-Functional Ligand** |
| --- | --- | --- | --- | --- | --- | --- | --- | --- | --- |
| | w/o | $H_2O$ | 1-MCP | *R*-TCO | *S*-TCO | **ETH** | TFE | CO | PCE |
| **Cu(I)-Sγ**[b] | 2.159 (0.003) | 2.199 (0.018) | 2.251 (0.005) | 2.254 (0.004) | 2.283 (0.016) | **2.267 (0.009)** | 2.286 (0.024) | 2.276 (0.027) | 2.252 (0.000) |
| **Cu(I)-Nδ1** [b] | 1.920 (0.005) | 1.968 (0.025) | 2.010 (0.004) | 2.012 (0.009) | 2.067 (0.021) | **2.037 (0.009)** | 2.027 (0.015) | 2.043 (0.007) | 2.026 (0.000) |
| **Sγ-Cu(I)-Nδ1**[c] | 170 (4) | 148 (10) | 106 (1) | 106 (0) | 103 (2) | **108 (2)** | 108 (3) | 107 (3) | 104 (0) |
| **Cu(I)/ligand**[b] | - | 2.522 (0.485) | 2.054 (0.005)<br>2.010 (0.003) | 2.050 (0.004)<br>2.051 (0.006) | 2.098 (0.025)<br>2.064 (0.010) | **2.084 (0.010)**<br>**2.081 (0.014)** | 2.033 (0.017)<br>2.025 (0.021) | 1.861 (0.007)<br>- | 2.050 (0.000)<br>2.073 (0.000) |
| **C=C**[b] | - | - | 1.342 (0.001)<br>1.286[d]<br>Δr: 0.056 | 1.373 (0.000)<br>1.328[d]<br>Δr: 0.045 | 1.369 (0.002)<br>1.328[d]<br>Δr: 0.041 | **1.362 (0.002)**<br>**1.323**[d]<br>**Δr: 0.039** | 1.385 (0.004)<br>1.318[d]<br>Δr: 0.067 | 1.128 (0.001)<br>1.123[d]<br>Δr: 0.005 | 1.395 (0.000)<br>1.334[d]<br>Δr: 0.061 |

[a] Ligand-free and antagonist-bound states are shown in blue (Figure 3 A-D). Inverse agonist-bound states are shown in red (Figure 3 E-G). Non-functional ligand-bound states are shown in grey (Figure 3 H). The ETH-bound state is highlighted in bold for better comparability. Median ± standard deviation over 10 conformers; for *S*-TCO and TFE, 9 conformers were analyzed. Standard deviations across conformers below 0.0005 Å for bond lengths or 0.5° for bond angles are reported as 0.000 Å or 0°, respectively.

[b] In Å.

[c] In °.

[d] C=C or C≡O Bond length (in Å) in isolated ligands calculated at the same level of theory; Δr indicates the changes in the bond length upon coordination to Cu(I).

**SI Table S11.** Cu(I) coordination distances and angles in the Cu(I)-binding-site/ligand model complexes with lowest conformer energy and selected bond lengths of the isolated ligands calculated at the ωB97X-D/def2-TZVPP level of theory, including IEFPCM water solvation.

| | **Ligand-free** | **Antagonists** | | | **Inverse Agonists** | | | **Non-Functional Ligand** |
|---|---|---|---|---|---|---|---|---|
| | w/o | 1-MCP | *R*-TCO | *S*-TCO | ETH | TFE | CO | PCE |
| **Cu(I)-Sγ**[b] | 2.159 (0.001) | 2.243 (0.006) | 2.271 (0.013) | 2.283 (0.016) | 2.267 (0.010) | 2.286 (0.024) | 2.276 (0.031) | 2.252 (0.000) |
| **Cu(I)-Nδ1** [b] | 1.920 (0.002) | 2.011 (0.006) | 2.026 (0.005) | 2.067 (0.021) | 2.037 (0.014) | 2.027 (0.015) | 2.043 (0.014) | 2.026 (0.000) |
| **Sγ-Cu(I)-Nδ1**[c] | 170 (2) | 106 (2) | 107 (1) | 103 (2) | 108 (3) | 108 (3) | 107 (5) | 104 (0) |
| **Cu(I)/ligand**[b] | - | 2.059 (0.001)<br>2.012 (0.008) | 2.057 (0.003)<br>2.057 (0.002) | 2.098 (0.025)<br>2.064 (0.010) | 2.091 (0.018)<br>2.093 (0.021) | 2.033 (0.017)<br>2.025 (0.021) | 1.865 (0.008)<br>- | 2.050 (0.000)<br>2.073 (0.000) |
| **C=C**[b] | - | 1.342 (0.001)<br>1.286[d]<br>Δr: 0.056 | 1.372 (0.001)<br>1.328[d]<br>Δr: 0.044 | 1.369 (0.002)<br>1.328[d]<br>Δr: 0.041 | 1.361 (0.002)<br>1.323[d]<br>Δr: 0.038 | 1.385 (0.004)<br>1.318[d]<br>Δr: 0.067 | 1.128 (0.001)<br>1.123[d]<br>Δr: 0.005 | 1.395 (0.000)<br>1.334[d] Δr: 0.061 |

[a] Ligand-free and antagonist-bound states are shown in blue. Inverse agonist-bound states are shown in red. The ETH-bound state is highlighted in bold for better comparability. Median ± standard deviation over 10 conformers; for *S*-TCO and TFE, 9 conformers were analyzed. Standard deviations across conformers below 0.0005 Å for bond lengths or 0.5° for bond angles are reported as 0.000 Å or 0°, respectively.

[b] In Å.

[c] In °.

[d] C=C or C≡O Bond length (in Å) in isolated ligands calculated at the same level of theory; Δr indicates the changes in the bond length upon coordination to Cu(I).

**SI Table S12.** Alkene $\pi$ vacancy and $\pi^*$ occupancy [e] in corresponding metal complexes in implicit water solvent at the CCSD/def2-TZVPP level.

| | Antagonist | Inverse Agonist | Metal-Based Antagonist |
| --- | --- | --- | --- |
| | Cu(I)/1-MCP | Cu(I)/ETH | Ag(I)/ETH |
| $\pi$ vacancy<br>(free - complex) | 1.92 – 1.88 = 0.04 | 2.00 – 1.94 = 0.06 | 2.00 – 1.96 = 0.04 |
| $\pi^*$ occupancy<br>(complex - free) | 0.07 – 0.03 = 0.04 | 0.03 – 0.00 = 0.03 | 0.02 – 0.00 = 0.02 |

In e

**SI Table S13.** $E^{(2)}$ values in corresponding metal complexes in implicit water solvent at the CCSD/def2-TZVPP level.

| | Antagonist | Inverse Agonist | Metal-Based Antagonist |
| --- | --- | --- | --- |
| | Cu(I)/1-MCP | Cu(I)/ETH | Ag(I)/ETH |
| Ligand to Cu(I) | 24.78 | 26.58 | 20.35 |
| Cu(I) to ligand | 12.40 | 13.27 | 9.77 |

In kcal $mol^{-1}$. The relative contribution of ligand-to-metal stabilization, calculated as in Table 3, is 0.667 for Cu(I)/ETH and 0.676 for Ag(I)/ETH. These values are not comparable with those in Table 3, as the complexes here lack the cysteine and histidine fragments and were optimized at the CCSD/def2-TZVPP level.

**SI Table S14.** Summary of MD simulation parameters.

| Parameter | SV model | AF model |
| --- | --- | --- |
| System composition and preparation | | |
| Starting structure | SV TMD model | AF TMD model |
| Residue range per monomer | 1-117 | |
| C-terminal capping group | N-Methylamide (NME, residue 118) | |
| Cu(I) site | One Cu(I) ion per monomer, coordinated by $S\gamma$ of deprotonated Cys65 and either $N\delta1$ (SV model) or $N\varepsilon2$ (AF model) of His69. | |
| Protonation state assignment | PROPKA at pH 7.4 | |
| Intermonomer disulfide bonds | Cys4(A)-Cys4(B), Cys6(A)-Cys6(B) | Cys4(A)-Cys6(B), Cys6(A)-Cys4(B) |
| Ligand partial charges | RESP fit to HF/6-31G* electrostatic potential | |
| Ligand force field | GAFF2 | |
| Target ligand concentration | 100 mM | |
| Initial Ligand placement | Randomly distributed in aqueous phase | |
| Number of ligand molecules | 18 molecules per box | 20 molecules per box |
| Periodic box | ETH: x-length: 84.34 Å, y-length: 85.09 Å, z-length: 106.82 Å<br>1-MCP: x-length: 84.44 Å, y-length: 83.88 Å, z-length: 106.19 Å | ETH: x-length: 81.12 Å, y-length: 80.52 Å, z-length: 116.52 Å<br>1-MCP: 80.55 Å , y-length: 81.01 Å, z-length: 116.50 Å |
| System size | ETH: 56,610 atoms, 1-MCP: 56,631 atoms | ETH: 56,147, atoms, 1-MCP: 56,173 atoms |
| Membrane and solution | Lipids: DOPC:DOPE with 3:1 ratio, Salt: 150 mM | |

| Parameter | SV model | AF model |
|---|---|---|
| Force fields | Protein: ff14SB, Lipids: lipid21, Water: tip3p, Ion model: ions1lm_1264_tip3p | |
| Simulation protocol by phase and step | | |
| Software | AMBER 22.1 | |
| Energy minimization | | |
| Algorithm and cycles | Up to 10,000 cycles per stage (maxcyc). With default ntmin=1, steepest descent for the first 5,000 cycles (ncyc), then conjugate gradient | |
| Stage 1 | Harmonic restraints on protein, Cu(I) ions and membrane, 25 kcal $mol^{-1}$ $Å^{-2}$ | |
| Stage 2 | Harmonic restraints on protein, Cu(I) ions and membrane, 5 kcal $mol^{-1}$ $Å^{-2}$ | |
| Stages 3 and 4 | Harmonic restraints on protein and Cu(I) ions, 5 kcal $mol^{-1}$ $Å^{-2}$ | |
| Stage 5 | All components minimized without positional restraints. | |
| Restrained heating and initial equilibration | | |
| Stage 1 (NVT) | 2,500 steps (5 ps). Thermostat target increased linearly from 10 to 100K | |
| Stage 2 (NPT) | 57,500 steps (115 ps). Thermostat target increased from 100 to 300K over 50,000 steps (100 ps) and remained at 300 K for 7,500 steps (15 ps) | |
| Temperature ramps | Both stages used a 2 fs time step and a Langevin thermostat with a coupling constant of 1 $ps^{-1}$ | |
| Positional restraints | Both stages used harmonic restraints on protein and Cu(I) ions with a weight of 5 kcal $mol^{-1}$ $Å^{-2}$ | |
| Output intervals | Coordinates and energies every 2.5 ps, Restart intervals of 2.5 ps in stage 1 and 20 ps in stage 2 | |
| Unrestrained equilibration and settings shared across the three stages | | |
| Stage 3 (NPT) | 2,440,000 steps (4.88 ns) without positional restraints; target temperature of 300 K | |
| Restart conditions | Stages 2 and 3 continued with coordinates and velocities from preceding restart (ntx=5, irest = 1) | |

| Parameter | SV model | AF model |
| --- | --- | --- |
| Total duration | 5.00 ns including both heating stages (2,500,000 steps at 2 fs per step) | |
| Stage 3 output | Coordinates and energies every 10 ps, restart interval of 50 ps | |
| Thermostat | All stages used a Langevin thermostat (ntt=3, gamma_ln = 1 $ps^{-1}$) | |
| Pressure control | Stages 2 and 3 used semi-isotropic Berendsen barostat coupling to the membrane (x-y) plane with a pressure coupling relaxation time of 1 ps (ntp = 3, csurften = 3) | |
| Nonbonded settings | All stages used a 10 Å cutoff and a 5 Å neighbor-list skin (skinnb). | |
| Constraints | Bonds involving hydrogens were constrained (ntc = 2, nft =2) in all stages. | |
| Production dynamics | | |
| Sampling | 10 replicas of 1 μs each per ligand and model (10 μs total per combination) | |
| Segments and restarts | 200 consecutive 5 ns segments per replica. Each segment continued from the preceding coordinates and velocities (irest =1, ntx=5) | |
| Integration | 2,500,000 steps per segment at 2 fs per step (5,00,000,000 steps per replica) | |
| Thermostat | Langevin (ntt = 3), collision frequency 1 ps-1, target 300 K | |
| Pressure control | semi-isotropic Berendsen barostat coupling to the membrane (x-y) plane with a pressure coupling relaxation time of 1 ps (ntp = 3, csurften = 3) | |
| Nonbonded settings | 10A cutoff and a 5 A neighbor-list skin | |
| Constraints and restraints | Bonds involving hydrogens were constrained (ntc = 2, nft =2) | |
| Output intervals | Coordinates every 10 ps (ntwx = ntpr = 5,000). Restrt interval 50 ps (ntwr = 25,000) | |
| Trajectory processing and analysis | | |

| Parameter | SV model | AF model |
| --- | --- | --- |
| Preprocessing | All frames saved at 10 ps intervals throughout each 1 μs production trajectory were retained without a burn-in period. Before distance filtering, CPPTRAJ v6.4.4 was used to reimage each frame (autoimage) and align it by least-squares fitting of the Cα atoms of both monomers (rms reference:1-236@CA) to the corresponding SV or AF model structure | |
| Distance filter | Cu(I) to center of mass of the two alkene carbons ≤5 Å (also 4 and 6 Å for density maps). For density mapping and clustering, each frame of the reduced trajectories retained only the ligand molecule that met the distance criterion | |
| Density calculation | Density maps were calculated for ETH and 1-MCP around both Cu(I) ions. Ligand atoms were counted on a box-centered grid (205 × 205 × 205 bins requested, 0.5 Å spacing) | |
| DBSCAN | ε = 1.5 Å, minPts = 10 | ε = 1.5 Å, minPts = 2 |
| Clustering details | ETH and 1-MCP poses within the 5 Å cutoff were clustered using the mass-weighted RMSD of all ligand atoms after receptor alignment | |

**SI Table S15.** Summary of CCSD vs. DFT benchmark calculation parameters.

| Parameter | Method or setting |
| --- | --- |
| **Purpose and model definition** | |
| Benchmark design | Geometries optimized with each of the three DFT functionals were compared with the corresponding CCSD-optimized geometries. |
| Systems included | Cu(I)/1-MCP, Cu(I)/ETH, and Ag((I)/ETH |
| Charge and multiplicity | Net charge +1 and spin multiplicity 1 (singlet) for both Cu(I) and Ag(I) benchmark complexes. |
| **Gaussian 16 settings shared by CCSD and DFT** | |
| Program and version | Gaussian 16, Revision A.03 |
| C, H and Cu | All-electron def2-TZVPP basis set. No effective core potential (ECP) was used. |
| Ag | The def2-TZVPP orbital basis set was used for Ag with the def2 ECP replacing 28 core electrons. |
| Environment | Gas phase without a solvent model. IEFPCM for water and *n*-octanol. |
| **Convergence and geometry optimization** | |
| SCF convergence | SCF=Tight. RMS/max density changes of $10^{-8}/10^{-6}$ and energy change of $10^{-6}$ Hartree. Up to 128 cycles. Default SCF procedure (EDIIS/CDIIS) |
| CCSD convergence | Gaussian 16 default convergence criteria for analytical gradients |
| Optimization algorithm | GEDIIS/GDIIS |
| Geometry convergence | Maximum/RMS force thresholds of 0.000450/0.000300 hartree $bohr^{-1}$ and maximum/RMS displacement thresholds of 0.001800/0.001200 bohr |
| **DFT calculations and comparison with CCSD** | |
| DFT functionals | ωB97X-D, CAM-B3LYP-D3(GD3BJ) and M06-L |
| DFT integration grid | UltraFine grid |
| DFT optimization | SCF=Tight |
| Geometric parameters | Bond lengths (Å) with atom labels |
| Comparison metric | mean absolute deviations (MAD) |
| **Electronic analysis** | |
| NBO calculation of CCSD-optimized systems | Gaussian NBO Version 3.1, CCSD/def2-TZVPP and IEFPCM, water. The def2-TZVPP orbital basis set was used for Ag with the def2 ECP replacing 28 core electrons. |

**SI Table S16.** Summary of DFT calculations and NBO analysis parameters on the Cu(I)-binding site/ligand model complexes.

| Calculation stage | Method or setting | Additional details for reproduction |
| --- | --- | --- |
| **Model preparation and conformer sampling** | | |
| Binding-site model | Cu(I), ligand, Cys65, His69, connecting backbone and flanking Gly residues | |
| Ligand series | ETH, 1-MCP, *R*-TCO, *S*-TCO, TFE, PCE and CO | |
| Initial coordinates | MD-derived ETH model and ligand-specific alignments | |
| Preoptimization | xTB; GFN2-xTB level using GBSA implicit solvation in water for a neutral, closed-shell system | |
| Conformer search | CREST (Version 3.0.2), GFN2-xTB/GBSA(water) level | |
| Geometry screening | Visual inspection of Cu(I)-ligand distances and terminal backbone orientations | |
| **DFT protocol** | | |
| Program | Gaussian 16, Revision A.03 | |
| Optimization | ωB97X-D/def2-TZVPP | |
| Frequencies | ωB97X-D/def2-TZVPP | |
| Solvation | IEFPCM, water | |
| Charge and multiplicity | Net charge: 0 and spin multiplicity 1 (singlet) for all Cu(I)-binding-site/ligand model complexes | |
| **Conformer selection and electronic analysis** | | |
| Primary selection | 10 longest C=C bonds per ligand, or C≡O for CO | All nine converged *S*-TCO conformers were included. |
| Sensitivity analysis | Lowest electronic energies, up to 10 conformers per ligand | Number of candidate conformers varied across the Cu(I)-binding-site/ligand model complexes, and the two selection criteria occasionally yielded overlapping sets of conformers. |

| Calculation stage | Method or setting | Additional details for reproduction |
| --- | --- | --- |
| NBO calculation | Gaussian NBO Version 3.1, ωB97X-D/def2-TZVPP and IEFPCM, water | |
| Isolated ligands | ωB97X-D/def2-TZVPP with IEFPCM, water | Optimized geometry, orbital matching via corresponding atom numbering |
| Population differences | Δvac = vac(free) - vac(complex) and<br>Δocc = occ(complex) - occ(free), in electrons | vac = 2 - occ for the donor NBO. |
| Second-order perturbation theory analysis of the Fock matrix in the NBO basis | Threshold for printing: 0.5 kcal $mol^{-1}$, Intermolecular threshold: 0.05 kcal $mol^{-1}$, | |
